# Shared hippocampal vulnerability across common brain disorders aligns with a lifespan growth axis

**DOI:** 10.64898/2026.12.22.773976

**Authors:** Fan Mo, Jiajia Zhu, Zhizheng Zhuo, Jordan DeKraker, Xi-Nian Zuo, Alzheimer’s Disease Neuroimaging Initiative, Chinese Brain Health Imaging Consortium (CHART), Boris C. Bernhardt, Yaou Liu, Yongqiang Yu

## Abstract

The hippocampus is a unique brain structure, implicated in diverse cognitive functions, undergoing marked changes across the lifespan, and being highly vulnerable to disease. Using magnetic resonance imaging data from 34,973 healthy individuals aged 4–90 years, we establish more fine-grained vertex-wise normative models of hippocampal morphology and map these lifespan trajectories onto a single parsimonious growth axis. Concurrently, the lifespan growth axis aligns closely with a shared axis of hippocampal structural changes observed in 7,203 patients across 14 common neurological and psychiatric disorders, indicating that locations undergoing more pronounced change across the healthy lifespan also tend to be more vulnerable across disorders. In addition, the lifespan growth and disease axes are associated with different molecular and bioenergetic substrates. Notably, individual axis expression profiles efficiently capture cognition-related information across diagnoses and in independent cohorts. By showing a shared organization between lifespan and cross-disorder effects, our work provides a unified framework for understanding the human hippocampus in health and disease.

## Introduction

The hippocampus, typically essential for memory and cognition^1^, is among the brain structures most consistently affected across neurological and psychiatric disorders^2,3^. It is vulnerable to disease at every stage of life^4^, from epilepsy^5^ that often emerges in childhood^6^, through schizophrenia^7^ and multiple sclerosis^8^ in early adulthood, to Alzheimer’s disease in the elderly^9^. The effects of these diseases on the hippocampus have largely been studied in isolation from one another. Growing evidence indicates that different disorders affect the cerebral cortex under a common framework^10,11^, resulting in shared patterns of alterations shaped by cortical intrinsic organization, i.e., the connectome architecture^10,12^ as well as the cellular and molecular underpinnings^13,14^. However, whether this is also the case for the hippocampus is largely unknown. Previous cross-disorder comparisons have considered the hippocampus as a whole^3^. Studies at the subfield level have primarily focused on differences rather than commonalities across disorders with respect to hippocampal alterations^2,15^.

Disease-related alterations of the hippocampus are often defined relative to its normal state, but this normal state changes with age. For example, hippocampal volume increases over a protracted period of development^15,16^ and declines at an accelerating rate from midlife onwards^17^, such that a measurement that is typical at one period may be atypical at another. In this context, lifespan brain reference charts, or normative models built from magnetic resonance imaging (MRI) data of tens of thousands of healthy individuals, have emerged to describe this typical age-related change. Based on the lifespan brain reference charts, an individual’s measurement can be expressed as a deviation from the norm corresponding to their age and sex^18,19^. For the hippocampus, such reference charts were first established for the whole volume^17,20^. More recent charts show that lifespan change is not uniform across the hippocampus. Subfields, arranged along the proximal–distal axis of the hippocampus, reach their peak volume about a decade apart^15^. Lamellae, thin slices along its long axis, also differ in the timing of their growth and decline^21^. Each advance to a more fine-grained anatomical scale has revealed heterogeneity that cannot be captured by coarser measurement. This heterogeneity is present along both axes, along which hippocampal function^22^ and gene expression also vary^23,24^. Therefore, a reference that charts hippocampal morphology across the lifespan at every location is much needed. In response, surface-based unfolding techniques, such as HippUnfold^25,26^, map each individual’s hippocampus onto a common two-dimensional coordinate system in which the same location can be compared across individuals, making it possible to build such a reference. This more fine-grained hippocampal reference would show how each location changes across the healthy lifespan, and allow hippocampal alterations in different disorders to be mapped and compared at the same scale.

Here, using MRI scans from 34,973 healthy individuals aged 4–90 years at 156 sites, we established normative models of multiple morphometric measures of the hippocampus and dentate gyrus in a vertex-wise manner. Against this reference, we mapped morphological deviations in 7,203 patients from 14 neurological and psychiatric diagnostic groups spanning childhood to late life. The deviation maps of these disorders shared a common spatial pattern, termed the disease axis. We then examined whether the disease axis aligns with the dominant spatial pattern of the hippocampal lifespan trajectories described by the lifespan growth axis, that is, whether locations undergoing more pronounced change across the healthy lifespan tend to be more vulnerable across disorders. Given the prominent role of the hippocampus in cognition, we further investigated whether the hippocampal disease and lifespan growth axes captured cognition-related information across diagnoses and in independent cohorts. Finally, we examined the neurobiological contextualization of the two axes. Together, our findings would provide a unified framework for understanding the hippocampus in health and disease.

## Results

### Vertex-wise charts of the hippocampus across the lifespan

To resolve hippocampal morphology at a more fine-grained spatial scale than global or subfield volumes, we analyzed 37,963 T1-weighted MRI scans from 34,973 healthy individuals aged 4–90 years across 156 sites using HippUnfold v2 (**Fig. 1a; Supplementary Table 1**).

**Fig. 1.**
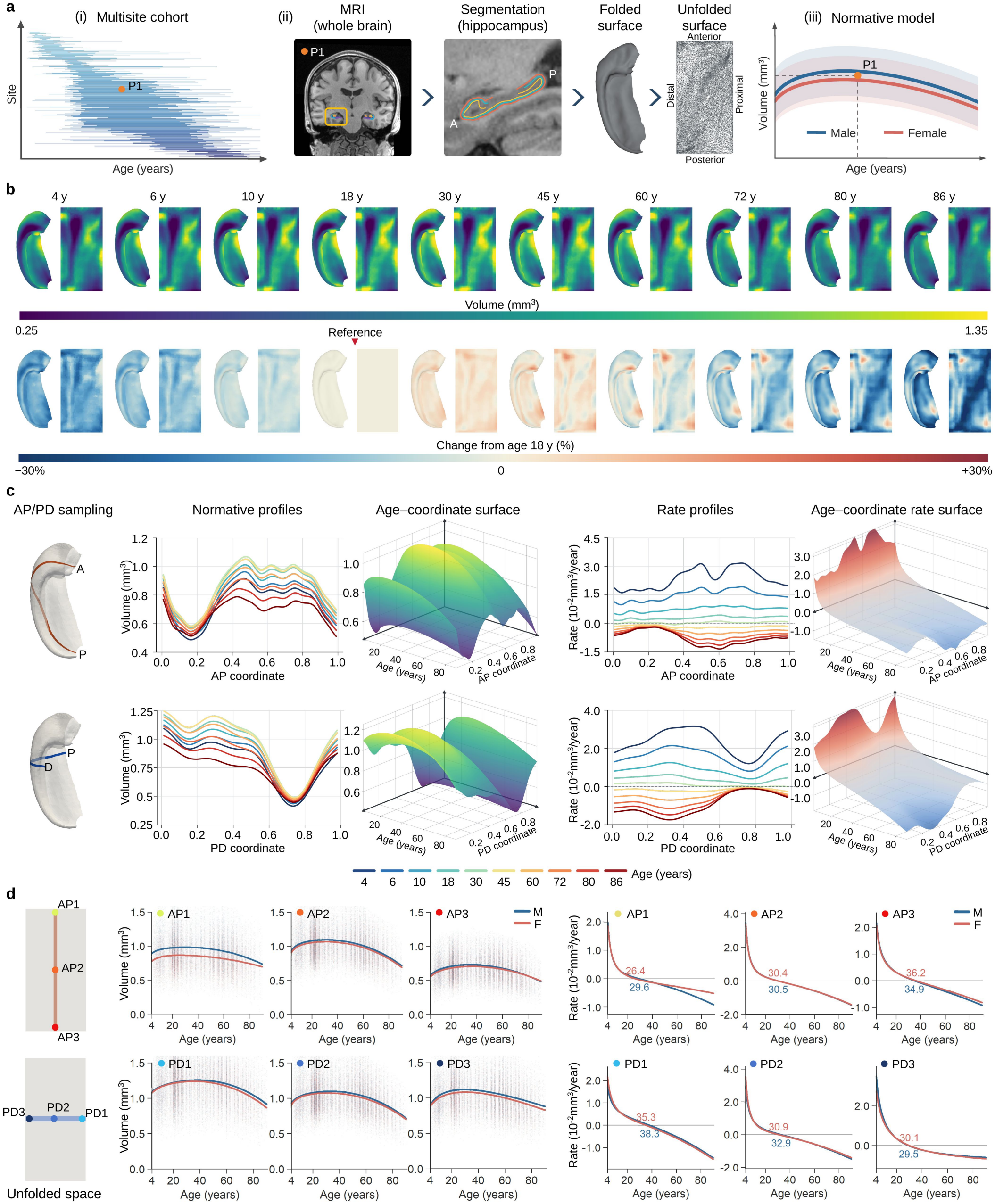
Vertex-wise normative charts reveal spatially heterogeneous lifespan trajectories of hippocampal volume. **a,** Age distributions of 37,963 MRI scans from 34,973 healthy individuals aged 4–90 years across 156 sites (**i**). Rows are ordered by increasing mean age, with color indicating mean age. Pale lines span the observed age range and dark segments span the 10th–90th percentiles. MRI, hippocampal segmentation and folded and unfolded surfaces are shown for P1, a female participant aged 39 years (**ii**). Lines show sex-specific fitted mean trajectories of bilateral hippocampal volume (**iii**). Shading denotes 95% individual reference intervals obtained by adding the 2.5th and 97.5th percentiles of out-of-fold residuals pooled within each sex to the fitted means. Orange dots indicate P1’s age and acquisition site in **a(i)** and observed volume in **a(iii)**. **b,** Vertex-wise fitted volume at ten selected representative ages on folded and unfolded surfaces (top) and percentage differences relative to the fitted volume at age 18 at each vertex (bottom). **c,** Age-specific profiles and age–coordinate surfaces of fitted volume and annual rates of change along anterior–posterior (AP; top) and proximal–distal (PD; bottom) sampling paths, at normalized PD and AP coordinates of approximately 0.5, respectively. Line colors indicate age. **d,** Sex-specific fitted volume trajectories (left) and annual rates of change (right) at six vertices, with locations indicated in unfolded space. Faint points represent individual scans. Labels beside the rate curves give the age (years) at peak fitted volume for each sex. Blue and red denote males and females, respectively, in **a(iii)** and **d**. MRI, magnetic resonance imaging; M, male; F, female.

Hippocampal surfaces were reconstructed and unfolded into a common two-dimensional coordinate space defined by the anterior–posterior and proximal–distal axes, enabling comparison of corresponding vertices across individuals. We then established sex-specific normative models of local hippocampal volume in a vertex-wise manner, yielding lifespan reference trajectories per vertex across the hippocampal surface.

Maps of fitted volume at a range of selected representative ages, together with percentage differences relative to age 18, revealed spatially heterogeneous age-related changes across the hippocampal surface (**Fig. 1b**). At age 80, the median vertex-wise reduction in fitted volume relative to age 18 was 12.5%, but local reductions ranged from 0.5% to 23.3% (5th–95th percentiles) across the hippocampal surface. To further characterize these changes across age and anatomical position, we examined fitted volume profiles along selected anterior–posterior and proximal–distal sampling paths across the representative ages. At each displayed age, these profiles showed how local volume varied with position. The same vertex-wise models provided corresponding change rate profiles. Evaluating both volume and rates across the age range yielded age–coordinate volume surfaces and age–coordinate rate surfaces (**Fig. 1c**). Although local volume generally increased during early life and declined at older ages, the magnitude and timing of these changes varied across locations, with some locations undergoing pronounced changes while others remained comparatively stable. Even within a single proximal–distal sampling path, fitted volume at age 80 differed by more than twofold across positions (0.45– 1.03 mm^3^), while rates of volume decline at that age varied more than tenfold (0.11–1.48 × 10^−2^ mm^3^ per year).

At six representative vertices distributed along the anterior–posterior and proximal–distal axes, sex-specific trajectories showed differences in both the timing of peak fitted volume (26.4–38.3 years) and subsequent rates of decline (**Fig. 1d**). Across all vertices, the median age of maximum fitted volume was 34.1 years in males and 34.2 years in females, but peak timing varied by more than two decades across locations (5th–95th percentiles, 25.8–46.9 years in males and 24.9–50.8 years in females; **Supplementary Data 1**). Spatially heterogeneous lifespan trajectories were also observed in the dentate gyrus (**Extended Data Fig. 1**). We additionally established vertex-wise normative models of other morphological measures (i.e., thickness, surface area, gyrification, and curvature) in both the hippocampus and dentate gyrus. Interactive vertex-wise lifespan charts show how all five measures and their annual rates of change vary with age and anatomical location in both structures (**Supplementary Data 1**).

### Brain disorders converge on a common hippocampal disease axis

Having established vertex-wise normative models, we next examined how hippocampal volume deviates from these references in brain disorders. Local volume at each vertex was expressed as a *z* score relative to the normative model corresponding to an individual’s age and sex, providing an individual-level deviation map (**Extended Data Fig. 2**). We derived these deviation maps from 7,421 MRI scans of 7,203 patients across 14 neurological and psychiatric diagnostic groups spanning childhood to late life **(Fig. 2a; Supplementary Table 2**): Alzheimer’s disease (AD), mild cognitive impairment (MCI), cerebral small vessel disease (CSVD), Parkinson’s disease (PD), multiple sclerosis (MS), aquaporin-4 antibody-positive neuromyelitis optica spectrum disorder (NMOSD), epilepsy (EPI), schizophrenia (SZ), major depressive disorder (MDD), bipolar disorder (BD), generalized anxiety disorder (GAD), autism spectrum disorder (ASD), attention-deficit/hyperactivity disorder (ADHD), and cocaine use disorder (CUD). For each disorder, we subtracted the mean *z* map of age- and sex-matched healthy controls from the mean patient *z* map to account for residual offsets in the matched-control baseline, yielding a disorder-specific deviation map (Δ*z*; **Fig. 2b; Supplementary Table 3**).

**Fig. 2.**
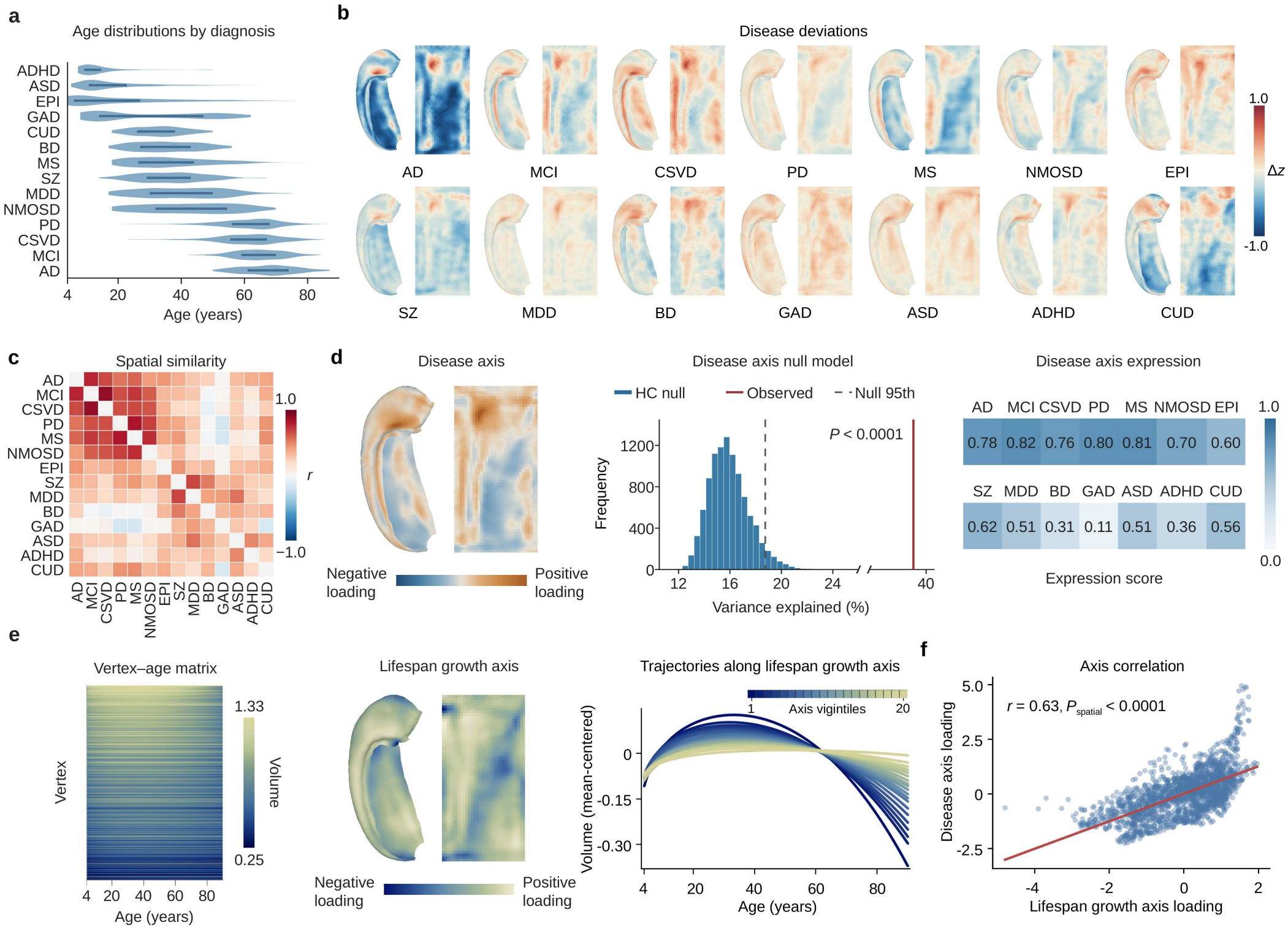
A common hippocampal disease axis aligns with the lifespan growth axis. **a,** Age distributions of 7,421 MRI scans from 7,203 patients across 14 diagnostic groups, ordered by increasing mean age. Violin widths show relative age density; dark segments span the 25th–75th percentiles. **b,** Disorder-specific hippocampal volume deviation maps (Δ*z*) on folded and unfolded surfaces. Δ*z* denotes mean patient *z* scores minus mean *z* scores in matched healthy controls. **c,** Pairwise spatial correlations (Pearson’s *r*) between the 14 deviation maps. **d,** The leading spatial component of the normalized deviation maps defines the disease axis (left). The histogram shows the null distribution of variance explained after replacing patient groups with matched healthy controls (10,000 resamples; middle). Red solid and gray dashed lines mark the observed value (39.1%; empirical *P* < 0.0001) and the null 95th percentile (18.7%), respectively. Expression scores for the disease axis are shown for each diagnostic group (right). **e,** Vertex-wise fitted hippocampal volume from ages 4–90 years (left), the lifespan growth axis derived from sex-specific normative trajectories (middle) and mean-centered volume trajectories averaged within 20 approximately equal-sized groups of vertices ranked by their loadings on this axis (right). **f,** Spatial correlation between the lifespan growth and disease axes. Each point represents one vertex, with the loadings on each axis standardized across vertices; the red line shows the linear fit. The *P*_spatial_ value was obtained using eigenstrapping. AD, Alzheimer’s disease; MCI, mild cognitive impairment; CSVD, cerebral small vessel disease; PD, Parkinson’s disease; MS, multiple sclerosis; NMOSD, neuromyelitis optica spectrum disorder (aquaporin-4 antibody-positive); EPI, epilepsy; SZ, schizophrenia; MDD, major depressive disorder; BD, bipolar disorder; GAD, generalized anxiety disorder; ASD, autism spectrum disorder; ADHD, attention-deficit/hyperactivity disorder; CUD, cocaine use disorder; HC, healthy controls.

The deviation maps showed positive spatial correlations for most pairs of disorders (median Pearson’s *r* = 0.31), with 26 of 91 pairs significant after spatial permutation testing and false discovery rate (FDR) correction (*P*_spatial,FDR_ < 0.05; **Fig. 2c** and associated Source Data). To quantify shared spatial variation across these disorders, we applied singular value decomposition to the 14 normalized deviation maps (see Methods). The leading spatial component constituted a common hippocampal disease axis (variance explained, 39.1%; **Fig. 2d**). For this shared spatial pattern, negative loadings on this axis marked locations that were more vulnerable across disorders, showing relatively greater volume reduction, whereas positive loadings marked locations of relative preservation. To test whether variation unrelated to disease could explain this shared pattern, we replaced each patient group with healthy individuals matched in age, sex and sample size and repeated the analysis 10,000 times using the deviation maps derived from the contrasts between healthy groups. The observed variance explained exceeded all null values (null 95th percentile, 18.7%; empirical *P* < 0.0001). All 14 diagnostic groups expressed the hippocampal volume disease axis in the same direction, with a median expression score of 0.61 (range, 0.11–0.82).

Across the five morphometric measures in both structures, the variance explained by the leading component ranged from 35% to 57% and exceeded the matched-control null expectation in every case (all empirical *P* < 0.0001; **Extended Data Fig. 3; Supplementary Figs. 3** and **4**). The expression of these shared spatial patterns varied across morphometric measures and between structures (**Supplementary Tables 4** and **5**). In each structure, 13 of the 14 diagnostic groups showed higher expression scores for at least one non-volume measure than for volume. In MCI, expression was consistently strong across all five measures in both structures (0.72–0.91). In GAD, expression was stronger for curvature than for volume in both the hippocampus (0.65 versus 0.11) and dentate gyrus (0.70 versus 0.03). In EPI, expression of the thickness disease axis differed markedly between the hippocampus and dentate gyrus (0.05 versus 0.59). Together, these findings indicate that, despite convergence on shared spatial patterns across disorders, the expression of these patterns varies with both the morphometric feature and the anatomical structure examined, suggesting complementary aspects of disease-related morphological alterations.

### Hippocampal vulnerability across disorders aligns with the lifespan growth axis

Development and aging are biological processes shared across individuals, and our normative models capture the lifespan changes in hippocampal morphology. To further examine the possible link between disease vulnerability and lifespan growth of the hippocampus, we first applied principal component analysis to the fitted lifespan trajectories of all vertices (**Fig. 2e**). The first principal component accounted for 93.9% of the variance among vertex trajectories, defining the hippocampal lifespan growth axis. Along this axis, fitted volume trajectories varied continuously from pronounced growth and subsequent decline at lower loadings to comparatively stable volume at higher loadings. For example, across ages 4–90, the difference between the maximum and minimum of the mean fitted volume trajectory was 0.50 mm^3^ for vertices in the lowest 5% of loadings, compared with 0.08 mm^3^ for those in the highest 5% (**Fig. 2e**).

Spatial correlation demonstrated that this lifespan growth axis closely aligned with the disease axis (*r* = 0.63, *P*_spatial_ < 0.0001; **Fig. 2f**). A similar alignment was observed for dentate gyrus volume (*r* = 0.65, *P*_spatial_ < 0.0001; **Extended Data Fig. 3**) as well as for thickness, surface area, gyrification, and curvature in both structures (all *P*_spatial_ < 0.0001; **Supplementary Figs. 3** and **4**). These correlations were also significant when tested against the matched healthy-control null model (all empirical *P* < 0.001; **Supplementary Fig. 5**).

To further characterize the anatomical distribution of the lifespan growth and disease axes for volume, we examined their spatial correlations with the anterior–posterior and proximal–distal coordinates, two established dimensions of hippocampal structural and functional organization^27,28^. No correlations survived FDR correction for either the hippocampus or the dentate gyrus (**Supplementary Table 6**), suggesting that the spatial organization of the two axes is not fully captured by the canonical anatomical gradient. Moreover, we examined the organization of the two axes across hippocampal subfields. For volume, vertices in the lowest decile of disease-axis loadings were confined to CA1 and the subiculum, encompassing 19.0% and 4.1% of their respective vertices, whereas the highest decile was most prevalent in CA2 and CA3 (26.2% and 20.6%, respectively). Notably, although CA1 had the largest proportion of vertices in the lowest decile, 9.9% of its vertices fell in the highest decile. Subfield identity accounted for only 10.2% of the spatial variance in the disease axis and 7.4% in the lifespan growth axis. The spatial correlation between the two axes was largely preserved after removing subfield means (*r* = 0.60 versus 0.63 before adjustment; *P*_spatial_ < 0.0001). Significant spatial correlations after subfield adjustment were also observed for the other four morphometric measures (*r* = 0.58–0.68; all *P*_spatial_ < 0.0001; **Supplementary Table 7**). These results suggest that the spatial organization of the two axes is not dependent on subfield identity.

Together, these findings suggest that the spatial organization of shared hippocampal vulnerability is closely linked to morphological changes across the healthy lifespan, with locations undergoing more pronounced lifespan-related changes tending to be relatively more vulnerable to diverse neurological and psychiatric disorders.

### Disease and lifespan growth axes capture cognition-related information across disorders

Given the prominent role of the hippocampus in cognition, it is logical to expect that the disease and lifespan growth axes more likely contain cognition-related information across disorders. To examine this hypothesis, we first characterized the spatial patterns of hippocampal volume deviations associated with cognitive performance. Using individual vertex-wise volume deviation maps as features, we fitted separate predictive models for eight diagnosis–assessment combinations across AD, MCI, CSVD, PD and MS, involving the Montreal Cognitive Assessment (MoCA), Mini-Mental State Examination (MMSE) and Symbol Digit Modalities Test (SDMT; see Methods). Cross-validated predictions significantly correlated with observed cognitive scores in all eight combinations (*r* = 0.17–0.46, all FDR-adjusted permutation *P* < 0.01; **Fig. 3a**). For each model, we applied the Haufe transformation^29^ to its weights to derive a cognition-related spatial pattern. These patterns showed considerable spatial similarity across disorders and assessments, i.e., 25 of 28 pairwise correlations were significant after spatial permutation testing and FDR correction (*P*_spatial,FDR_ < 0.05). They also showed spatial correspondence with the two axes, consistently more strongly with the disease axis than with the lifespan growth axis (|*r*| = 0.39–0.79 versus 0.16–0.46, respectively; **Fig. 3b**).

**Fig. 3.**
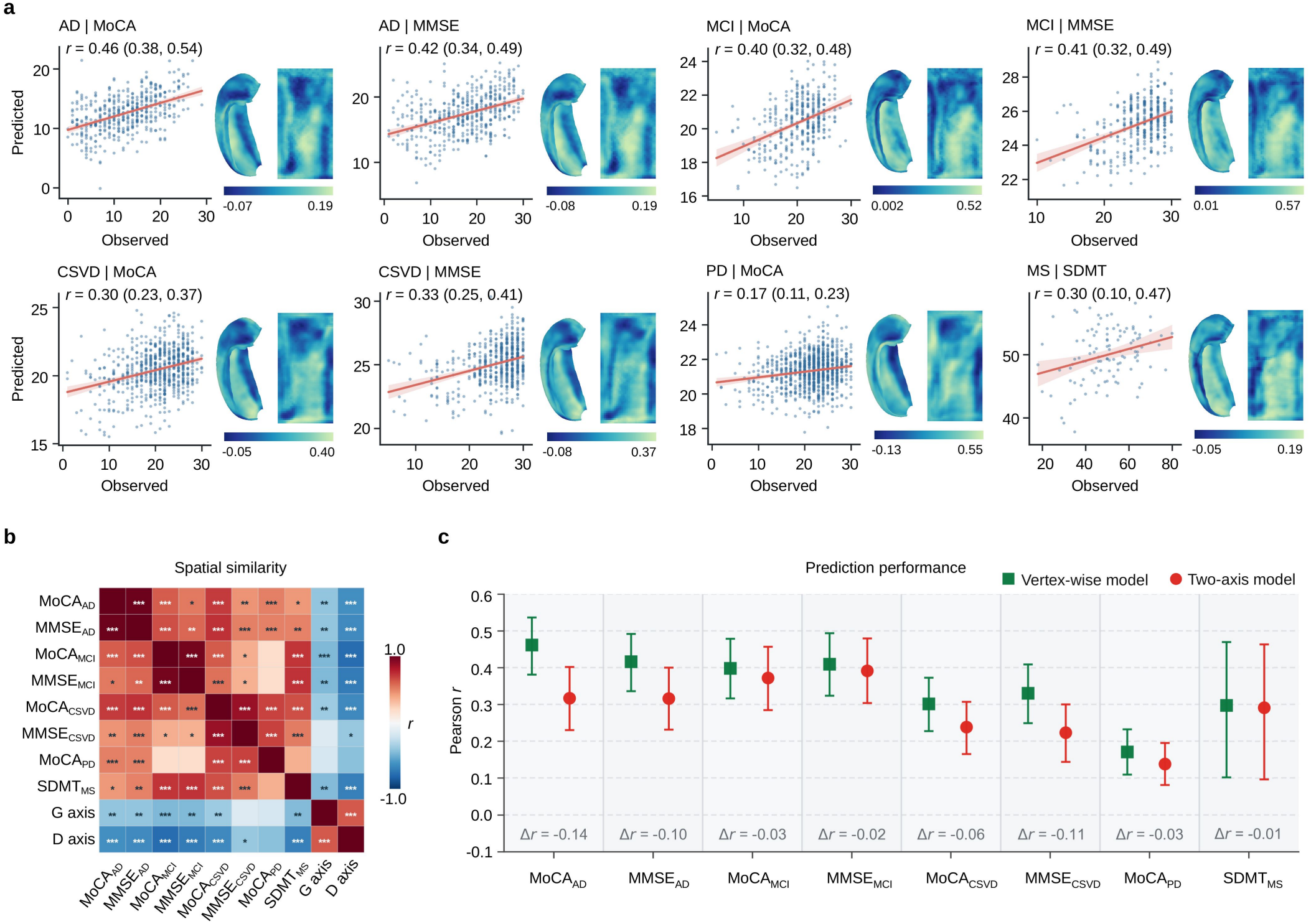
Hippocampal volume deviations predict cognitive performance across disorders. **a,** Observed and out-of-fold predicted cognitive scores from ridge regression models fitted separately for eight diagnosis–assessment combinations using vertex-wise hippocampal volume deviations. Each point represents one scan. Red lines show linear fits, with shading indicating 95% confidence intervals (CIs) for the fitted mean. Labels give Pearson’s *r* and its 95% CI. Folded and unfolded surfaces show the corresponding cognition-related Haufe patterns. **b,** Pairwise spatial correlations among the eight Haufe patterns, the lifespan growth axis (G axis) and the disease axis (D axis). Asterisks indicate spatial *P* values from eigenstrapping tests after Benjamini–Hochberg false discovery rate correction: \**P* < 0.05, \*\**P* < 0.01 and \*\*\**P* < 0.001. **c,** Prediction performance of vertex-wise models (green squares) and two-axis models using one expression score per axis (red circles). Δ*r* denotes the two-axis correlation minus the vertex-wise correlation. Intervals for *r* in **a** and error bars in **c** indicate 95% CIs estimated from 5,000 bootstrap resamples. AD, Alzheimer’s disease; MCI, mild cognitive impairment; CSVD, cerebral small vessel disease; PD, Parkinson’s disease; MS, multiple sclerosis; MoCA, Montreal Cognitive Assessment; MMSE, Mini-Mental State Examination; SDMT, Symbol Digit Modalities Test.

For simplicity, we next assessed how much of this cognition-related information could be captured by the two axes alone. To achieve this goal, we projected individual volume deviation maps onto the lifespan growth and disease axes to derive two expression scores, and then used them as the only predictors (see Methods). The two-axis models retained much of the predictive performance of the vertex-wise models, predicting cognitive scores in all eight combinations (*r* = 0.14–0.39, all FDR-adjusted permutation *P* < 0.001; **Fig. 3c**). Differences in predictive correlation were generally modest (Δ*r* = −0.14 to −0.01, two-axis minus vertex-wise), with predictive performance nearly unchanged in MCI, PD and MS (Δ*r* = −0.03 to −0.01). For dentate gyrus volume, the two-axis models yielded comparable predictive performance across all eight combinations (Δ*r* = −0.03 to +0.04; paired 95% confidence intervals included zero in seven of eight combinations; **Extended Data Fig. 4**). Across both structures and all five morphometric measures, the two-axis models yielded significant predictive correlations in 79 of 80 analyses of cognitive scores, compared with only 1 of 60 analyses of other clinical scores (FDR-adjusted permutation *P* < 0.05; **Supplementary Tables 8** and **9**), suggesting a certain degree of cognitive specificity.

To test transdiagnostic applicability, we then pooled data across the five disorders (2,615 MRI scans) to fit common vertex-wise and two-axis models, weighting diagnoses equally (see Methods). Both common models predicted cognitive performance (vertex-wise, *r* = 0.36; two-axis, *r* = 0.30; both FDR-adjusted permutation *P* < 0.001; **Extended Data Fig. 5a**). The common cognitive pattern derived from the vertex-wise model also showed stronger spatial correspondence with the disease axis than with the lifespan growth axis (*r* = −0.81 versus −0.49; both *P*_spatial,FDR_ = 0.00015; **Extended Data Fig. 5b; Supplementary Table 10**). We next assessed the generalizability in two independent cohorts whose patients were held out from all preceding analyses: a neurodegenerative sample from the Alzheimer’s Disease Neuroimaging Initiative (ADNI; *n* = 676) and a psychiatric sample with diverse and overlapping diagnoses from the Transdiagnostic Connectome Project (TCP; *n* = 119). In both cohorts, cognition-related patterns derived independently resembled the common cognitive pattern (**Extended Data Fig. 5c**). Applied without refitting, both common models predicted all four cognitive measures in these cohorts, including matrix reasoning and digit symbol matching in TCP, two assessments not included in the original analysis (vertex-wise, *r* = 0.34–0.42; two-axis, *r* = 0.33–0.35; all FDR-adjusted *P* < 0.001; **Extended Data Fig. 5d**). Corresponding results for the dentate gyrus and other morphometric measures are provided in **Extended Data Fig. 6** and **Supplementary Tables 11** and **12**. Together, these findings suggest that the relationship between hippocampal morphology and cognition is shared across disorders and generalizable to independent cohorts, with much of the information captured by the lifespan growth and disease axes.

### Neurobiological contextualization of the disease and lifespan growth axes

To achieve neurobiological contextualization of the two axes, we projected 30 reference maps involving neurotransmitter systems, bioenergetics, and other molecular markers onto the hippocampal surface (**Fig. 4b**; see Methods) and examined their spatial correspondence with the disease and lifespan growth axes **(Fig. 4a**). For hippocampal volume, six associations survived spatial permutation testing and FDR correction (*P*_spatial,FDR_ < 0.05). Specifically, the lifespan growth axis was associated with four bioenergetic maps (*r* = −0.51 to −0.44, *P*_spatial,FDR_ = 0.006–0.049), namely mitochondrial complex I (CI), complex IV (CIV), mitochondrial density (MitoD) and tissue respiratory capacity (TRC), and with the α_4_β_2_ nicotinic acetylcholine receptor map (*r* = 0.45, *P*_spatial,FDR_ = 0.037). The disease axis was associated with the translocator protein (TSPO) map (*r* = 0.54, *P*_spatial,FDR_ = 0.0075). No associations survived FDR correction for dentate gyrus volume (**Extended Data Fig. 7**). Results for all five morphometric measures in both structures are provided in **Supplementary Tables 13** and **14**.

**Fig. 4.**
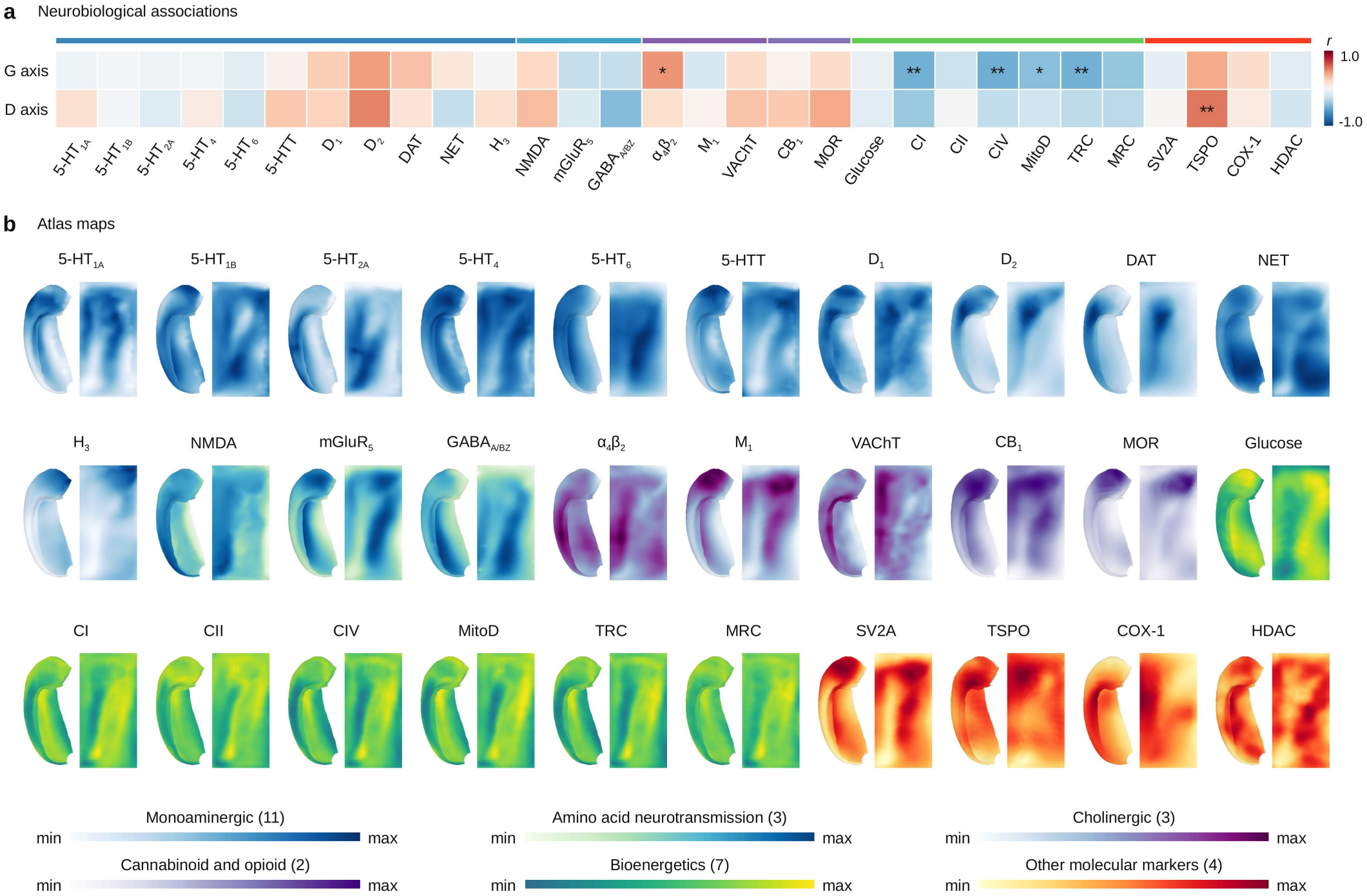
Neurobiological contextualization of the hippocampal lifespan growth and disease axes. **a,** Spatial correlations (Pearson’s *r*) of 30 neurobiological reference maps with the lifespan growth axis (G axis) and the disease axis (D axis) for hippocampal volume. Blue and red indicate negative and positive correlations, respectively. Colored bars indicate the map categories shown in **b**. Asterisks denote spatial *P* values from eigenstrapping tests after Benjamini–Hochberg false discovery rate correction (\**P* < 0.05, \*\**P* < 0.01). **b,** Reference maps shown on folded (left) and unfolded (right) hippocampal surfaces, in the same order as in **a**. Color scales span the minimum and maximum values of each map. 5-HT_1A_, 5-HT_1B_, 5-HT_2A_, 5-HT_4_ and 5-HT_6_, serotonin receptor subtypes 1A, 1B, 2A, 4 and 6, respectively; 5-HTT, serotonin transporter; D_1_ and D_2_, dopamine receptor subtypes 1 and 2, respectively; DAT, dopamine transporter; NET, norepinephrine transporter; H_3_, histamine H_3_ receptor; NMDA, N-methyl-D-aspartate receptor; mGluR_5_, metabotropic glutamate receptor 5; GABA_A/BZ_, benzodiazepine binding site of the γ-aminobutyric acid type A receptor; α_4_β_2_, α_4_β_2_ nicotinic acetylcholine receptor; M_1_, muscarinic acetylcholine receptor 1; VAChT, vesicular acetylcholine transporter; CB_1_, cannabinoid receptor type 1; MOR, μ-opioid receptor; CI, CII and CIV, activities of mitochondrial complexes I, II and IV, respectively; MitoD, mitochondrial density; TRC, tissue respiratory capacity; MRC, mitochondrial respiratory capacity; SV2A, synaptic vesicle glycoprotein 2A; TSPO, translocator protein; COX-1, cyclooxygenase-1; HDAC, histone deacetylase.

### Sensitivity analyses

We assessed the robustness of the normative models, the two axes and their spatial correspondence (see Methods). For the normative models, we (i) evaluated calibration using out-of-sample *z* scores of healthy individuals from five-fold and split-half cross-validation, and (ii) refitted the volume models and re-derived both axes with estimated total intracranial volume (eTIV) as an additional covariate to account for head size. To examine dependence on the sample, we re-derived the normative models and both axes (iii) independently in two halves of the healthy and patient samples and (iv) in a population-restricted sample comprising only Chinese participants (4–84 years; 11 diagnostic groups), with model calibration evaluated using five-fold cross-validation. For the disease axis, we re-derived it (v) without subtraction of matched-control maps and (vi) after leaving out each disorder in turn and from 10,000 balanced samples of 100 patient scans per disorder. For the correspondence between the two axes, we (vii) re-estimated it after adjusting both axes for normative residual variability.

Out-of-sample *z* scores were well calibrated for all five morphometric measures in both structures in the full-sample, split-half and population-restricted models (median across vertices: mean *z*, 0.00; s.d., 1.00; 94.4–95.1% within ±1.96; **Supplementary Figs. 6–8**), and the same happened for the eTIV-adjusted volume models (**Supplementary Fig. 9a**). Spatial correlations of the lifespan growth and disease axes were *r* > 0.99 and *r* > 0.98, respectively, between eTIV-adjusted and original models, and 0.99–1.00 and 0.94–0.97 between independent halves (**Supplementary Figs. 9b** and **10a,b**). Both axes were also highly reproducible across the population-restricted, full-sample and age- and diagnosis-aligned analyses (pairwise *r* = 0.89–1.00 and 0.96–0.99, respectively; **Supplementary Fig. 11a,b**). The disease axis was largely unchanged without matched-control subtraction (*r* = 0.98–0.99), after leaving out any single disorder (median *r* > 0.99) and under balanced sampling (median *r* = 0.93–0.98; **Supplementary Figs. 12a,c** and **13**). In the analysis without control subtraction, the leading component also exceeded the matched-control null distribution across all ten structure–measure combinations (all empirical *P* < 0.005; **Supplementary Fig. 12b,d**). The correspondence between the lifespan growth and disease axes was also preserved across sensitivity analyses: for hippocampal volume (*r* = 0.63 in the main analysis), it was *r* = 0.62 after eTIV adjustment, 0.59 and 0.67 in the two halves, 0.62 in the population-restricted analysis and 0.67 after adjustment for residual variability. Across both structures and all five morphometric measures, correlations ranged from 0.52 to 0.74 in the split-half, population-restricted and residual-variability analyses (all *P*_spatial_ < 0.0001; **Supplementary Figs. 10c, 11c** and **14b,d**).

## Discussion

A more fine-grained characterization of hippocampal morphology can provide a more detailed perspective on normal development and aging and, in turn, on the patterns of hippocampal alteration across brain disorders. Here, we established vertex-wise normative models of five morphometric measures in the hippocampus and dentate gyrus and furthermore characterized morphological deviations across 14 neurological and psychiatric disorders. We identified two parsimonious spatial axes: a lifespan growth axis derived from normative lifespan trajectories and a disease axis capturing common patterns of morphological deviations shared across disorders. The two axes were closely aligned across all five morphometric measures in both structures, with locations undergoing more pronounced change across the healthy lifespan tending to be relatively more vulnerable to disease. Furthermore, individual-level expression of the two axes captured generalizable cognition-related information, and we further parsed their neurobiological contextualization using a rich set of molecular and bioenergetic reference maps. Collectively, our findings reveal a shared spatial organization of hippocampal changes across the healthy lifespan and in disease, suggesting that normal development and aging offer a unifying framework for understanding hippocampal vulnerability across brain disorders.

The vertex-wise lifespan charts revealed substantial heterogeneity in the magnitude and timing of age-related change within the hippocampus. Local volume generally increased and then declined across the lifespan, with a median age at peak of about 34 years across locations, in agreement with normative trajectories of hippocampal volume at the global level^15^. Yet locations differed by more than two decades in the age at peak and several-fold in the magnitude of change. This age-related heterogeneity has been noted even at coarser scales, between hippocampal subfields^15,30^ and between lamellae (thin slices along the long axis)^21^. Our charts extend these observations from discrete anatomical subdivisions to every location on the hippocampal and dentate gyrus surfaces, providing a more fine-grained reference for normal development and aging. Within this common spatial framework^26^, morphological deviations can be compared location by location across disorders that occur at different stages of life.

Based on these charts, we found that the hippocampal deviation maps of 14 neurological and psychiatric disorders share a common spatial pattern, termed the disease axis. This axis reflects a relative pattern that orders locations within the hippocampus from those more vulnerable across disorders to those more preserved. In the cerebral cortex, it is evident that structural alteration patterns are shared across a wide range of neurological and psychiatric disorders^10,11,31^. Among six major psychiatric disorders, for instance, a single shared profile explains about half of the variance in regional cortical thickness alterations^13^. Alterations common to multiple disorders also tend to converge on highly interconnected regions, i.e., network hubs^10,12^. In the hippocampus, alterations in volume and shape have been reported in many disorders^3,15,32,33^. The disease axis further shows how these alterations are distributed within the structure. Beyond this shared pattern, each disorder retained spatial variation not captured by the disease axis, consistent with previous reports of disorder-specific hippocampal alterations^2,15,21^. The degree to which a disorder followed the shared pattern differed between morphometric measures and between the hippocampus and dentate gyrus. This suggests that the different measures, which capture distinct aspects of morphology^26,34^, and the two structures differ in their sensitivity to disorders and provide complementary information.

In healthy individuals, a single dominant spatial dimension, identified as the lifespan growth axis, captured most of the variation among local volume trajectories. Along this axis, locations ranged from pronounced growth and later decline to comparative stability. Although derived without any patient data, this axis closely aligned with the disease axis: the more a location changed across the healthy lifespan, the more vulnerable it tended to be across disorders. The spatial organization of the two axes extended beyond conventional anatomical descriptions of the hippocampus. Neither axis simply followed the anterior–posterior or proximal–distal dimension^27,35^. In addition, most of the spatial variation in both axes occurred within hippocampal subfields. The most vulnerable locations lay in CA1 and, to a lesser extent, the subiculum. This pattern agrees with the increased vulnerability of CA1 to diverse insults^36,37^. Yet CA1 also contained some of the more preserved locations, which may be obscured by a single mean for CA1. After controlling for subfields, the two axes remained aligned, suggesting independence of subfield identity.

This alignment in the hippocampus echoes that at the whole-brain level. A network of regions that matures late and declines early resembles the pattern of abnormalities in schizophrenia and Alzheimer’s disease^38^. A cortical pattern shared by normal maturation and aging likewise resembles the profiles of brain abnormalities in numerous psychiatric disorders^39^. Our findings extend the neural links between normative change and disease^40,41^ to the more fine-grained anatomy of a single structure. Two explanations could account for this alignment. First, locations with a high capacity for structural change may be intrinsically more susceptible to disease insults, as proposed for highly plastic regions such as the hippocampus^4,42^. Second, disorders may accentuate changes that occur across the healthy lifespan, as suggested by the older-appearing brains seen in several disorders^43^.

We found that the patterns of hippocampal morphological deviation associated with cognitive performance were similar across disorders and assessments. These cognition-related patterns corresponded with both axes, more closely with the disease axis. The locations most vulnerable across disorders tended to be those where deviation was most strongly associated with cognition. Consistent with this, there is evidence that a hippocampal volume reduction shared by major depression, bipolar disorder and schizophrenia spectrum disorders relates to executive performance^32^. Among neurodegenerative disorders, the atrophy pattern that characterizes Alzheimer’s disease, which includes the hippocampus, predicts cognitive decline in Parkinson’s disease^44^. More importantly, the cognition-related information in hippocampal morphology was largely captured by the two axes alone. Two expression scores along the two axes per individual retained much of the predictive performance of models based on all vertices. A common two-axis model fitted across five disorders predicted cognition in independent neurodegenerative and psychiatric cohorts without refitting, an important criterion for brain-based predictive modeling of behavior^45^. In addition, the two-axis models failed to predict other clinical scores, suggesting a certain degree of cognitive specificity.

Although closely aligned, the two hippocampal axes were related to different reference maps. The lifespan growth axis was associated with maps of mitochondrial bioenergetics^46^, indicating locations with more pronounced lifespan change had higher mitochondrial density and respiratory capacity. This association fits both phases of lifespan change. Brain development is energetically costly, with glucose demand peaking in childhood^47^. In later life, compromised bioenergetics is a hallmark of brain aging^48^. Local energy metabolism may therefore shape lifespan change across the hippocampus. By contrast, the disease axis was associated with translocator protein (TSPO), with higher signal at relatively preserved locations. In humans, TSPO signal reflects the density of glial and other inflammatory cells^49^. Glial cells sustain neurons and are implicated in both neurodegenerative^50^ and psychiatric^13,51^ disorders. Accordingly, one may speculate that local glial support may influence the vulnerability shared across disorders.

Several limitations should be considered. First, our charts span ages 4–90 years. They do not capture infancy and part of early childhood, a key period of rapid brain growth^19^, or ages beyond 90 years. Second, how disorders not included in this study relate to the disease axis remains an open question. Third, the two axes capture shared patterns of hippocampal variation. Individuals with similar scores on both axes may nevertheless differ in the location and magnitude of their morphological deviations. Such more nuanced differences between individuals warrant further exploration. Fourth, the neurobiological reference maps were derived from independent samples and reflect the typical intrinsic organization of the adult hippocampus. Their spatial correspondence with the two axes cannot establish how these biological processes influence hippocampal changes across the lifespan or vulnerability to disease. Fifth, our cross-sectional data cannot disentangle the causal nature. Future longitudinal studies with follow-up scans in patients could track how individual deviations from the normative models evolve over the course of disease. Finally, we examined the hippocampus on its own. As the hippocampus constitutes one component of the complex brain network and by no means functions in isolation, a more comprehensive understanding of this key structure will rely on investigating its interactions with other regions across the whole brain.

Based on MRI data from a large healthy sample and patients with a wide range of neurological and psychiatric disorders, we parsed the spatial organization of the hippocampus, manifesting parsimoniously as two closely aligned patterns, the disease and lifespan growth axes. Alterations in disorders from childhood to late life tended to converge on the locations that change most across the healthy lifespan. The observation that disorders differing in cause and clinical course shared this disease axis suggests a common basis for hippocampal vulnerability. The two axis scores condense an individual’s normative deviations^18,19^ into a compact description of the hippocampus that captures cognition-related information across diagnoses. More broadly, this framework can be applied to test whether normal lifespan change marks shared vulnerability in other brain structures.

## Methods

### Datasets and participants

We assembled multisite T1-weighted structural magnetic resonance imaging (MRI) data from research consortia and publicly available datasets, including the Chinese Brain Health Imaging Consortium (CHART), Southwest University Adult Lifespan Dataset (SALD), Chinese Human Connectome Project (CHCP), Autism Brain Imaging Data Exchange I and II (ABIDE I and II), ADHD-200, Strategic Research Program for the Promotion of Brain Science (SRPBS), Information eXtraction from Images (IXI), Alzheimer’s Disease Neuroimaging Initiative (ADNI) and selected OpenNeuro datasets. Participants were included on the basis of available structural MRI data and relevant demographic and clinical information. No statistical methods were used to predetermine sample sizes. Cohort-level sample sizes, age ranges, acquisition sites and MRI acquisition characteristics of the healthy reference sample, including scanner field strength and voxel size, are summarized in **Supplementary Table 1**.

The primary analyses included 37,963 MRI scans from 34,973 healthy individuals aged 4–90 years and 7,421 MRI scans from 7,203 patients across 14 neurological and psychiatric diagnostic groups. MRI scans were treated as separate observations in the subsequent normative modeling. All scans from the same participant were assigned to the same partition in cross-validation and split-half analyses. Healthy control status and clinical diagnoses were determined from information provided by the contributing studies. Two additional patient samples from ADNI and the Transdiagnostic Connectome Project (TCP) were held out from the primary analyses and used exclusively for independent validation of cognitive predictions and cognition-related spatial patterns. Demographic characteristics and available cognitive and clinical assessments for all patient samples are summarized in **Supplementary Table 2**.

The CHART data were collected under protocols approved by the Ethics Committees of Beijing Tiantan Hospital, Capital Medical University (Nos. KY-2019-050-02, KY-2019-140-02, KY-2024-221-02 and KY-2025-203-03). Written informed consent was obtained from participants or their legal guardians where required, while consent was waived by the relevant ethics committees for certain retrospective cohorts. Publicly available and third-party datasets were collected under the ethics approvals and informed-consent procedures of their respective original studies. The present secondary analyses were conducted in accordance with applicable institutional approvals and data-use agreements.

### MRI processing and hippocampal morphometry

#### Hippocampal segmentation and surface reconstruction

Following initial screening for participant eligibility and image quality, T1-weighted MRI scans were processed using HippUnfold v2^26,52^. This pipeline combines deep learning-based tissue segmentation with surface reconstruction and hippocampal unfolding. Inner, midthickness, and outer surfaces were generated for the hippocampus and dentate gyrus in both hemispheres. Intrinsic anterior–posterior and proximal–distal coordinates were derived by solving Laplace equations directly on individual surface meshes. Hippocampal alignment was further refined through two-dimensional registration in unfolded space. Subject-specific surfaces of both structures were resampled onto common meshes using their unfolded coordinates, establishing vertex-wise correspondence across individuals while retaining subject-specific anatomical geometry.

#### Quality control

Quality control (QC) comprised initial image screening, assessment of processing completeness, automated segmentation QC and visual inspection (**Supplementary Fig. 1**). Scans with poor image quality, unsuccessful processing or incomplete outputs were excluded. Automated segmentation QC was based on the Dice coefficients provided by HippUnfold, which quantify the spatial overlap between the automated hippocampal segmentation and a registration-based reference mask. Only scans with a Dice coefficient of at least 0.65 in both hemispheres proceeded to visual inspection. Assessors blinded to diagnostic status subsequently inspected all segmentations meeting this criterion in coronal, sagittal and axial views to assess anatomical coverage and segmentation boundaries. Scans were excluded if visual inspection revealed segmentation errors, including omission of target tissue or inclusion of non-target tissue. The distributions of Dice coefficients across age and diagnostic groups, together with representative examples of segmentations that passed or failed QC, are shown in **Supplementary Fig. 2**.

#### Vertex-wise morphometry

Five vertex-wise morphometric measures were obtained for the hippocampus and dentate gyrus: volume, surface area, thickness, gyrification and curvature. All morphometric analyses were performed at the 2k surface density. Thickness, gyrification and curvature were obtained directly from HippUnfold outputs. Surface area and volume were calculated from the corresponding inner and outer 2k surfaces in individual T1-weighted MRI space. Local surface area was calculated as the mean area of corresponding inner and outer triangular faces, and local volume was calculated from the geometry enclosed between these faces^34^. Face-wise measurements were aggregated at the vertex level using a local weighting scheme.

### Harmonization and normative modeling

#### Site harmonization

To account for systematic differences in morphometric measurements across acquisition sites, we applied ComBat with generalized additive models (ComBat-GAM)^53,54^, implemented in the Python package neuroHarmonize. Harmonization was performed separately for each morphometric measure, hemisphere and structure, with acquisition site specified as the batch variable. Age was modeled as a smooth term and sex was included as a covariate to preserve biological variation associated with age and sex. Site-specific location and scale effects were estimated within an empirical Bayes framework using the healthy reference sample. All acquisition sites in the patient samples were represented in the healthy reference sample, and the corresponding harmonization parameters estimated from healthy controls were applied to patient data without re-estimation.

#### Vertex-wise normative modeling

Vertex-wise normative models were constructed using multivariable fractional polynomial regression (MFPR), which was selected on the basis of its performance and computational efficiency in a previous benchmarking study of brain morphometry^55^. Using the R package mfp^56^, models were fitted separately for males and females at each vertex of the hippocampus and dentate gyrus based on harmonized morphometric measurements from healthy individuals aged 4–90 years. Age was the sole explanatory variable, and a Gaussian error distribution was assumed. Fractional polynomials of up to degree two were considered, with the functional form selected using the closed-testing procedure implemented in mfp. Extreme morphometric values falling more than twice the interquartile range below the first quartile or above the third quartile were excluded before fitting each vertex-wise model. Final normative trajectories were estimated using the full eligible healthy reference sample.

#### Normative deviation scores

To quantify individual deviations from the normative trajectories, differences between observed and expected morphometric values were standardized using a model-specific prediction-error scale estimated through five-fold cross-validation. The healthy reference data were partitioned into five folds stratified by age and acquisition site within each sex. In each iteration, harmonization parameters were estimated from the four training folds and applied to the remaining fold, and models were fitted to four folds and evaluated on the remaining fold, with the same outlier-screening procedure applied separately to the training and validation subsets. For each normative model, the root mean squared error (RMSE) was calculated on the held-out data and averaged across the five folds ( RMSE*_m_*). Individual normative deviation scores were then calculated as

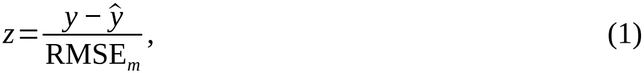

where *y* is the observed harmonized morphometric value, *ŷ* is the expected value derived from the final normative model for the corresponding age and sex, and RMSE*_m_* is the corresponding mean cross-validation RMSE. Positive and negative *z* scores indicate measurements above and below the age- and sex-specific normative expectation, respectively.

#### Lifespan trajectories and rates of change

Lifespan trajectories were generated by evaluating the fitted models across ages 4–90 years. Age-related rates of change were derived from the first derivatives of the fitted trajectories with respect to age. Percentage differences in fitted volume were expressed relative to the corresponding fitted values at age 18. For visualization, fitted vertex-wise trajectories and their rates of change were arranged by anatomical position along selected anterior–posterior and proximal–distal sampling paths to generate three-dimensional surfaces.

### Construction of the disease and lifespan growth axes

#### Disorder-specific deviation maps

Individual vertex-wise *z* maps were generated for patients and healthy controls using the normative modeling framework described above. For each diagnostic group, healthy controls were matched to patients in a 1:1 ratio based on age and sex, with preference given to the same acquisition site (**Supplementary Table 3**). To account for residual site- and sample-specific offsets in normative deviations, the mean matched-control *z* map was subtracted from the mean patient *z* map to obtain a disorder-specific deviation map (Δ*z*). Values at corresponding vertices in the left and right hemispheres were averaged. Pairwise spatial correlations were calculated between the 14 disorder-specific deviation maps, with false discovery rate (FDR) correction across the 91 unique disorder pairs for each structure and morphometric measure.

### Construction of the disease axis

To identify the dominant spatial pattern shared across disorders, the disorder-specific deviation maps were assembled into a matrix with diagnostic groups as rows and vertices as columns. Each map was centered by its spatial median, scaled by 1.4826 times the median absolute deviation, winsorized at ±6 and normalized to unit Euclidean norm. Singular value decomposition was then applied directly to the normalized matrix **X**, without centering across diagnostic groups, to capture the spatial pattern common to them. The first right singular vector, **D**, defined the disease axis, and the variance it explained was quantified as the squared leading singular value divided by the sum of all squared singular values. The expression of the disease axis across diagnostic groups was quantified by projecting each normalized disorder map onto this axis (**s**=**X D**), where each element of **s** represents the expression score of a diagnostic group, equivalent to the cosine similarity between its normalized deviation map and the disease axis. The direction of the disease axis was aligned with the mean of the normalized disorder-specific deviation maps.

#### Construction of the lifespan growth axis

To characterize the dominant spatial pattern of morphometric change across the healthy lifespan, fitted normative trajectories were sampled at equally spaced ages between 4 and 90 years and averaged across corresponding vertices in the two hemispheres. For each sex, each vertex’s trajectory was centered by subtracting its mean across ages, and principal component analysis was applied to the resulting vertex-by-age matrix without further centering or scaling, retaining spatial differences in the magnitude of age-related change. The vertex-wise scores of the first principal component (PC1) defined the sex-specific lifespan growth axis. The direction of the axis was aligned with the spatial pattern of net morphometric change from age 4 to 90 years (age 90 minus age 4). The consensus lifespan growth axis, **G**, was obtained as the normalized mean of the sign-aligned, unit-length male and female axes. To visualize the continuum of age-related change captured by this axis, vertices were ranked by their loadings on this axis and divided into 20 approximately equal-sized groups, within which the centered normative trajectories were averaged. For hippocampal volume, the range of the mean trajectory within each of the two extreme groups was calculated as the difference between its maximum and minimum fitted values across ages 4–90.

The lifespan growth and disease axes were derived separately for each structure and morphometric measure and compared using spatial correlations.

#### Healthy-control null model

To test whether the shared spatial pattern across disorders and its alignment with the lifespan growth axis could be explained by variation among healthy individuals, each diagnostic group was replaced by a group of healthy controls matched in age, sex and sample size, with preference given to the corresponding acquisition sites. Each group was contrasted with a second, non-overlapping group of matched healthy controls to generate a pseudo-disease deviation map. The analysis was repeated 10,000 times, applying the same normalization and decomposition procedures to the resulting healthy-control contrasts. A one-sided empirical *P* value was calculated by comparing the variance explained by the observed leading component with the corresponding null distribution. For each resample, we also correlated the leading spatial component with the corresponding lifespan growth axis, which was held fixed across resamples. A two-sided empirical *P* value was calculated by comparing the absolute observed correlation between the lifespan growth and disease axes with the absolute null correlations. Both empirical *P* values were calculated using a plus-one correction^57^.

### Spatial correlation analysis

Throughout the study, spatial correspondence between maps was quantified using Pearson’s correlation coefficient (*r*) across vertices. To account for spatial autocorrelation, statistical significance was assessed using eigenstrapping^58^, following its application to hippocampal surface maps^24,27^. Surrogate maps were generated through random rotations of 200 geometric eigenmodes derived from the corresponding folded surface mesh. For each spatial comparison, 10,000 surrogate maps were generated to construct a null distribution of correlation coefficients. Two-sided empirical spatial *P* values (*P*_spatial_) were calculated from the proportion of null correlations with absolute values at least as large as that of the observed correlation, using a plus-one correction. Where applicable, multiple testing was corrected using the Benjamini–Hochberg FDR procedure^59^, yielding FDR-adjusted spatial *P* values (*P*_spatial,FDR_).

To characterize the anatomical distribution of the lifespan growth and disease axes, we correlated each axis with the intrinsic anterior–posterior and proximal–distal coordinates defined by HippUnfold, with FDR correction across the four tests within each structure and morphometric measure. We additionally examined the spatial organization of the two axes in relation to hippocampal subfields defined by the HippUnfold multihist7 atlas^52^ (subiculum and CA1–CA4). For each axis, we quantified the proportion of spatial variance explained by subfield identity (η^2^) as the ratio of the between-subfield sum of squares to the total sum of squares. To assess the extent to which the spatial correspondence between the lifespan growth and disease axes was attributable to differences between subfields, we subtracted the mean loading within each subfield separately for the two axes and correlated the resulting residual maps. Statistical significance was assessed using the spatial correlation procedure described above. We defined the lowest and highest deciles of disease-axis loadings across all hippocampal vertices. For each subfield, we calculated the percentage of its vertices in each of these two deciles. These analyses were performed separately for each of the five morphometric measures (**Supplementary Table 7**).

### Cognitive prediction and spatial patterns

#### Prediction from vertex-wise deviation maps

We used individual left–right-averaged vertex-wise normative *z* maps to predict cognitive performance in eight diagnosis–assessment combinations: the Montreal Cognitive Assessment (MoCA) and Mini-Mental State Examination (MMSE) in Alzheimer’s disease (AD), mild cognitive impairment (MCI) and cerebral small vessel disease (CSVD), the MoCA in Parkinson’s disease (PD), and the Symbol Digit Modalities Test (SDMT) in multiple sclerosis (MS). Separate ridge regression models were fitted for each combination using vertex-wise *z* values as the sole predictors, without including age, sex, acquisition site or other non-imaging variables. Model performance was evaluated using 20 repetitions of five-fold cross-validation. Outer folds were balanced by acquisition site independently of cognitive scores. Within each outer training fold, predictors were standardized to zero mean and unit variance, and the regularization parameter was selected using leave-one-out cross-validation. The fitted model and training-derived standardization parameters were subsequently applied to the held-out fold.

Out-of-fold predictions were averaged across repetitions for each observation, and predictive performance was quantified using Pearson’s correlation between predicted and observed cognitive scores. The 95% confidence intervals were estimated from the 2.5th and 97.5th percentiles of 5,000 observation-level bootstrap resamples of the observed and predicted score pairs. Statistical significance was assessed using 10,000 permutations of cognitive scores within acquisition sites^60,61^. For each permutation, the entire modeling procedure, including preprocessing, regularization parameter selection and model fitting, was repeated using the same cross-validation partitions. Because positive correlations between predicted and observed scores indicate successful prediction in the intended direction^62^, one-sided empirical *P* values were calculated from the proportion of null correlations equal to or greater than the observed correlation, using a plus-one correction.

### Cognition-related spatial patterns

To characterize the spatial patterns of morphometric deviations associated with cognitive performance, we applied the Haufe transformation^29^ to the ridge regression weights. Within each training fold, the pattern value at vertex *v* was calculated as

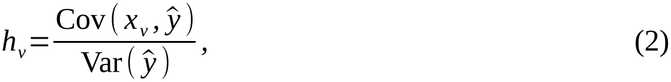

where *x_v_* denotes the standardized predictor at vertex *v* and *ŷ* denotes the fitted cognitive score within the training set. The resulting Haufe patterns were averaged across training folds and repetitions and expressed in the original cognitive scoring direction. We examined spatial similarity among the cognition-related patterns and their spatial correspondence with the lifespan growth and disease axes using the spatial correlation procedure described above. FDR correction was applied across all pairwise comparisons among these maps and the two axes.

### Prediction from disease and lifespan growth axis expression

To assess the extent to which the two axes captured information relevant to cognitive performance, individual deviation maps were projected onto the previously derived lifespan growth and disease axes, which were constructed without reference to cognitive data. Individual axis expression scores were calculated as *s_i_* _, G_=**z^T^_i_G** and *s_i_*_, D_=**z^T^_i_D**, where **z***_i_* denotes the vertex-wise deviation map of observation *i*, and **G** and **D** are the corresponding unit-length spatial axes. The two expression scores were entered jointly into a ridge regression model (two-axis model) in place of the full set of vertex-wise predictors. Both models were evaluated using the same analysis samples, cross-validation partitions and modeling procedures. Identical permutations were used for both models, and FDR correction was applied across cognitive outcomes separately for each structure, morphometric measure and model. Differences in predictive performance were quantified as the Pearson correlation of the two-axis model minus that of the full vertex-wise model, with 95% confidence intervals estimated using paired observation-level bootstrap resampling. Analyses were performed separately for each structure and morphometric measure.

The same prediction and permutation procedures were applied to six additional clinical assessments, and the corresponding vertex-wise Haufe patterns were compared with the two axes (**Supplementary Table 9**).

### Cross-disorder cognitive modeling and independent validation

#### Cross-disorder cognitive modeling

To identify morphometric patterns associated with cognitive performance across disorders, we pooled imaging and cognitive data from the five diagnostic groups included in the cognitive prediction analyses, with one observation per MRI scan. Cognitive scores were standardized separately within each diagnosis and assessment, and the available standardized scores were averaged to derive a common cognitive score for each observation. Observations were weighted inversely to their diagnostic group size to give each group equal total weight. To focus on within-diagnosis variation in cognitive performance, both imaging features and common cognitive scores were additionally adjusted for diagnosis using weighted linear regression. Imaging features were subsequently standardized, and disease-balanced ridge regression models were fitted using either the full set of vertex-wise features or the two expression scores derived from the lifespan growth and disease axes.

Both models were evaluated using 20 repetitions of five-fold cross-validation, with the regularization parameter selected using inner five-fold cross-validation by minimizing disease-balanced mean squared error. All preprocessing parameters were estimated within the corresponding training partitions and applied to the held-out data. Held-out predictions and the corresponding adjusted cognitive scores were averaged across repetitions for each observation. Predictive performance was quantified using weighted Pearson correlations, with equal total weight assigned to each diagnostic group. Statistical significance was assessed using 10,000 restricted residual permutations. Residuals of the original cognitive assessment scores were obtained from reduced models with fixed effects for strata defined by diagnosis, acquisition site and assessment availability. Residual vectors were jointly permuted within these strata and added back to the fitted values. The modeling procedure was repeated for each permutation, and empirical *P* values were calculated as described above, with FDR correction across the two models within each structure and morphometric measure.

### Common cognitive pattern

Within each training fold of the common vertex-wise model, a spatial pattern was derived using the Haufe transformation described above, with covariance and variance estimated using disease-balanced weights. These patterns were averaged across training folds and repetitions to obtain the common cognitive pattern. Spatial correspondence between the common cognitive pattern and the lifespan growth and disease axes was assessed using the spatial correlation procedure described above. FDR correction was applied across all spatial comparisons involving the common cognitive pattern within each structure and morphometric measure.

### Cognitive modeling in independent cohorts

We used ADNI and TCP^63^ for external validation across neurodegenerative and psychiatric conditions, respectively. In ADNI, participants labeled ‘MCI’ or ‘probable AD’ were pooled to examine cognition across a continuum of cognitive impairment. The TCP sample included participants with current or past diagnoses of mood, anxiety, psychotic or other psychiatric disorders, and most participants had more than one psychiatric diagnosis. Cognitive outcomes were MoCA and MMSE scores in ADNI and matrix reasoning and digit symbol matching scores in TCP. Participants with available scores for the relevant cognitive assessments were included. Vertex-wise normative *z* maps for the independent patient samples were obtained using the harmonization and normative modeling procedures described above. To derive independent cognition-related spatial patterns and provide a benchmark for model transfer, separate ridge regression models were fitted for each cognitive assessment using either these maps or the corresponding axis expression scores as predictors. Models were evaluated using 20 repetitions of five-fold cross-validation, with folds balanced by acquisition site and regularization parameters selected using inner five-fold cross-validation. Feature and target standardization parameters were estimated within the training partitions, and held-out predictions were transformed back to the original assessment scale. Predictive performance was quantified using Pearson’s correlation. Cognitive scores were permuted within acquisition sites in each cohort. Empirical *P* values were calculated using the permutation procedure described above, with FDR correction across cognitive assessments within each structure and morphometric measure and model. Cognition-related spatial patterns were derived from the locally trained vertex-wise models using the Haufe transformation and compared with the common cognitive pattern from the original cohort using spatial correlations.

### External validation of the common cognitive models

To assess the generalizability of cognitive information across cohorts and assessments, the full vertex-wise and two-axis models were fitted to the entire pooled cognitive sample. Patients in the independent cohorts contributed neither to the derivation of the lifespan growth and disease axes nor to the fitting of the common models. The resulting imaging coefficients and feature standardization parameters were fixed and applied to the corresponding imaging features in the independent cohorts, without additional covariate adjustment or model refitting. The resulting imaging-derived scores were correlated with observed cognitive scores in each external assessment. Statistical significance was assessed using two-sided Pearson correlation tests, with FDR correction across assessment–model combinations within each structure and morphometric measure.

For all cognitive prediction and transfer analyses in this section, 95% confidence intervals were estimated using 5,000 observation-level bootstrap resamples, with resampling stratified by diagnosis in the original cohort. Paired bootstrap resampling was used for comparisons between models.

### Associations with neurobiological reference maps

To achieve neurobiological contextualization of the lifespan growth and disease axes, we assembled 30 reference maps including neurotransmitter systems, bioenergetics and other molecular markers. Of these, 24 maps were obtained from neuromaps^64^, including 19 neurotransmitter receptor and transporter maps^65^, glucose metabolism, synaptic vesicle glycoprotein 2A (SV2A), translocator protein (TSPO), cyclooxygenase-1 (COX-1) and histone deacetylase (HDAC). Six additional maps were obtained from Mosharov and colleagues^46^. They represented the activities of mitochondrial complexes I, II and IV (CI, CII and CIV), mitochondrial density (MitoD), tissue respiratory capacity (TRC) and mitochondrial respiratory capacity (MRC). Hippocampal and dentate gyrus surfaces were reconstructed using HippUnfold on the corresponding Montreal Neurological Institute (MNI) templates. Each map was projected separately onto each hemisphere’s midthickness surface in the corresponding MNI space using ribbon-constrained volume-to-surface mapping in Connectome Workbench, with the inner and outer surfaces defining the sampling boundaries. Mapped values were averaged across homologous vertices for spatial correlation analyses. Spatial correlations between the reference maps and the two axes were assessed as described above, with FDR correction across map–axis comparisons within each structure and morphometric measure.

### Sensitivity analyses

#### Normative model calibration

Calibration of the normative models was evaluated using out-of-sample *z* scores from five-fold and split-half cross-validation. Five-fold cross-validation was performed for both the full-sample and population-restricted normative models as described above. For split-half cross-validation, the healthy reference data were divided into two halves, each used alternately for model fitting and validation, with harmonization parameters estimated from the fitting half. Calibration was assessed at each vertex using the mean and standard deviation of *z* scores and the proportion of scores falling within ±1.96, both overall and across age groups.

### Robustness of the lifespan growth and disease axes

To assess the influence of head size, we refitted the normative volume models with estimated total intracranial volume (eTIV) as an additional covariate and re-derived both axes. For split-half analyses, each diagnostic group was also divided into two halves. Both axes were derived separately using each split-half normative model, with the corresponding patient half contrasted against matched healthy controls from the healthy half not used for model fitting. Given previously reported population differences in brain morphometry^66^, we repeated harmonization, normative modeling and axis derivation in a population-restricted sample comprising only Chinese participants from cohorts recruited in China. To account for differences in age coverage and diagnostic composition, we additionally derived both axes from the full-sample data using the same age range and set of diagnoses as in the population-restricted analysis. The resulting axes were compared pairwise across the three analyses. Across these analyses, we assessed normative model calibration, the stability of each axis and the spatial correspondence between the two axes.

### Influence of normative prediction error

To assess whether the spatial correspondence between the lifespan growth and disease axes could be driven by regional differences in normative prediction error, we regressed out vertex-wise normative residual variability, quantified by the mean cross-validation RMSE, from both axes and correlated the resulting residual maps.

### Robustness of the disease axis

To assess the influence of matched-control subtraction, we re-derived the disease axis directly from mean patient *z* maps and constructed the corresponding healthy-control null distributions. To assess the influence of individual diagnostic groups, we performed leave-one-diagnosis-out analyses, re-deriving the disease axis after excluding each diagnosis in turn. To assess the influence of unequal sample sizes across diagnostic groups, we performed 10,000 iterations of balanced subsampling. In each iteration, 100 patient scans were randomly selected without replacement from each diagnostic group, and the disease axis was re-derived using the original matched-control reference maps. The resulting disease axes were spatially correlated with the original disease axis.

## Data availability

This study used data from the Chinese Brain Health Imaging Consortium (CHART) and from publicly available resources. Individual-level MRI and clinical data from CHART cannot be made publicly available or redistributed by the authors. Access to these data is governed by the institutional approvals, participant consent and data-use agreements under which they were collected.

The other datasets are available from their original repositories, subject to the access procedures of each resource: the Southwest University Adult Lifespan Dataset (http://fcon_1000.projects.nitrc.org/indi/retro/sald.html), the Chinese Human Connectome Project (https://doi.org/10.11922/sciencedb.01374), the Autism Brain Imaging Data Exchange I and II (https://fcon_1000.projects.nitrc.org/indi/abide/), ADHD-200 (https://fcon_1000.projects.nitrc.org/indi/adhd200/), the SRPBS Multi-disorder MRI Dataset (unrestricted; https://bicr-resource.atr.jp/srpbsopen/), the Information eXtraction from Images dataset (https://brain-development.org/ixi-dataset/), the Alzheimer’s Disease Neuroimaging Initiative (https://adni.loni.usc.edu/) and OpenNeuro (https://openneuro.org/) under accession numbers ds000030, ds000228, ds001894, ds002790, ds003346, ds003592, ds003604, ds003643, ds003826, ds004146, ds004199, ds004469, ds004611, ds004856, ds005123, ds005237 (the Transdiagnostic Connectome Project), ds005270, ds005896, ds005901, ds005917, ds006169, ds006239, ds006303, ds006577, ds006926 and ds006948.

The neurobiological reference maps were obtained from neuromaps (https://github.com/netneurolab/neuromaps) and NeuroVault (https://neurovault.org/collections/16418). The vertex-wise lifespan charts for the hippocampus and dentate gyrus are provided as an interactive HTML file (Supplementary Data 1), in which the fitted trajectory at each vertex can be viewed for all five morphometric measures.

Source data are provided with this paper.

## Code availability

The analysis code will be made publicly available upon publication. Software used in this study includes HippUnfold v2.0.0 (https://github.com/khanlab/hippunfold), FreeSurfer v7.4.1 (https://surfer.nmr.mgh.harvard.edu/), Connectome Workbench v2.1.0 (https://www.humanconnectome.org/software/connectome-workbench), Python v3.9 and v3.11 (https://www.python.org/) with the packages neuroHarmonize v2.4.5 (https://github.com/rpomponio/neuroHarmonize), eigenstrapping v0.1 (https://github.com/SNG-Newy/eigenstrapping), HippoMaps v0.1.17 (https://github.com/MICA-MNI/hippomaps) and scikit-learn v1.6.1 (https://scikit-learn.org/), and R v4.5.2 (https://www.r-project.org/) with the package mfp v1.5.5.1 (https://CRAN.R-project.org/package=mfp).

## Acknowledgements

The study was supported by the National Natural Science Foundation of China (grant numbers: 82471952 and 82371928). It was also supported by the National Natural Science Foundation of China (grant number: 82572171) and the National Key R&D Program of China (grant number: 2025YFC3609700). We thank all participants and their families, and the investigators, clinicians, radiographers and research staff at the centers participating in CHART. We are grateful to the investigators and funders of the Southwest University Adult Lifespan Dataset, the Chinese Human Connectome Project, ABIDE I and II, the ADHD-200 Consortium, the SRPBS consortium, the IXI dataset, ADNI, the Transdiagnostic Connectome Project and the OpenNeuro datasets listed in the Data availability statement for sharing their data.

ABIDE I was supported by the National Institute of Mental Health (NIMH; K23MH087770 to A. Di Martino and R03MH096321 to M. P. Milham), the Leon Levy Foundation, and gifts from Joseph P. Healey and the Stavros Niarchos Foundation to the Child Mind Institute. ABIDE II was supported by the NIMH (5R21MH107045), the Nathan S. Kline Institute of Psychiatric Research, and gifts from Joseph P. Healey, Phyllis Green and Randolph Cowen to the Child Mind Institute.

SRPBS data were obtained from the DecNef Project Brain Data Repository (https://bicr-resource.atr.jp/srpbsopen/), gathered by a consortium as part of the Japanese Strategic Research Program for the Promotion of Brain Science (SRPBS) supported by the Japanese Advanced Research and Development Programs for Medical Innovation (AMED).

Data used in preparation of this article were obtained from the Alzheimer’s Disease Neuroimaging Initiative (ADNI) database (adni.loni.usc.edu). As such, the investigators within the ADNI contributed to the design and implementation of ADNI and/or provided data but did not participate in the analysis or writing of this report. A complete listing of ADNI investigators can be found at: http://adni.loni.usc.edu/wp-content/uploads/how_to_apply/ADNI_Acknowledgement_List.pdf. Data collection and sharing for the Alzheimer’s Disease Neuroimaging Initiative (ADNI) is funded by the National Institute on Aging (National Institutes of Health Grant U19AG024904). The grantee organization is the Northern California Institute for Research and Education. In the past, ADNI has also received funding from the National Institute of Biomedical Imaging and Bioengineering, the Canadian Institutes of Health Research, and private sector contributions through the Foundation for the National Institutes of Health (FNIH) including generous contributions from the following: AbbVie, Alzheimer’s Association; Alzheimer’s Drug Discovery Foundation; Araclon Biotech; BioClinica, Inc.; Biogen; Bristol-Myers Squibb Company; CereSpir, Inc.; Cogstate; Eisai Inc.; Elan Pharmaceuticals, Inc.; Eli Lilly and Company; EuroImmun; F. Hoffmann-La Roche Ltd and its affiliated company Genentech, Inc.; Fujirebio; GE Healthcare; IXICO Ltd.; Janssen Alzheimer Immunotherapy Research & Development, LLC.; Johnson & Johnson Pharmaceutical Research & Development LLC.; Lumosity; Lundbeck; Merck & Co., Inc.; Meso Scale Diagnostics, LLC.; NeuroRx Research; Neurotrack Technologies; Novartis Pharmaceuticals Corporation; Pfizer Inc.; Piramal Imaging; Servier; Takeda Pharmaceutical Company; and Transition Therapeutics.

## Author contributions

F.M., J.Z. and Y.Y. conceptualized the study. F.M. analyzed the data and developed the visualizations. J.D. developed HippUnfold and provided methodological guidance. J.Z., Z.Z., J.D., X.-N.Z., B.C.B., Y.L. and Y.Y. provided guidance on data analysis, visualization and interpretation of the results. J.Z., Z.Z., X.-N.Z., Y.L. and Y.Y. contributed data. F.M. wrote the manuscript, and J.Z., J.D., B.C.B., Y.L. and Y.Y. contributed to its revision. B.C.B., Y.L. and Y.Y. supervised the project. All authors reviewed and approved the final manuscript.

## Chinese Brain Health Imaging Consortium (CHART) collaborators

Zhanjun Zhang, Yaojing Chen, Panjie Yan, Mengjie Rong, Liping Ai, Xinxiang Zhao, Feng Ao, Yalin Bai, Zheqi Gao, Yutong Bai, Jianguo Zhang, Haihua Bao, Ya Guo, Qing Cai, Chu-Chung Huang, Jiancang Cao, Lianping Zhao, Feiyan Chen, Hongjian He, Feng Chen, Fei Wang, Kun Chen, Haiyan Wu, Zaixu Cui, Yang Li, Hui Dai, Demao Deng, Yuhui Du, Guoguang Fan, Ying Fu, Lubin Gou, Junqiang Lei, Chunjie Guo, Xuemei Han, Yang Hou, Basheng Hu, Yuankui Wu, Jianping Hu, Peiyu Huang, Hui-Jie Li, Jianrui Li, Zhiqiang Zhang, Junlin Li, SongTao Yin, Kexuan Li, Zhenyu Shu, Shaowu Li, Lanxi Meng, Wenling Li, Li Zhu, Xinyu Li, Cheng Xu, Yao Li, Jie Luo, Yongmei Li, Yunfei Li, Xiaohu Zhao, Peipeng Liang, Haiyan Liao, Qin Shen, Ching-Po Lin, Jun Liu, Jungang Liu, Weiqi Liu, Ying Liu, Jun Qiu, Shanshan Lu, Feiyun Wu, Su Lui, Hailin Ma, Ning Mao, Linghui Meng, Jian Zhao, Yinfeng Qian, Juwei Shao, Decai Tian, Yilong Wang, Jun Xu, Yiheng Tu, Jinhui Wang, Junkai Wang, Wen Wang, Xiaochun Wang, Feifei Zhang, Yong Wang, Zheng Wang, Jinyuan Weng, Ying Wu, Xiaona Xia, Xiangshui Meng, Jiaheng Xu, Tong Zhang, Rui Xu, Ruimeng Yang, Xi Yin, Yulong Yin, Xin Zhao, Rongjun Yu, Zhen Yuan, Hailian Zhang, Yaqin Zhang, Zhihua Zhang, Xia Zhe, Fuqing Zhou, Kuncheng Li, Xujun Duan.

## Extended Data

**Extended Data Fig. 1.**
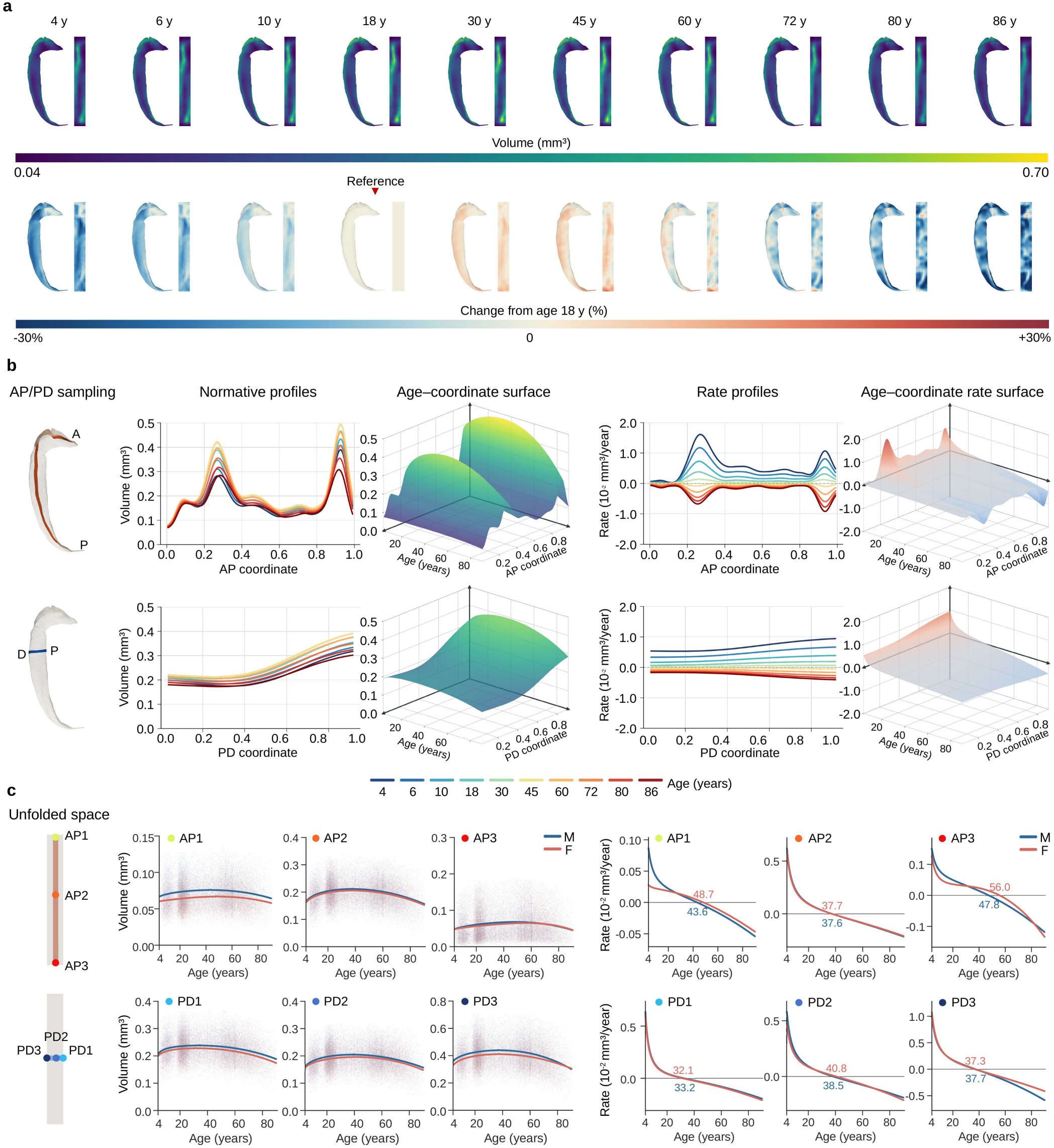
Vertex-wise normative charts reveal spatially heterogeneous lifespan trajectories of dentate gyrus volume. **a,** Vertex-wise fitted volume at ten selected ages on folded and unfolded surfaces (top) and percentage differences relative to the fitted volume at age 18 at each vertex (bottom). **b,** Age-specific profiles and age–coordinate surfaces of fitted volume and annual rates of change along anterior–posterior (AP; top) and proximal–distal (PD; bottom) sampling paths, at mean normalized PD and AP coordinates of 0.42 and 0.49, respectively. Line colors indicate age. **c,** Sex-specific fitted volume trajectories (left) and annual rates of change (right) at six vertices, with locations indicated in unfolded space. Faint points represent individual scans. Labels beside the rate curves give the age (years) at peak fitted volume for each sex. Blue and red denote males and females, respectively, in **c**. M, male; F, female.

**Extended Data Fig. 2.**
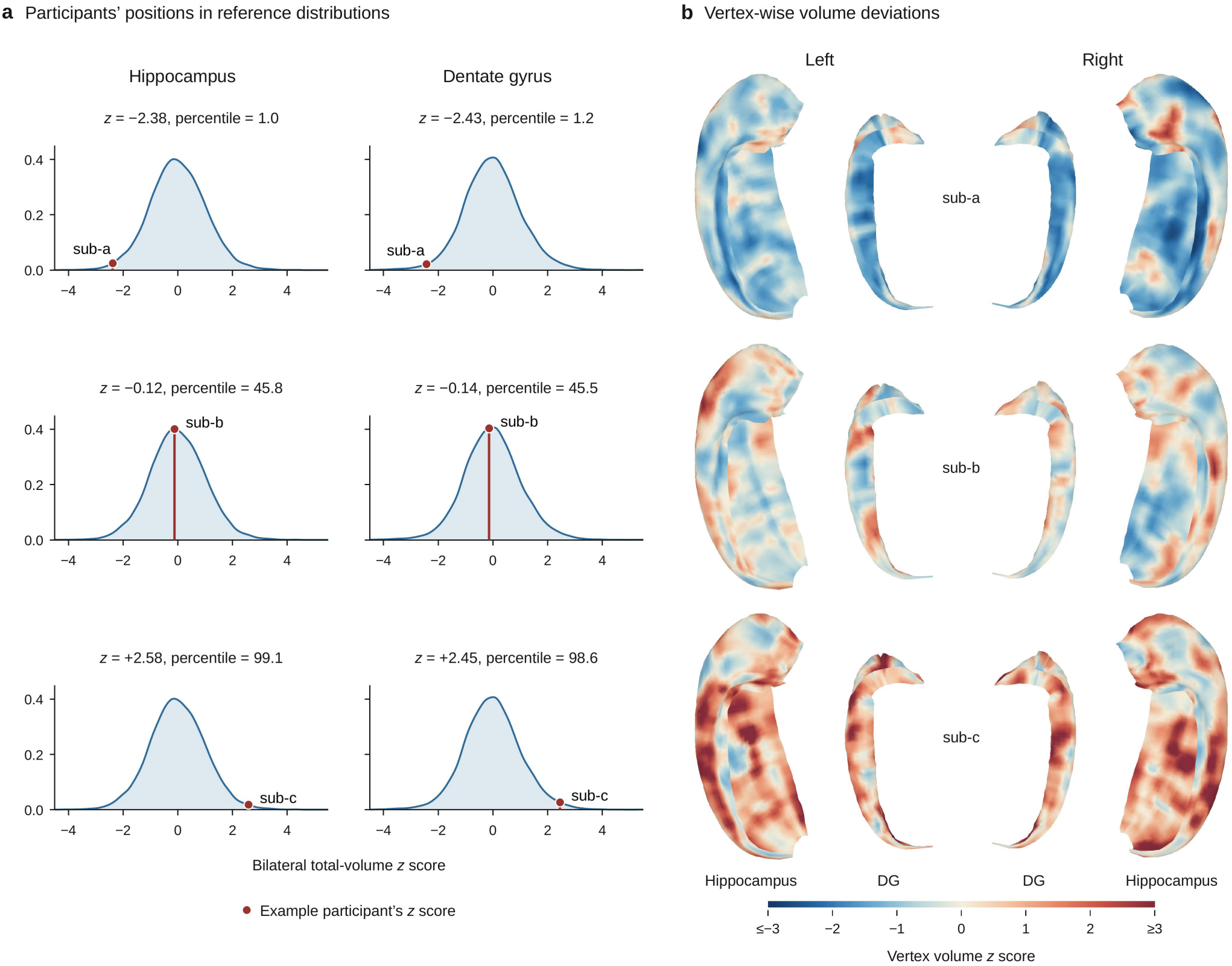
Individual-level hippocampal and dentate gyrus volume deviations. **a,** Bilateral total-volume *z* scores for the hippocampus and dentate gyrus (DG) in three example participants (sub-a, sub-b and sub-c). Blue curves show the corresponding healthy reference distributions, and red points and lines mark each participant’s *z* score. The *z* scores and reference percentiles are shown above each curve. **b,** Vertex-wise volume *z* scores for the same participants, displayed on left and right hippocampal and DG template surfaces at a common spatial scale. Blue and red indicate volumes below and above model predictions, respectively.

**Extended Data Fig. 3.**
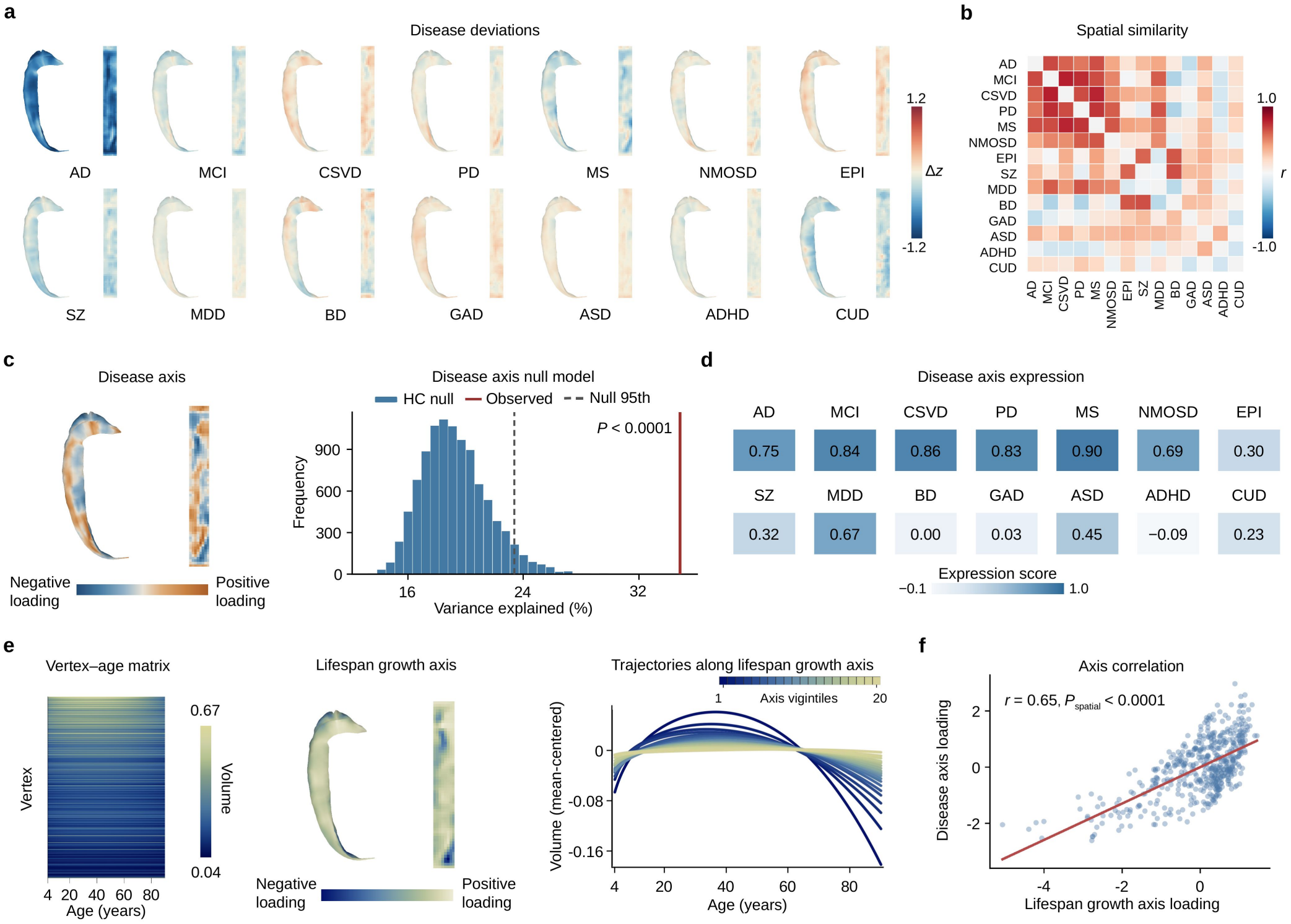
A common dentate gyrus disease axis aligns with the lifespan growth axis. **a,** Disorder-specific dentate gyrus volume deviation maps (Δ*z*) on folded and unfolded surfaces. Δ*z* denotes mean patient *z* scores minus mean *z* scores in matched healthy controls. **b,** Pairwise spatial correlations (Pearson’s *r*) between the 14 deviation maps. **c,** The leading spatial component of the normalized deviation maps defines the disease axis (left). The histogram shows the null distribution of variance explained after replacing patient groups with matched healthy controls (10,000 resamples; right). Red solid and gray dashed lines mark the observed value (34.9%; empirical *P* < 0.0001) and the null 95th percentile (23.4%), respectively. **d,** Expression scores for the disease axis are shown for each diagnostic group. **e,** Vertex-wise fitted dentate gyrus volume from ages 4–90 years (left), the lifespan growth axis derived from sex-specific normative trajectories (middle) and mean-centered volume trajectories averaged within 20 approximately equal-sized groups of vertices ranked by their loadings on this axis (right). **f,** Spatial correlation between the lifespan growth and disease axes. Each point represents one vertex, with the loadings on each axis standardized across vertices; the red line shows the linear fit. The *P*_spatial_ value was obtained using eigenstrapping. AD, Alzheimer’s disease; MCI, mild cognitive impairment; CSVD, cerebral small vessel disease; PD, Parkinson’s disease; MS, multiple sclerosis; NMOSD, neuromyelitis optica spectrum disorder (aquaporin-4 antibody-positive); EPI, epilepsy; SZ, schizophrenia; MDD, major depressive disorder; BD, bipolar disorder; GAD, generalized anxiety disorder; ASD, autism spectrum disorder; ADHD, attention-deficit/hyperactivity disorder; CUD, cocaine use disorder; HC, healthy controls.

**Extended Data Fig. 4.**
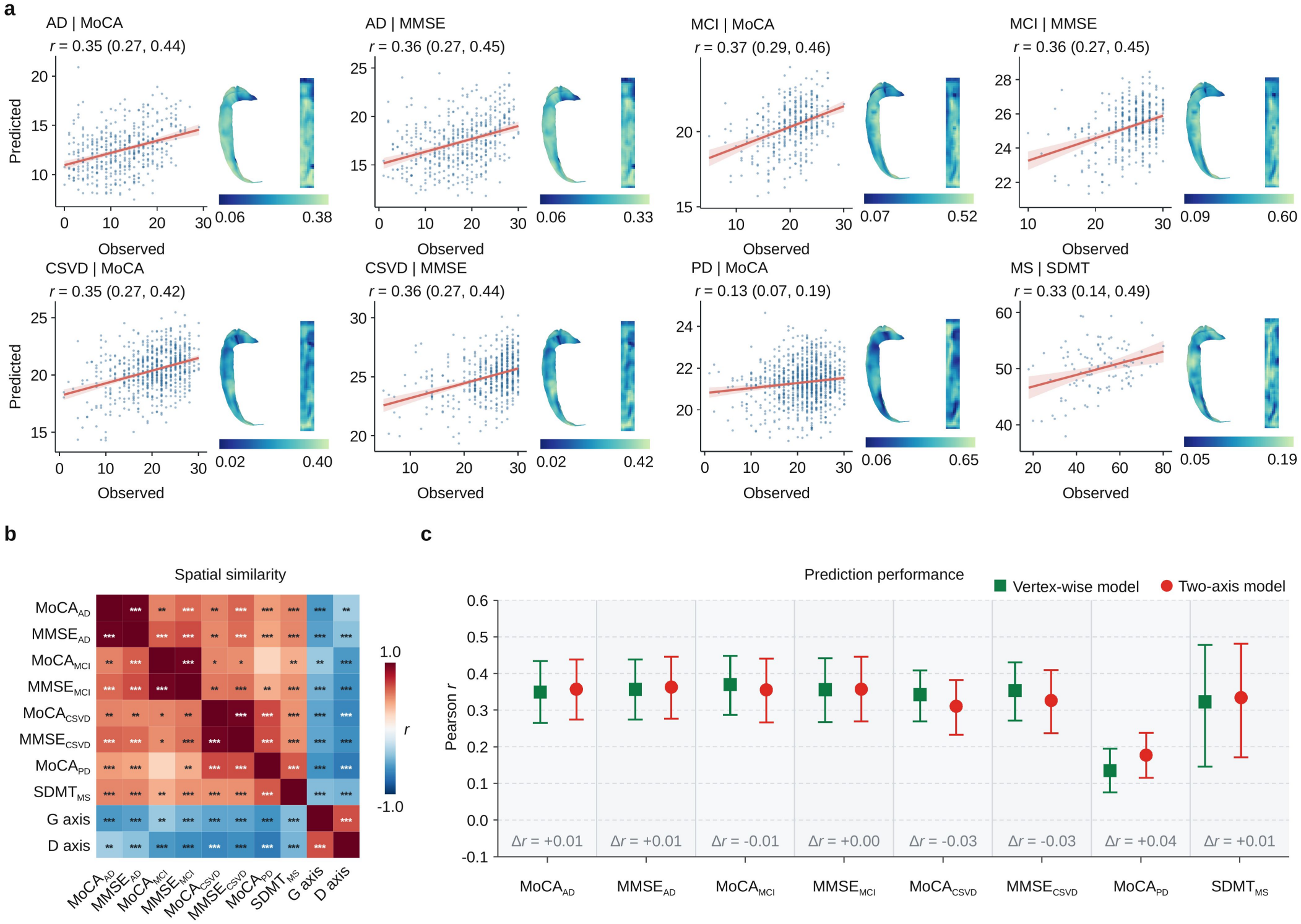
Dentate gyrus volume deviations predict cognitive performance across disorders. **a,** Observed and out-of-fold predicted cognitive scores from ridge regression models fitted separately for eight diagnosis–assessment combinations using vertex-wise dentate gyrus volume deviations. Each point represents one scan. Red lines show linear fits, with shading indicating 95% confidence intervals (CIs) for the fitted mean. Labels give Pearson’s *r* and its 95% CI. Folded and unfolded surfaces show the corresponding cognition-related Haufe patterns. **b,** Spatial correlations among the eight Haufe patterns, the lifespan growth axis (G axis) and the disease axis (D axis). Asterisks indicate spatial *P* values from eigenstrapping tests after Benjamini–Hochberg false discovery rate correction: \**P* < 0.05, \*\**P* < 0.01 and \*\*\**P* < 0.001. **c,** Prediction performance of vertex-wise models (green squares) and two-axis models using one expression score per axis (red circles). Δ*r* denotes the two-axis correlation minus the vertex-wise correlation. Intervals for *r* in **a** and error bars in **c** indicate 95% CIs estimated from 5,000 bootstrap resamples. AD, Alzheimer’s disease; MCI, mild cognitive impairment; CSVD, cerebral small vessel disease; PD, Parkinson’s disease; MS, multiple sclerosis; MoCA, Montreal Cognitive Assessment; MMSE, Mini-Mental State Examination; SDMT, Symbol Digit Modalities Test.

**Extended Data Fig. 5.**
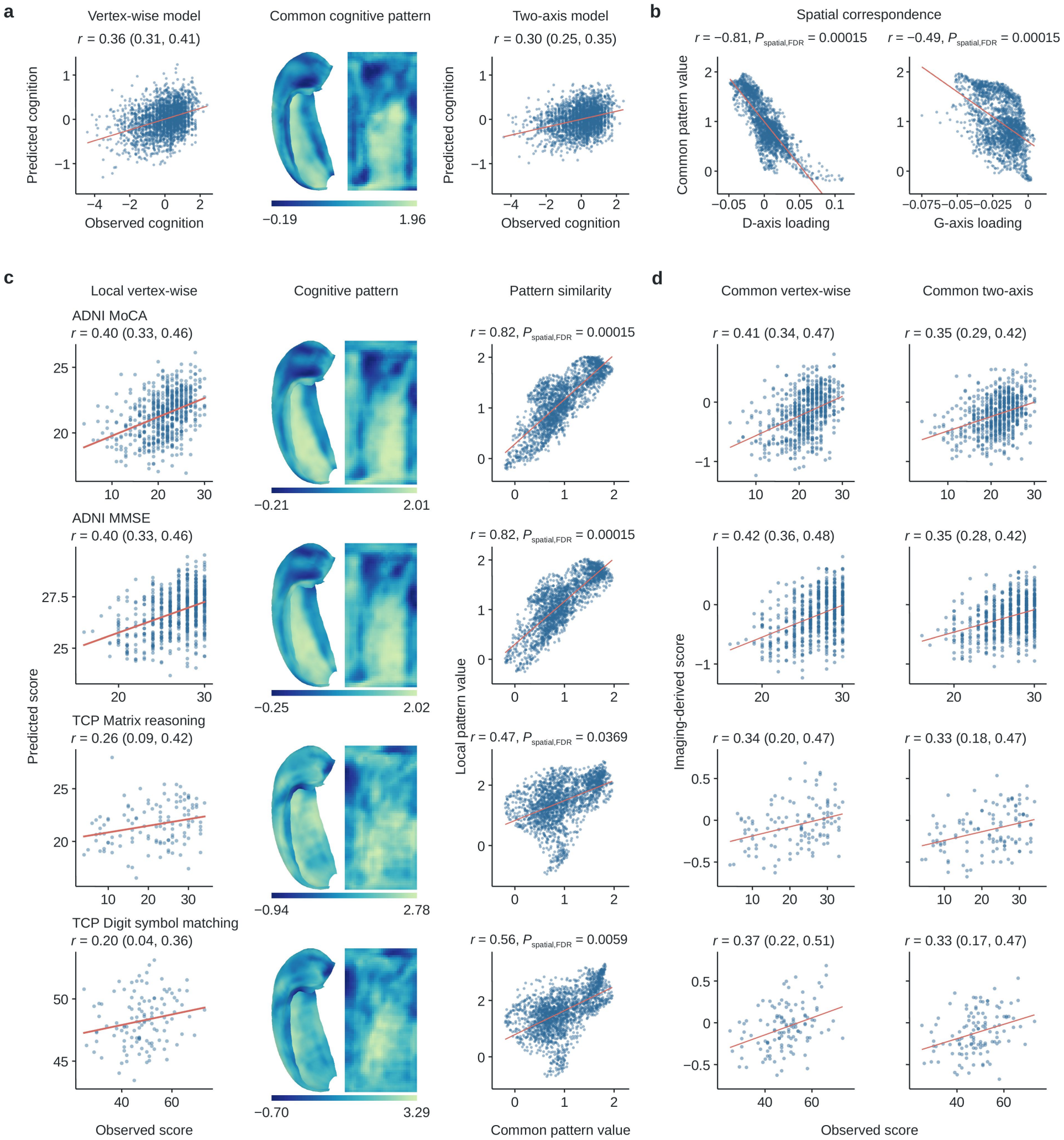
Common hippocampal models of cognition generalize across cohorts and assessments. **a,** Observed and out-of-fold predicted common cognitive scores from models fitted jointly across five diagnostic groups. Models used vertex-wise hippocampal volume deviations (left) or individual expression scores for the lifespan growth and disease axes (right). Folded and unfolded surfaces show the common cognitive pattern derived from the vertex-wise model (middle). **b,** Spatial correlations of the common cognitive pattern with the disease axis (D axis, left) and the lifespan growth axis (G axis, right). **c,** Vertex-wise models trained separately for MoCA and MMSE in ADNI, and for matrix reasoning and digit symbol matching in TCP. Columns show observed and out-of-fold predicted scores (left), corresponding cognition-related patterns (middle) and their spatial correlations with the common cognitive pattern (right). **d,** External prediction of cognitive performance in ADNI and TCP using the original common vertex-wise (left) and two-axis (right) models without retraining. Red lines show linear fits. Values in parentheses indicate 95% confidence intervals estimated from 5,000 bootstrap resamples. Spatial *P* values in **b** and **c** were obtained using eigenstrapping tests with Benjamini–Hochberg false discovery rate (FDR) correction. MoCA, Montreal Cognitive Assessment; MMSE, Mini-Mental State Examination; ADNI, Alzheimer’s Disease Neuroimaging Initiative; TCP, Transdiagnostic Connectome Project.

**Extended Data Fig. 6.**
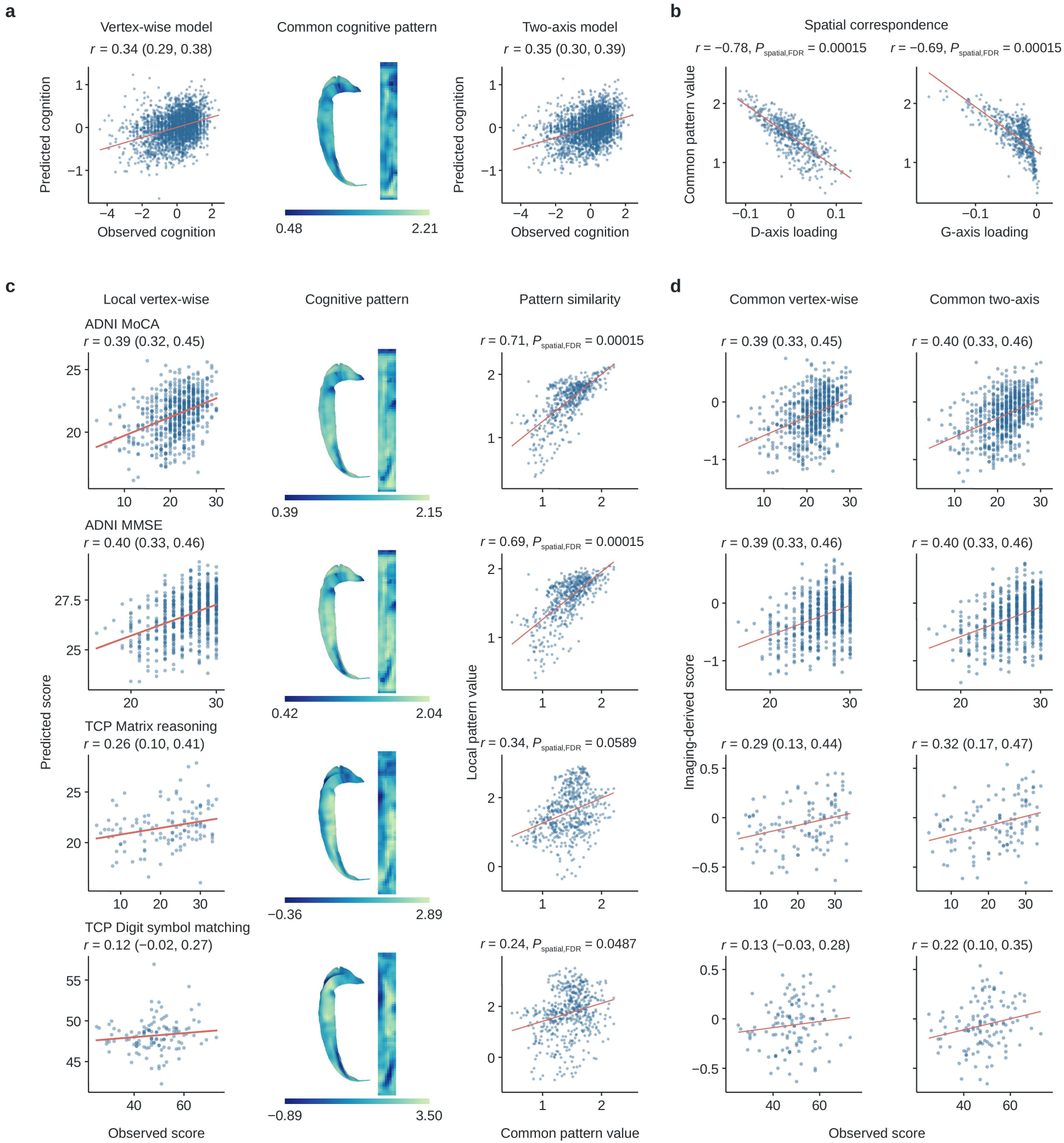
Common dentate gyrus models of cognition generalize across cohorts and assessments. **a,** Observed and out-of-fold predicted common cognitive scores from models fitted jointly across five diagnostic groups. Models used vertex-wise dentate gyrus volume deviations (left) or individual expression scores for the lifespan growth and disease axes (right). Folded and unfolded surfaces show the common cognitive pattern derived from the vertex-wise model (middle). **b,** Spatial correlations of the common cognitive pattern with the disease axis (D axis, left) and the lifespan growth axis (G axis, right). **c,** Vertex-wise models trained separately for MoCA and MMSE in ADNI, and for matrix reasoning and digit symbol matching in TCP. Columns show observed and out-of-fold predicted scores (left), corresponding cognition-related patterns (middle) and their spatial correlations with the common cognitive pattern (right). **d,** External prediction of cognitive performance in ADNI and TCP using the original common vertex-wise (left) and two-axis (right) models without retraining. Red lines show linear fits. Values in parentheses indicate 95% confidence intervals estimated from 5,000 bootstrap resamples. Spatial *P* values in **b** and **c** were obtained using eigenstrapping tests with Benjamini–Hochberg false discovery rate (FDR) correction. MoCA, Montreal Cognitive Assessment; MMSE, Mini-Mental State Examination; ADNI, Alzheimer’s Disease Neuroimaging Initiative; TCP, Transdiagnostic Connectome Project.

**Extended Data Fig. 7.**
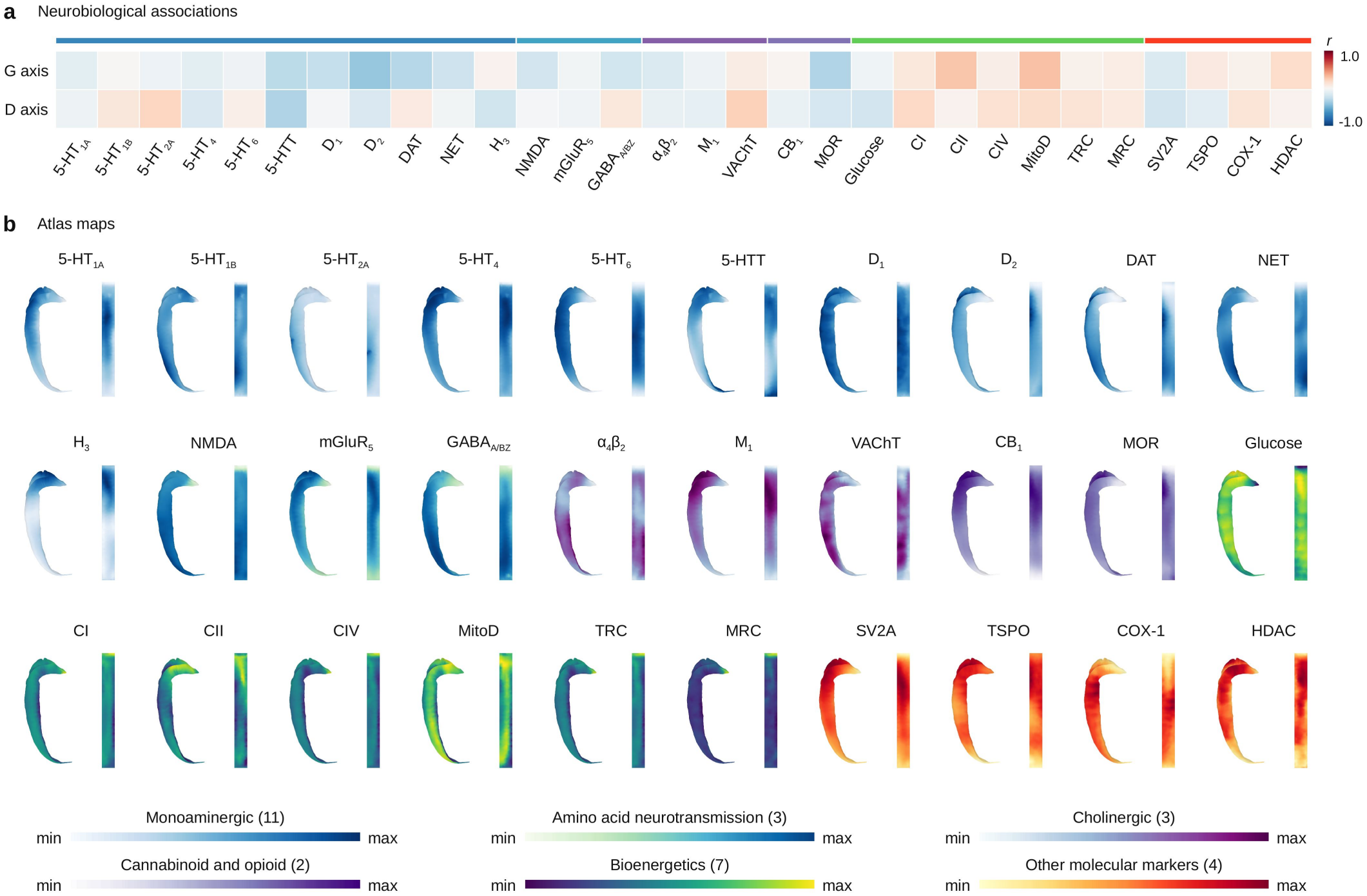
Neurobiological contextualization of the dentate gyrus lifespan growth and disease axes. **a,** Spatial correlations (Pearson’s *r*) of 30 neurobiological reference maps with the lifespan growth axis (G axis) and the disease axis (D axis) for dentate gyrus volume. Blue and red indicate negative and positive correlations, respectively. Colored bars indicate the map categories shown in **b**. No spatial *P* values from eigenstrapping tests were below 0.05 after Benjamini–Hochberg false discovery rate (FDR) correction. **b,** Reference maps shown on folded (left) and unfolded (right) dentate gyrus surfaces, in the same order as in **a**. Color scales span the minimum and maximum values of each map. 5-HT_1A_, 5-HT_1B_, 5-HT_2A_, 5-HT_4_ and 5-HT_6_, serotonin receptor subtypes 1A, 1B, 2A, 4 and 6, respectively; 5-HTT, serotonin transporter; D_1_ and D_2_, dopamine receptor subtypes 1 and 2, respectively; DAT, dopamine transporter; NET, norepinephrine transporter; H_3_, histamine H_3_ receptor; NMDA, N-methyl-D-aspartate receptor; mGluR_5_, metabotropic glutamate receptor 5; GABA_A/BZ_, benzodiazepine binding site of the γ-aminobutyric acid type A receptor; α_4_β_2_, α_4_β_2_ nicotinic acetylcholine receptor; M_1_, muscarinic acetylcholine receptor 1; VAChT, vesicular acetylcholine transporter; CB_1_, cannabinoid receptor type 1; MOR, μ-opioid receptor; CI, CII and CIV, activities of mitochondrial complexes I, II and IV, respectively; MitoD, mitochondrial density; TRC, tissue respiratory capacity; MRC, mitochondrial respiratory capacity; SV2A, synaptic vesicle glycoprotein 2A; TSPO, translocator protein; COX-1, cyclooxygenase-1; HDAC, histone deacetylase.

## References

1. Lisman, J. et al. Viewpoints: how the hippocampus contributes to memory, navigation and cognition. Nat. Neurosci. 20, 1434–1447 (2017).

2. Small, S. A., Schobel, S. A., Buxton, R. B., Witter, M. P. & Barnes, C. A. A pathophysiological framework of hippocampal dysfunction in ageing and disease. Nat. Rev. Neurosci. 12, 585–601 (2011).

3. Thompson, P. M. et al. ENIGMA and global neuroscience: a decade of large-scale studies of the brain in health and disease across more than 40 countries. Transl. Psychiatry 10, 100 (2020).

4. Bartsch, T. & Wulff, P. The hippocampus in aging and disease: from plasticity to vulnerability. Neuroscience 309, 1–16 (2015).

5. Whelan, C. D. et al. Structural brain abnormalities in the common epilepsies assessed in a worldwide ENIGMA study. Brain 141, 391–408 (2018).

6. Sen, A., Jette, N., Husain, M. & Sander, J. W. Epilepsy in older people. Lancet 395, 735–748 (2020).

7. van Erp, T. G. M. et al. Subcortical brain volume abnormalities in 2028 individuals with schizophrenia and 2540 healthy controls via the ENIGMA consortium. Mol. Psychiatry 21, 547–553 (2016).

8. Rocca, M. A. et al. The hippocampus in multiple sclerosis. Lancet Neurol. 17, 918–926 (2018).

9. Frisoni, G. B., Fox, N. C., Jack, C. R. Jr, Scheltens, P. & Thompson, P. M. The clinical use of structural MRI in Alzheimer disease. Nat. Rev. Neurol. 6, 67–77 (2010).

10. Crossley, N. A. et al. The hubs of the human connectome are generally implicated in the anatomy of brain disorders. Brain 137, 2382–2395 (2014).

11. Cauda, F. et al. The alteration landscape of the cerebral cortex. NeuroImage 184, 359– 371 (2019).

12. Hettwer, M. D. et al. Coordinated cortical thickness alterations across six neurodevelopmental and psychiatric disorders. Nat. Commun. 13, 6851 (2022).

13. 13. Writing Committee for the Attention-Deficit/Hyperactivity Disorder; Autism Spectrum Disorder; Bipolar Disorder; Major Depressive Disorder; Obsessive-Compulsive Disorder; and Schizophrenia ENIGMA Working Groups. Virtual histology of cortical thickness and shared neurobiology in 6 psychiatric disorders. JAMA Psychiatry **78**, 47– 63 (2021).

14. Hansen, J. Y. et al. Local molecular and global connectomic contributions to cross-disorder cortical abnormalities. Nat. Commun. 13, 4682 (2022).

15. Du, X. et al. Mapping hippocampal subfield heterogeneity across neurological disorders by normative modeling. Nat. Commun. 17, 12298 (2026).

16. Coupé, P., Catheline, G., Lanuza, E. & Manjón, J. V. Towards a unified analysis of brain maturation and aging across the entire lifespan: a MRI analysis. Hum. Brain Mapp. 38, 5501–5518 (2017).

17. Nobis, L. et al. Hippocampal volume across age: nomograms derived from over 19,700 people in UK Biobank. NeuroImage Clin. 23, 101904 (2019).

18. Marquand, A. F., Rezek, I., Buitelaar, J. & Beckmann, C. F. Understanding heterogeneity in clinical cohorts using normative models: beyond case-control studies. Biol. Psychiatry 80, 552–561 (2016).

19. Bethlehem, R. A. I. et al. Brain charts for the human lifespan. Nature 604, 525–533 (2022).

20. Dima, D. et al. Subcortical volumes across the lifespan: data from 18,605 healthy individuals aged 3–90 years. Hum. Brain Mapp. 43, 452–469 (2022).

21. Yang, Y. et al. Lamellar normative modelling of the hippocampus across the human lifespan. Preprint at 10.64898/2026.05.02.722431 (2026).

22. Vos de Wael, R., et al. Anatomical and microstructural determinants of hippocampal subfield functional connectome embedding. Proc. Natl Acad. Sci. USA 115, 10154– 10159 (2018).

23. Vogel, J. W. et al. A molecular gradient along the longitudinal axis of the human hippocampus informs large-scale behavioral systems. Nat. Commun. 11, 960 (2020).

24. 24. Ngo, A. et al. HippoGenes: a robust workflow for subregional transcriptomic profiling of the human hippocampus. Preprint at 10.64898/2026.08.04.742581 (2026).

25. DeKraker, J., Ferko, K. M., Lau, J. C., Köhler, S. & Khan, A. R. Unfolding the hippocampus: an intrinsic coordinate system for subfield segmentations and quantitative mapping. NeuroImage 167, 408–418 (2018).

26. DeKraker, J. et al. Automated hippocampal unfolding for morphometry and subfield segmentation with HippUnfold. eLife 11, e77945 (2022).

27. DeKraker, J. et al. HippoMaps: multiscale cartography of human hippocampal organization. Nat. Methods 22, 2211–2222 (2025).

28. Strange, B. A., Witter, M. P., Lein, E. S. & Moser, E. I. Functional organization of the hippocampal longitudinal axis. Nat. Rev. Neurosci. 15, 655–669 (2014).

29. Haufe, S. et al. On the interpretation of weight vectors of linear models in multivariate neuroimaging. NeuroImage 87, 96–110 (2014).

30. Daugherty, A. M., Bender, A. R., Raz, N. & Ofen, N. Age differences in hippocampal subfield volumes from childhood to late adulthood. Hippocampus 26, 220–228 (2016).

31. Goodkind, M. et al. Identification of a common neurobiological substrate for mental illness. JAMA Psychiatry 72, 305–315 (2015).

32. Brosch, K. et al. Reduced hippocampal gray matter volume is a common feature of patients with major depression, bipolar disorder, and schizophrenia spectrum disorders. Mol. Psychiatry 27, 4234–4243 (2022).

33. Heine, J. et al. Transdiagnostic hippocampal damage patterns in neuroimmunological disorders. NeuroImage Clin. 28, 102515 (2020).

34. Winkler, A. M. et al. Joint analysis of cortical area and thickness as a replacement for the analysis of the volume of the cerebral cortex. Cereb. Cortex 28, 738–749 (2018).

35. Genon, S., Bernhardt, B. C., La Joie, R., Amunts, K. & Eickhoff, S. B. The many dimensions of human hippocampal organization and (dys)function. Trends Neurosci. 44, 977–989 (2021).

36. Wang, X. & Michaelis, E. K. Selective neuronal vulnerability to oxidative stress in the brain. Front. Aging Neurosci. 2, 12 (2010).

37. Bartsch, T. et al. Selective neuronal vulnerability of human hippocampal CA1 neurons: lesion evolution, temporal course, and pattern of hippocampal damage in diffusion-weighted MR imaging. J. Cereb. Blood Flow Metab. 35, 1836–1845 (2015).

38. Douaud, G., et al. A common brain network links development, aging, and vulnerability to disease. Proc. Natl Acad. Sci. USA 111, 17648–17653 (2014).

39. Cao, Z. et al. Cortical profiles of numerous psychiatric disorders and normal development share a common pattern. Mol. Psychiatry 28, 698–709 (2023).

40. García-San-Martín, N. et al. Reduced brain structural similarity is associated with maturation, neurobiological features, and clinical status in schizophrenia. Nat. Commun. 16, 8745 (2025).

41. Gordon, B. A., Blazey, T., Benzinger, T. L. S. & Head, D. Effects of aging and Alzheimer’s disease along the longitudinal axis of the hippocampus. J. Alzheimers Dis. 37, 41–50 (2013).

42. Fjell, A. M. et al. What is normal in normal aging? Effects of aging, amyloid and Alzheimer’s disease on the cerebral cortex and the hippocampus. Prog. Neurobiol. 117, 20–40 (2014).

43. Kaufmann, T. et al. Common brain disorders are associated with heritable patterns of apparent aging of the brain. Nat. Neurosci. 22, 1617–1623 (2019).

44. Weintraub, D. et al. Alzheimer’s disease pattern of brain atrophy predicts cognitive decline in Parkinson’s disease. Brain 135, 170–180 (2012).

45. Woo, C.-W., Chang, L. J., Lindquist, M. A. & Wager, T. D. Building better biomarkers: brain models in translational neuroimaging. Nat. Neurosci. 20, 365–377 (2017).

46. Mosharov, E. V. et al. A human brain map of mitochondrial respiratory capacity and diversity. Nature 641, 749–758 (2025).

47. Kuzawa, C. W., et al. Metabolic costs and evolutionary implications of human brain development. Proc. Natl Acad. Sci. USA 111, 13010–13015 (2014).

48. Mattson, M. P. & Arumugam, T. V. Hallmarks of brain aging: adaptive and pathological modification by metabolic states. Cell Metab. 27, 1176–1199 (2018).

49. Nutma, E. et al. Translocator protein is a marker of activated microglia in rodent models but not human neurodegenerative diseases. Nat. Commun. 14, 5247 (2023).

50. Hickman, S., Izzy, S., Sen, P., Morsett, L. & El Khoury, J. Microglia in neurodegeneration. Nat. Neurosci. 21, 1359–1369 (2018).

51. Meyer, J. H. et al. Neuroinflammation in psychiatric disorders: PET imaging and promising new targets. Lancet Psychiatry 7, 1064–1074 (2020).

## Methods references

52. 52. DeKraker, J. et al. A surface-intrinsic framework for topology-preserving hippocampal alignment and precision morphometry. Preprint at 10.64898/2026.07.22.740127 (2026).

53. Johnson, W. E., Li, C. & Rabinovic, A. Adjusting batch effects in microarray expression data using empirical Bayes methods. Biostatistics 8, 118–127 (2007).

54. Pomponio, R. et al. Harmonization of large MRI datasets for the analysis of brain imaging patterns throughout the lifespan. NeuroImage 208, 116450 (2020).

55. Ge, R. et al. Normative modelling of brain morphometry across the lifespan with CentileBrain: algorithm benchmarking and model optimisation. *Lancet Digit*. Health 6, e211–e221 (2024).

56. Heinze, G., Ambler, G. & Benner, A. mfp: Multivariable Fractional Polynomials. R package. 10.32614/CRAN.package.mfp (2025).

57. Phipson, B. & Smyth, G. K. Permutation *P*-values should never be zero: calculating exact *P*-values when permutations are randomly drawn. Stat. Appl. Genet. Mol. Biol. 9, Article 39 (2010).

58. Koussis, N. C. et al. Generation of surrogate brain maps preserving spatial autocorrelation through random rotation of geometric eigenmodes. Imaging Neurosci. 3, IMAG.a.71 (2025).

59. Benjamini, Y. & Hochberg, Y. Controlling the false discovery rate: a practical and powerful approach to multiple testing. J. R. Stat. Soc. B 57, 289–300 (1995).

60. Scheinost, D. et al. Ten simple rules for predictive modeling of individual differences in neuroimaging. NeuroImage 193, 35–45 (2019).

61. Winkler, A. M., Ridgway, G. R., Webster, M. A., Smith, S. M. & Nichols, T. E. Permutation inference for the general linear model. NeuroImage 92, 381–397 (2014).

62. Adkinson, B. D. et al. Feature selection leads to divergent neurobiological interpretations of brain-based machine learning biomarkers. *Nat*. Hum. Behav. 10, 1356–1370 (2026).

63. Chopra, S. et al. The Transdiagnostic Connectome Project: an open dataset for studying brain-behavior relationships in psychiatry. Sci. Data 12, 923 (2025).

64. Markello, R. D. et al. neuromaps: structural and functional interpretation of brain maps. Nat. Methods 19, 1472–1479 (2022).

65. Hansen, J. Y. et al. Mapping neurotransmitter systems to the structural and functional organization of the human neocortex. Nat. Neurosci. 25, 1569–1581 (2022).

66. Sun, L. et al. Population-specific brain charts reveal differences between Chinese and predominantly white participants from Europe, North America and Oceania. Nat. Hum. Behav. 10.1038/s41562-026-02581-7 (2026).

