## Supplementary Information for "Shared hippocampal vulnerability across common brain disorders aligns with a lifespan growth axis"

#### Supplementary Figures

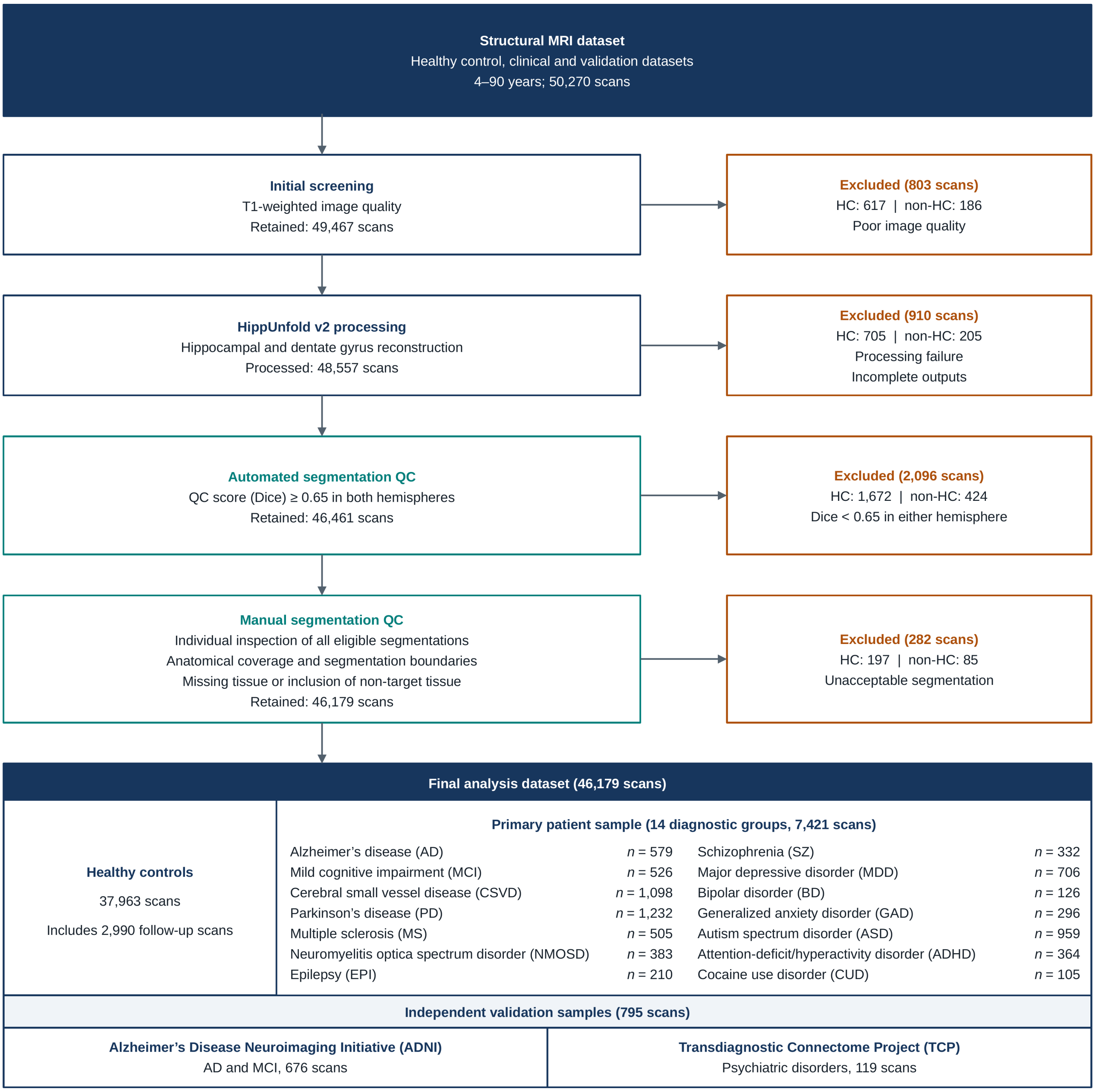


**Supplementary Fig. 1 | Sample selection and quality control of structural MRI scans.** Of 50,270 T1-weighted MRI scans from individuals aged 4–90 years, 46,179 passed quality control. Following initial image screening and assessment of HippUnfold v2 processing completeness, segmentations with a Dice coefficient of at least 0.65 in each hemisphere were visually inspected for anatomical coverage and segmentation boundaries. The final sample comprised 37,963 scans from healthy controls (including 2,990 follow-up scans), 7,421 scans from patients across 14 diagnostic groups and 795 scans from two independent validation cohorts (676 from the Alzheimer’s Disease Neuroimaging Initiative and 119 from the Transdiagnostic Connectome Project). MRI, magnetic resonance imaging; QC, quality control; HC, scans from healthy controls; non-HC, scans from patient and independent validation datasets.

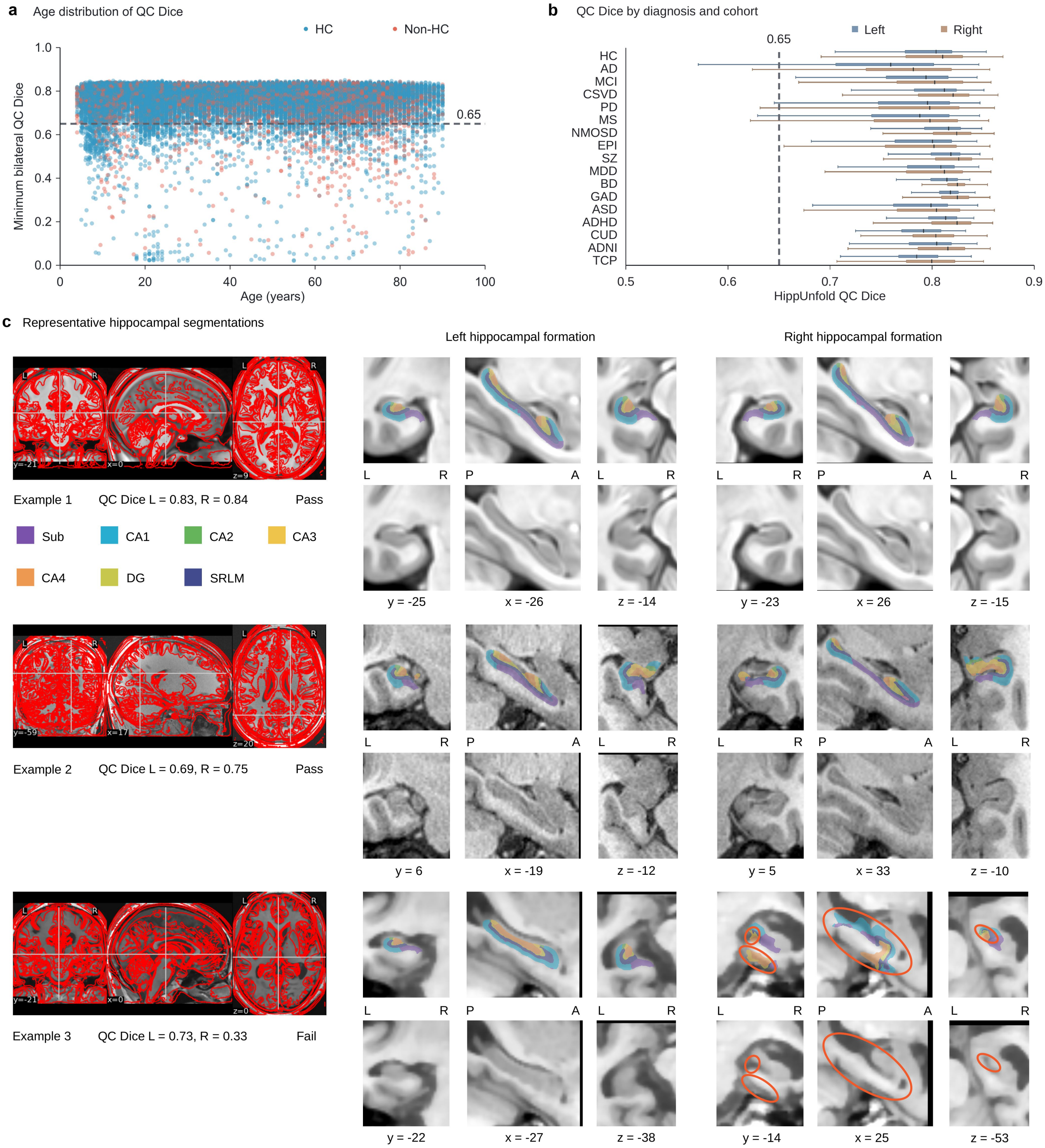

a Age distribution of QC Dice
HC
Non-HC
Minimum bilateral QC Dice
1.0
0.8
0.6
0.4
0.2
0.0
0.65
0 20 40 60 80 100
Age (years)
b QC Dice by diagnosis and cohort
Left
Right
0.65
HC
AD
MCI
CSVD
PD
MS
NMOSD
EPI
SZ
MDD
BD
GAD
ASD
ADHD
CUD
ADNI
TCP
0.5 0.6 0.7 0.8 0.9
HippUnfold QC Dice
c Representative hippocampal segmentations
Left hippocampal formation
Right hippocampal formation
L R
y=-21
x=0
L R
z=9
Example 1 QC Dice L = 0.83, R = 0.84 Pass
Sub
CA1
CA2
CA3
CA4
DG
SRLM
L R
P A
L R
L R
P A
L R
y = -25
x = -26
z = -14
y = -23
x = 26
z = -15
L R
y=-59
x=17
L R
z=20
Example 2 QC Dice L = 0.69, R = 0.75 Pass
L R
P A
L R
L R
P A
L R
y = 6
x = -19
z = -12
y = 5
x = 33
z = -10
L R
y=-21
x=0
L R
z=0
Example 3 QC Dice L = 0.73, R = 0.33 Fail
L R
P A
L R
L R
P A
L R
y = -22
x = -27
z = -38
y = -14
x = 25
z = -53

**Supplementary Fig. 2 | Quality control of hippocampal segmentation. a,** Minimum Dice coefficients across the two hemispheres plotted against age for healthy controls (blue) and non-HC cohorts (orange). Each point represents one scan. **b,** Distributions of left- and right-hemisphere Dice coefficients before segmentation QC, shown separately for healthy controls, the 14 diagnostic groups and the two independent validation cohorts. Boxes span the interquartile range (IQR), center lines indicate medians and whiskers extend to the most extreme observations within 1.5 × IQR of the box edges. Dashed lines in **a** and **b** indicate the QC threshold of 0.65. **c,** Representative T1-weighted images with and without hippocampal subfield segmentation overlays in coronal, sagittal and axial views. The top two examples passed QC in both hemispheres, whereas the bottom example failed QC. Orange ellipses highlight segmentation errors in the right hemisphere. QC, quality control; HC, healthy controls; non-HC, patient and independent validation cohorts; AD, Alzheimer’s disease; MCI, mild cognitive impairment; CSVD, cerebral small vessel disease; PD, Parkinson’s disease; MS, multiple sclerosis; NMOSD, neuromyelitis optica spectrum disorder (aquaporin-4 antibody-positive); EPI, epilepsy; SZ, schizophrenia; MDD, major depressive disorder; BD, bipolar disorder; GAD, generalized anxiety disorder; ASD, autism spectrum disorder; ADHD, attention-deficit/hyperactivity disorder; CUD, cocaine use disorder; ADNI, Alzheimer’s Disease Neuroimaging Initiative; TCP, Transdiagnostic Connectome Project; Sub, subiculum; CA1–CA4, cornu ammonis subfields 1–4; DG, dentate gyrus; SRLM, stratum radiatum, lacunosum and moleculare; L, left; R, right; A, anterior; P, posterior.

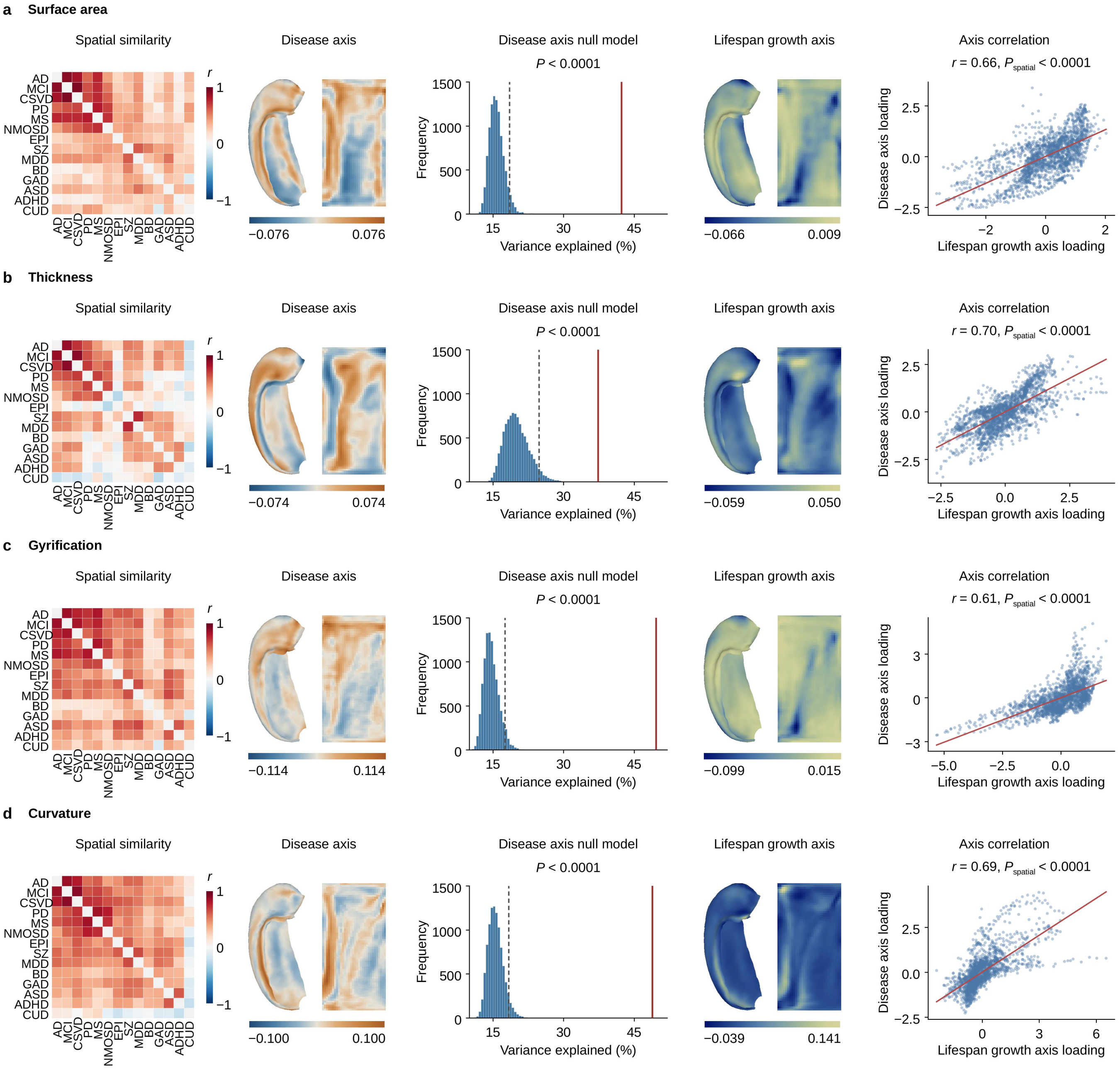


**Supplementary Fig. 3 | Disease and lifespan growth axes across four hippocampal morphometric measures. a–d,** Surface area (**a**), thickness (**b**), gyrification (**c**) and curvature (**d**). From left to right, each row shows pairwise spatial correlations (Pearson’s $r$) between the 14 disorder-specific deviation maps, the disease axis, the null distribution of variance explained, the lifespan growth axis and the spatial correlation between the two axes. Both axes are shown on folded and unfolded hippocampal surfaces. Histograms show null distributions obtained by replacing patient groups with matched healthy controls (10,000 resamples). Red solid and gray dashed lines mark the observed value and the null 95th percentile, respectively. Each point in the scatter plots represents one vertex, with the loadings on each axis standardized across vertices. Red lines show linear fits. $P_{spatial}$ values for the correlations between the two axes were obtained using eigenstrapping. AD, Alzheimer’s disease; MCI, mild cognitive impairment; CSVD, cerebral small vessel disease; PD, Parkinson’s disease; MS, multiple sclerosis; NMOSD, neuromyelitis optica spectrum disorder (aquaporin-4 antibody-positive); EPI, epilepsy; SZ, schizophrenia; MDD, major depressive disorder; BD, bipolar disorder; GAD, generalized anxiety disorder; ASD, autism spectrum disorder; ADHD, attention-deficit/hyperactivity disorder; CUD, cocaine use disorder.

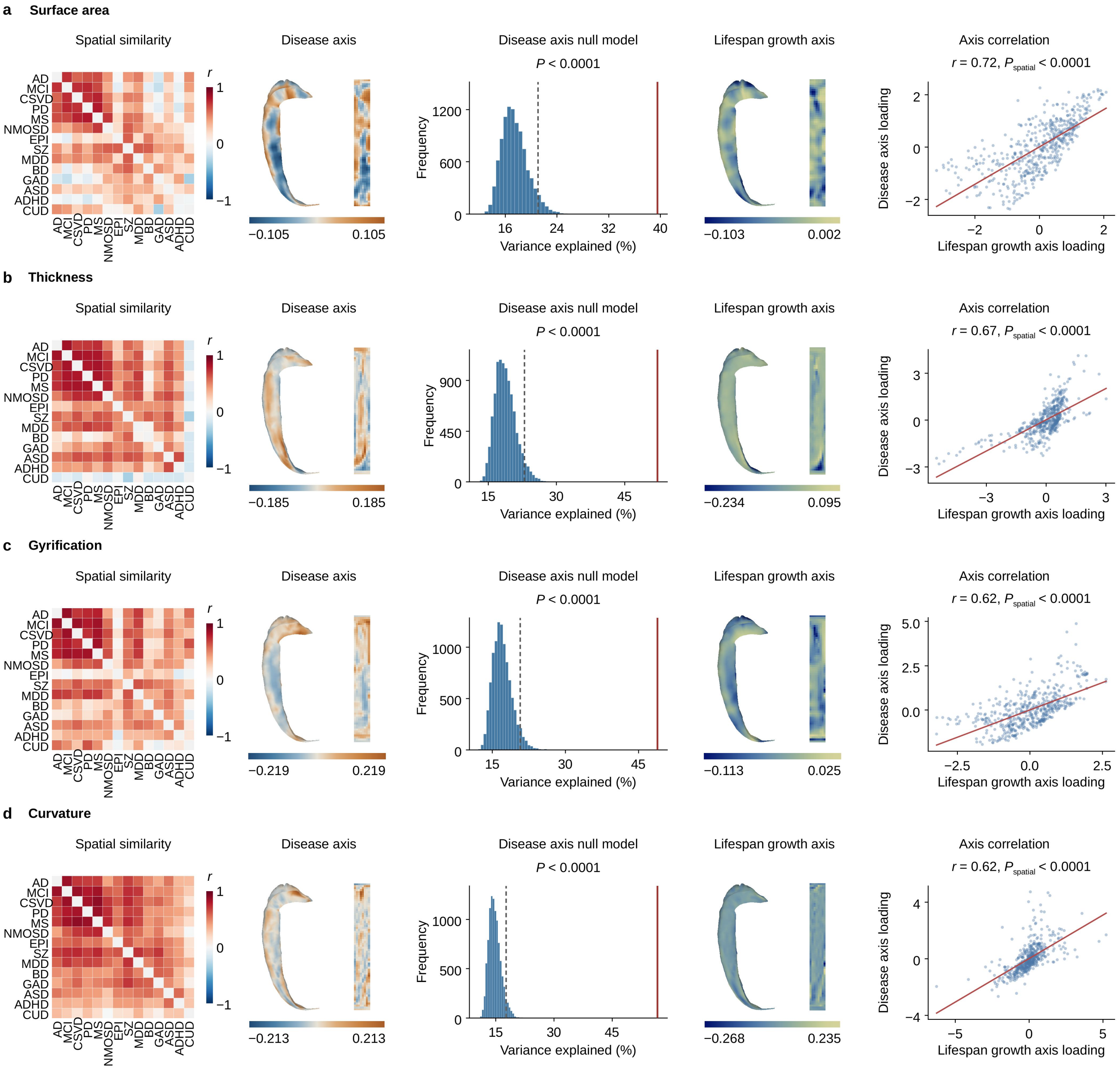



**Supplementary Fig. 4 | Disease and lifespan growth axes across four dentate gyrus morphometric measures. a–d,** Surface area (**a**), thickness (**b**), gyrification (**c**) and curvature (**d**). From left to right, each row shows pairwise spatial correlations (Pearson’s $r$) between the 14 disorder-specific deviation maps, the disease axis, the null distribution of variance explained, the lifespan growth axis and the spatial correlation between the two axes. Both axes are shown on folded and unfolded dentate gyrus surfaces. Histograms show null distributions obtained by replacing patient groups with matched healthy controls (10,000 resamples). Red solid and gray dashed lines mark the observed value and the null 95th percentile, respectively. Each point in the scatter plots represents one vertex, with the loadings on each axis standardized across vertices. Red lines show linear fits. $P_{spatial}$ values for the correlations between the two axes were obtained using eigenstrapping. AD, Alzheimer’s disease; MCI, mild cognitive impairment; CSVD, cerebral small vessel disease; PD, Parkinson’s disease; MS, multiple sclerosis; NMOSD, neuromyelitis optica spectrum disorder (aquaporin-4 antibody-positive); EPI, epilepsy; SZ, schizophrenia; MDD, major depressive disorder; BD, bipolar disorder; GAD, generalized anxiety disorder; ASD, autism spectrum disorder; ADHD, attention-deficit/hyperactivity disorder; CUD, cocaine use disorder.

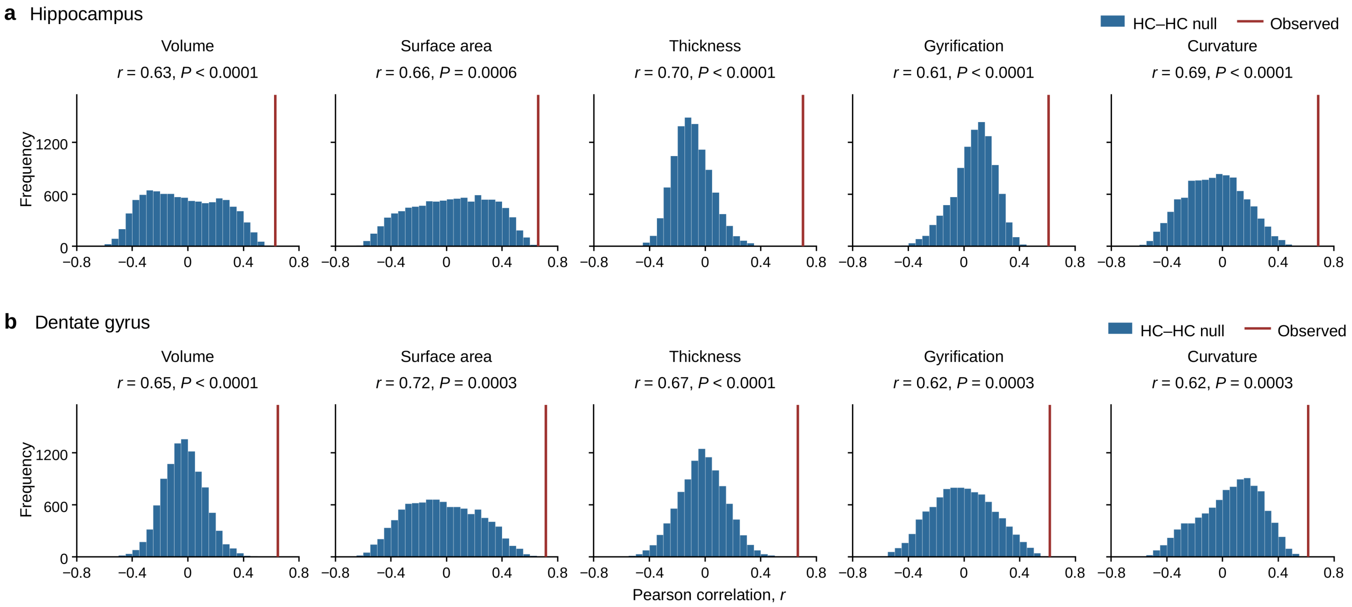


**Supplementary Fig. 5 | Healthy-control null model for the spatial correspondence between the lifespan growth and disease axes.** **a,b,** Histograms show null distributions of spatial correlations (Pearson’s $r$) between the lifespan growth axis and the leading spatial components derived from matched healthy-control contrasts (10,000 resamples) for five morphometric measures in the hippocampus (**a**) and dentate gyrus (**b**). Red lines mark the observed correlations between the lifespan growth and disease axes. $P$ values are two-sided empirical values. HC, healthy control.

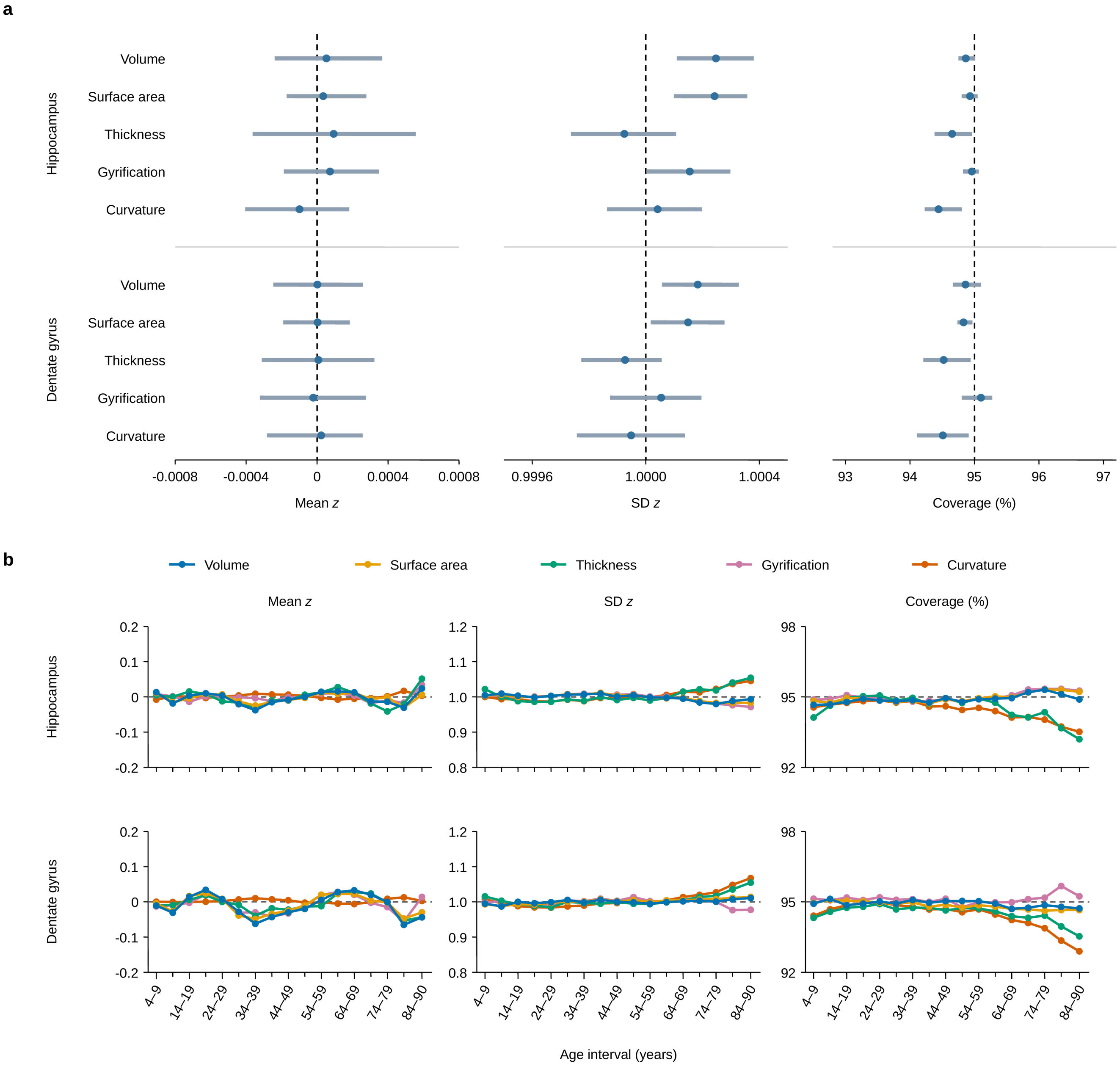


**Supplementary Fig. 6 | Calibration of hippocampal and dentate gyrus normative models using five-fold cross-validation. a,** Overall calibration of out-of-sample $z$ scores for five morphometric measures in the healthy reference sample aged 4–90 years. Calibration metrics include the mean and standard deviation of $z$ scores and coverage (the percentage of $z$ scores within ±1.96). Dots indicate medians and horizontal bars span the interquartile ranges across vertices. **b,** Age-stratified calibration of the same measures. Points and colored lines show median values across vertices for each age interval. Dashed lines in **a** and **b** indicate the reference values of 0, 1 and 95%, respectively. SD, standard deviation.

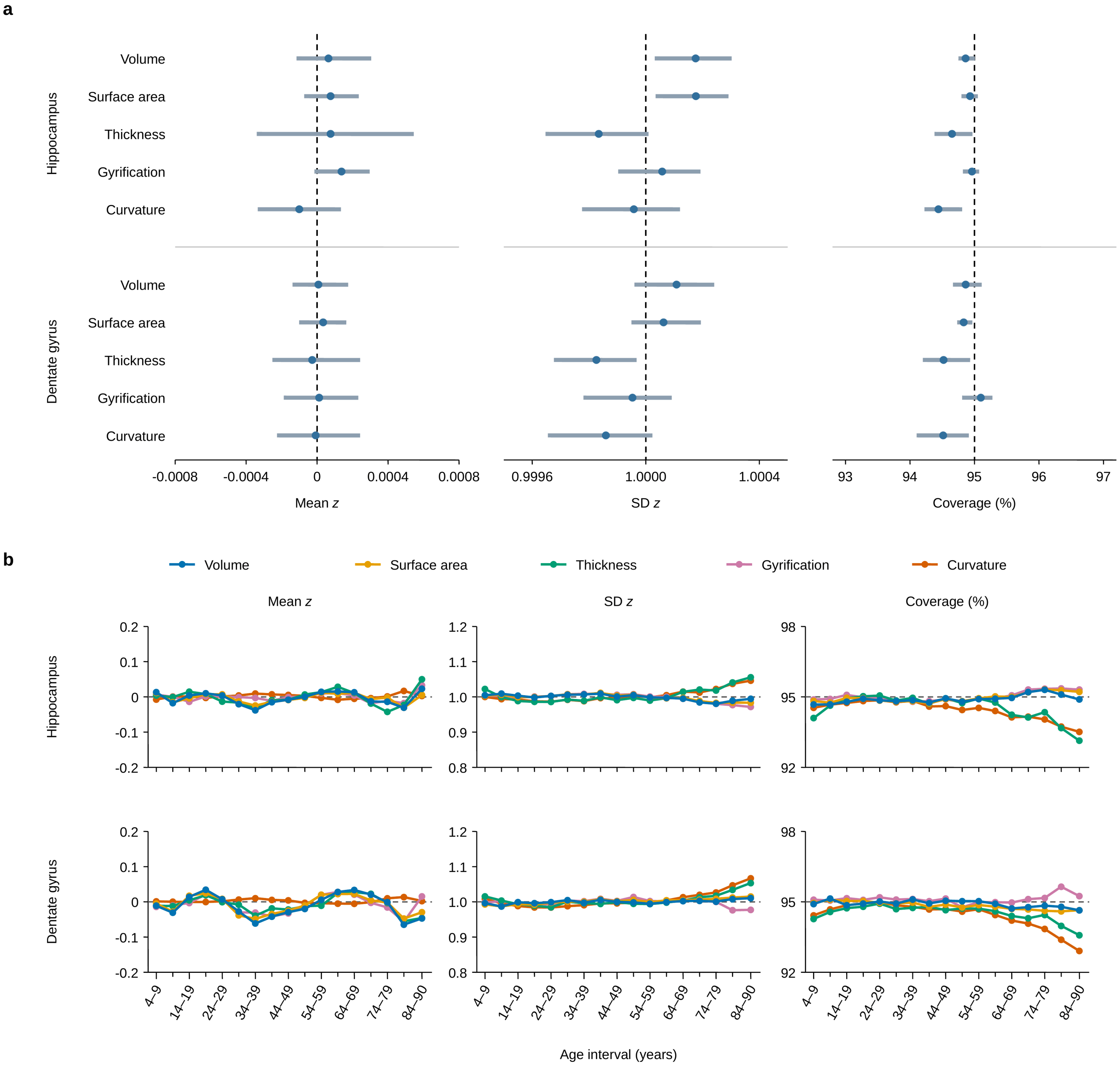


**Supplementary Fig. 7 | Calibration of hippocampal and dentate gyrus normative models using split-half cross-validation. a,** Overall calibration of out-of-sample $z$ scores for five morphometric measures in the healthy reference sample aged 4–90 years. Calibration metrics include the mean and standard deviation of $z$ scores and coverage (the percentage of $z$ scores within ±1.96). Dots indicate medians and horizontal bars span the interquartile ranges across vertices. **b,** Age-stratified calibration of the same measures. Points and colored lines show median values across vertices for each age interval. Dashed lines in **a** and **b** indicate the reference values of 0, 1 and 95%, respectively. SD, standard deviation.

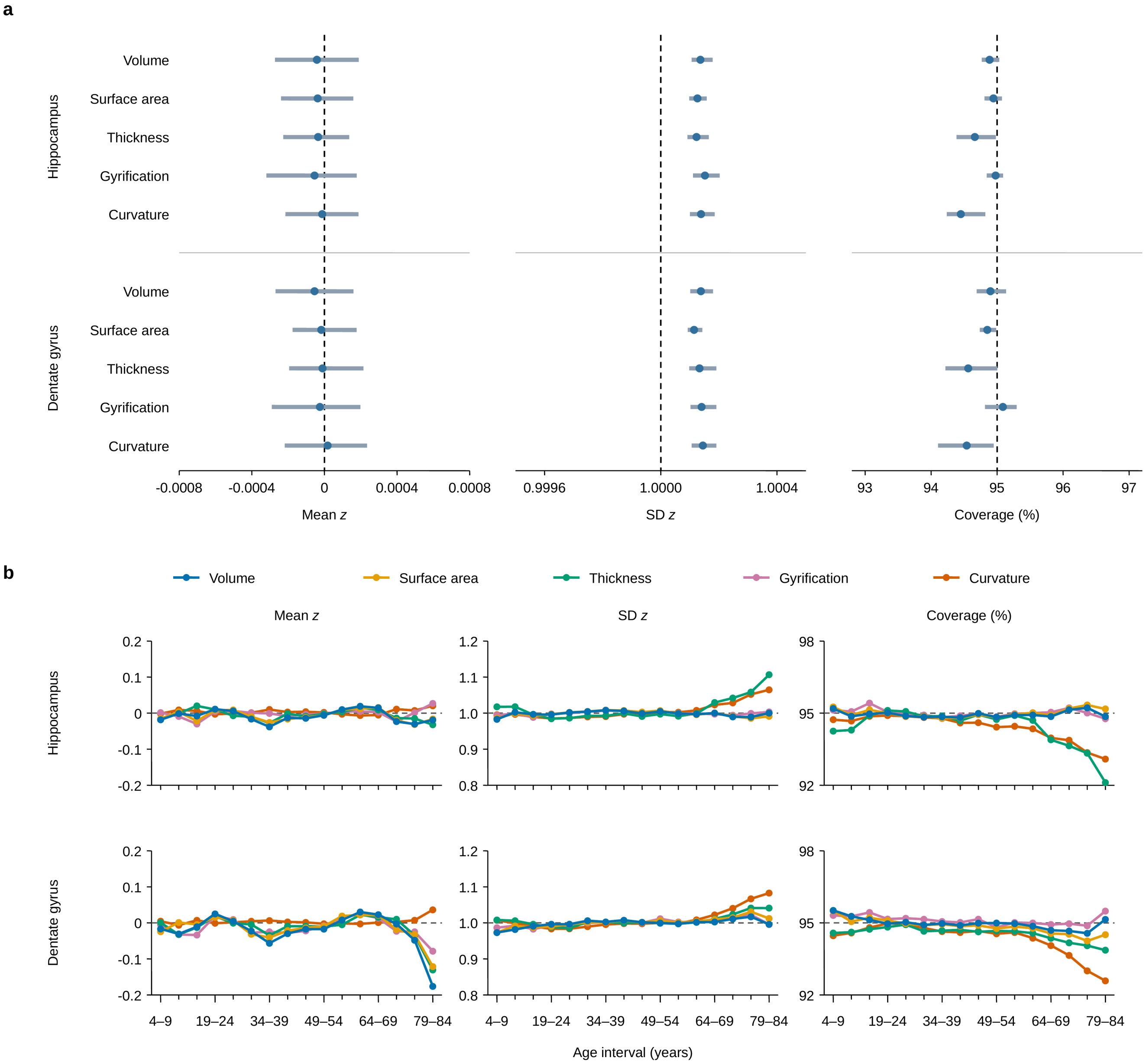



**Supplementary Fig. 8 | Calibration of hippocampal and dentate gyrus normative models in the population-restricted sample. a,** Overall calibration of out-of-sample $z$ scores for five morphometric measures using five-fold cross-validation in healthy Chinese participants aged 4–84 years. Calibration metrics include the mean and standard deviation of $z$ scores and coverage (the percentage of $z$ scores within ±1.96). Dots indicate medians and horizontal bars span the interquartile ranges across vertices. **b,** Age-stratified calibration of the same measures. Points and colored lines show median values across vertices for each age interval. Dashed lines in **a** and **b** indicate the reference values of 0, 1 and 95%, respectively. SD, standard deviation.

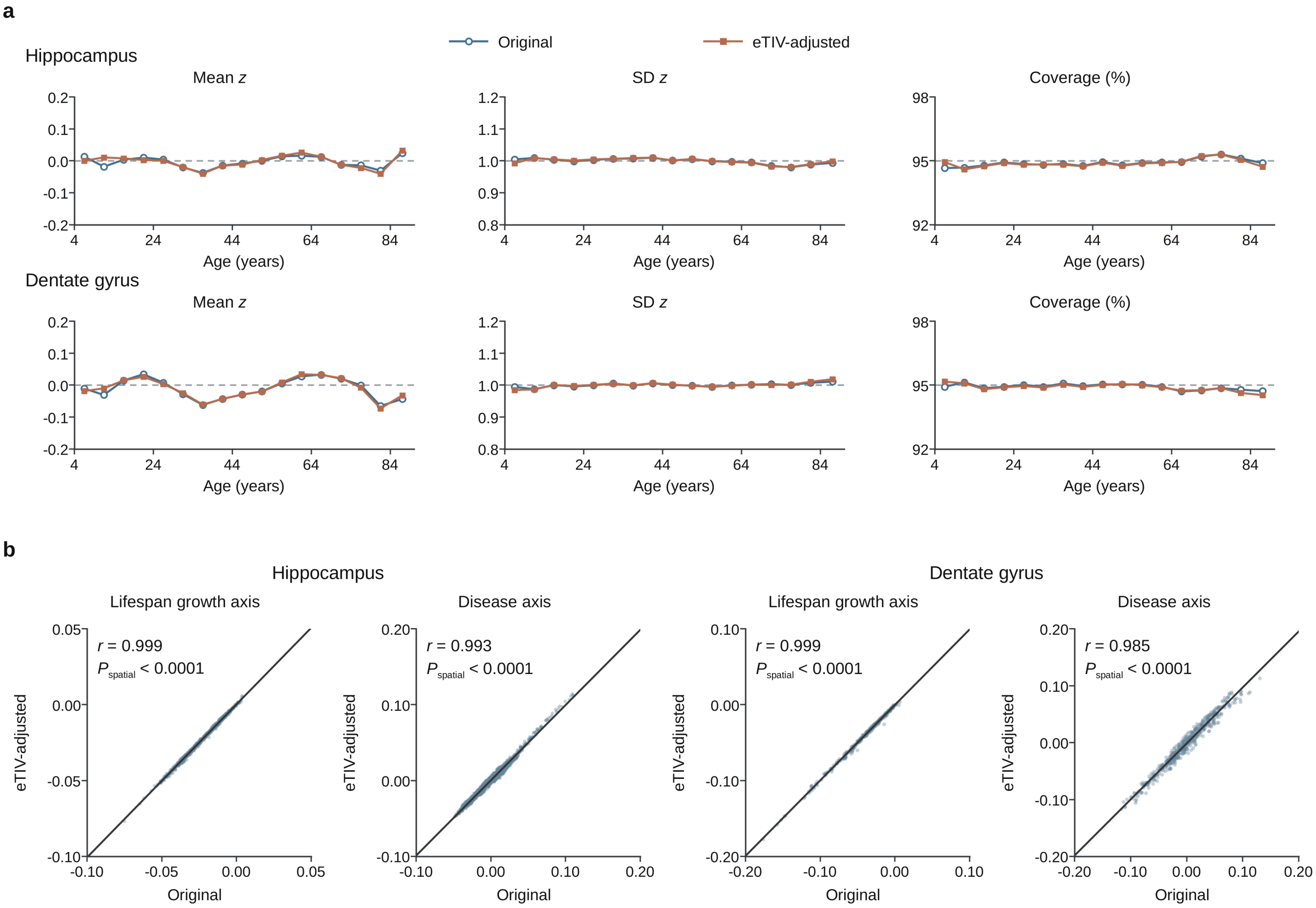



**Supplementary Fig. 9 | Effects of eTIV adjustment on normative model calibration and axis stability. a,** Age-stratified calibration of the original (blue circles) and eTIV-adjusted (orange squares) normative volume models for the hippocampus and dentate gyrus. Points and lines show median values across vertices for the mean and standard deviation of $z$ scores and coverage (the percentage of $z$ scores within ±1.96). Dashed lines indicate the reference values of 0, 1 and 95%, respectively. **b,** Spatial correlations (Pearson’s $r$) between the original and eTIV-adjusted estimates of the lifespan growth and disease axes for hippocampal and dentate gyrus volume. Each point represents one vertex; black lines show linear fits. Spatial $P$ values were obtained using eigenstrapping. eTIV, estimated total intracranial volume; SD, standard deviation.

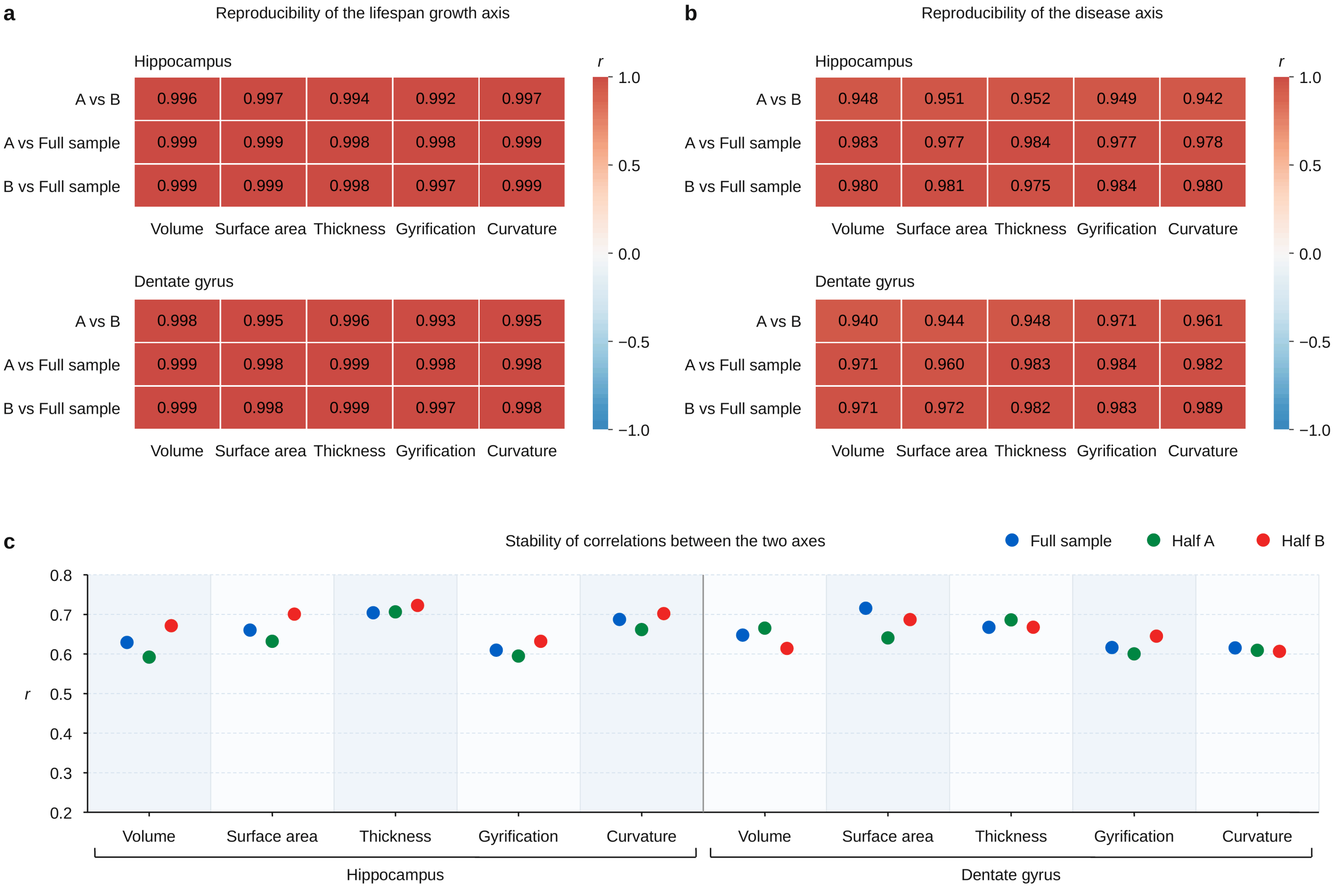


**Supplementary Fig. 10 | Reproducibility of the lifespan growth and disease axes in split-half analyses.** **a,b,** Pairwise spatial correlations (Pearson’s $r$) of the lifespan growth axis (**a**) and the disease axis (**b**) among half A, half B and the full sample for five morphometric measures in the hippocampus and dentate gyrus (all $P_{\text{spatial}} < 0.0001$). **c,** Spatial correlations between the two axes in the full sample (blue), half A (green) and half B (red).

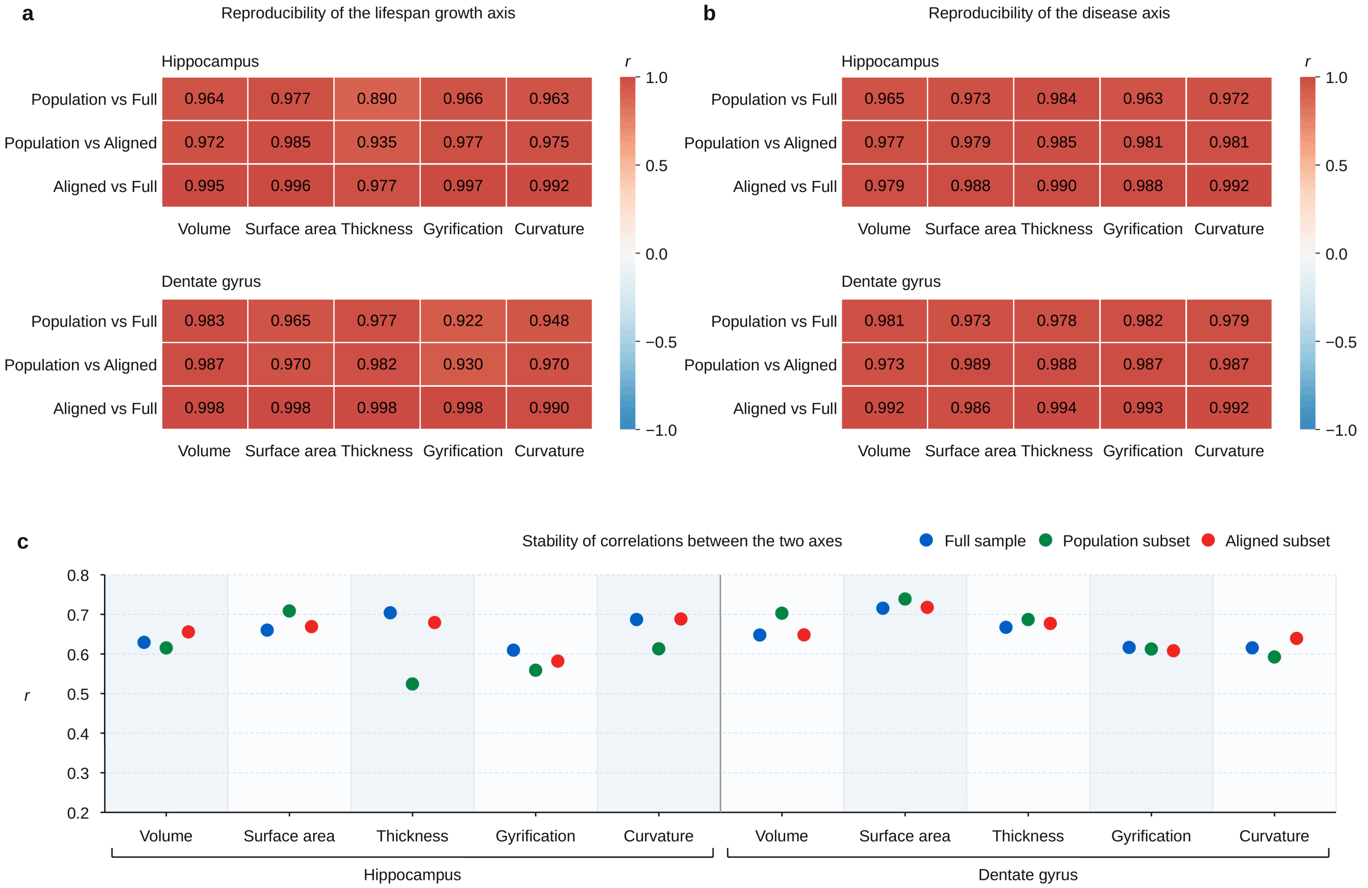


**Supplementary Fig. 11 | Robustness of the lifespan growth and disease axes to population restriction.** **a,b,** Pairwise spatial correlations (Pearson’s $r$) of the lifespan growth axis (**a**) and the disease axis (**b**) among the population subset, aligned subset and full sample for five morphometric measures in the hippocampus and dentate gyrus (all $P_{\text{spatial}} < 0.0001$). **c,** Spatial correlations between the two axes in the full sample (blue), population subset (green) and aligned subset (red). The population subset comprised only Chinese participants from cohorts recruited in China. The aligned subset comprised data from the full sample restricted to the same age range and diagnostic groups as the population subset.

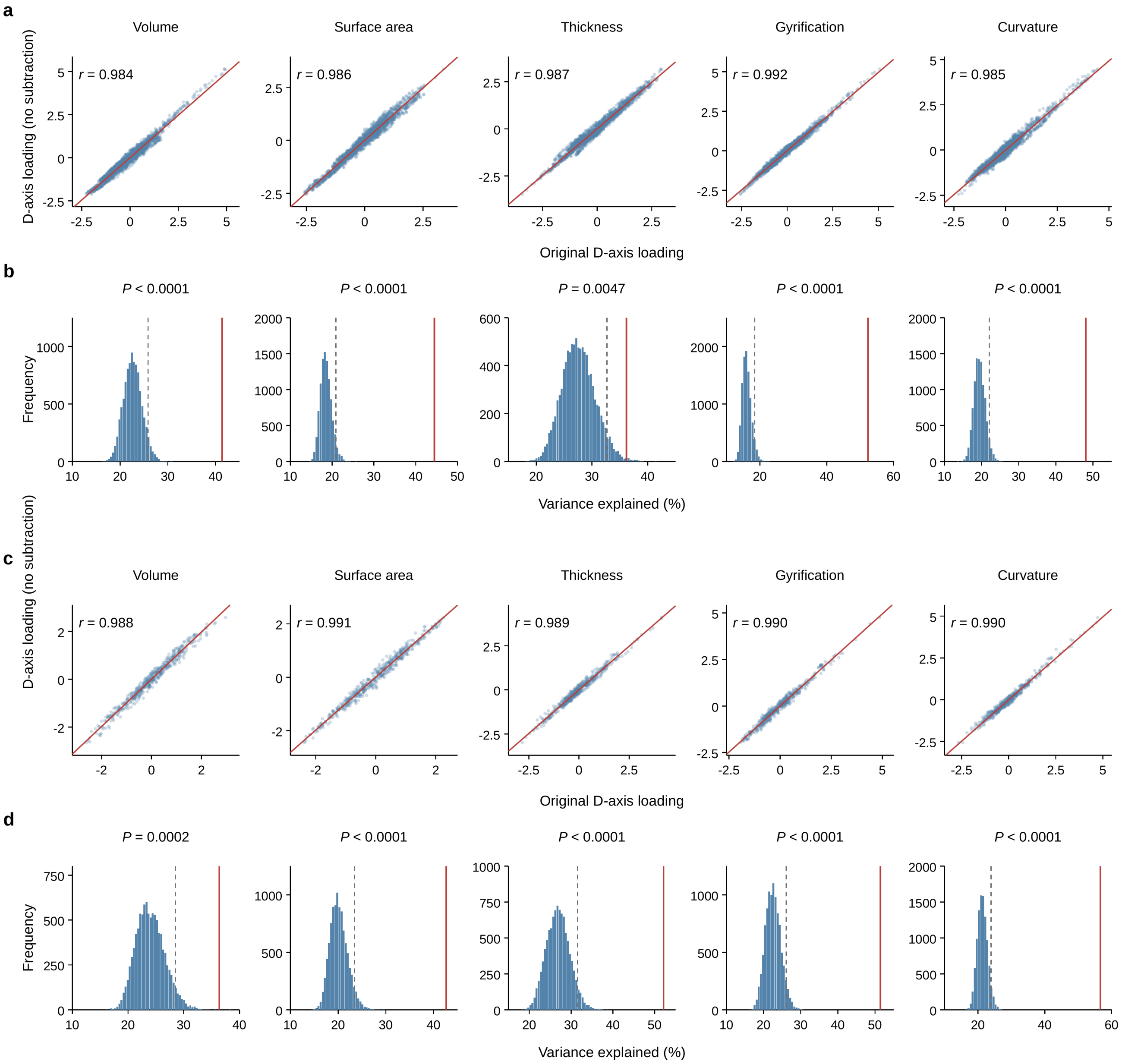


**Supplementary Fig. 12 | Robustness of the disease axis to omission of matched-control subtraction.** **a,c,** Spatial correlations (Pearson’s $r$) between the original D axes and those derived directly from mean patient $z$ maps without matched-control subtraction in the hippocampus (**a**) and dentate gyrus (**c**), with $P_{\text{spatial}} < 0.0001$ for all comparisons. Each point represents one vertex, with the loadings on each axis standardized across vertices; red lines show linear fits. **b,d,** Corresponding null distributions of variance explained in the hippocampus (**b**) and dentate gyrus (**d**), obtained from mean $z$ maps of matched healthy controls without subtraction (10,000 resamples). Red solid and gray dashed lines mark the observed values and the null 95th percentiles, respectively. From left to right, the columns in **a–d** show volume, surface area, thickness, gyrification and curvature. D axis, disease axis.

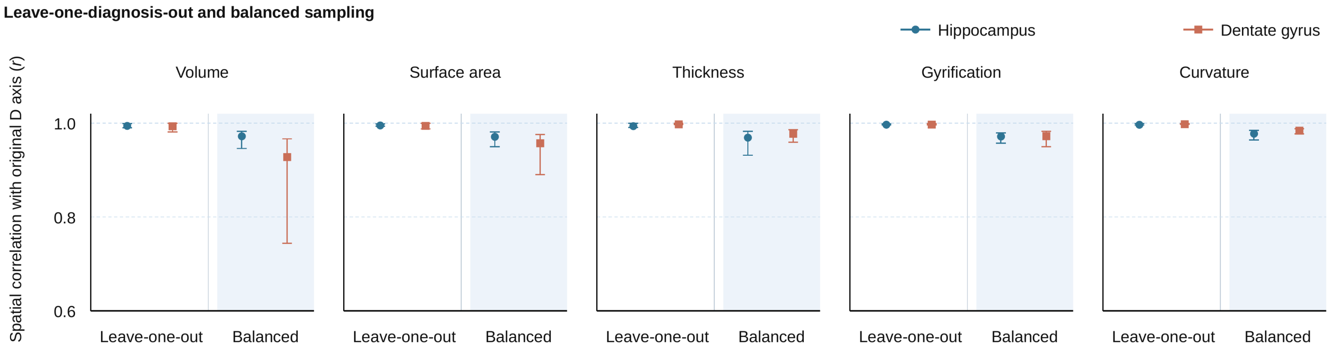


**Supplementary Fig. 13 | Robustness of the disease axis to diagnostic composition and balanced sampling.** Spatial correlations (Pearson’s $r$) between the original D axes and those derived after excluding each diagnostic group in turn or randomly sampling 100 patient scans per diagnostic group (10,000 resamples). Blue circles and orange squares indicate the hippocampus and dentate gyrus, respectively. Points indicate medians and error bars span the 2.5th–97.5th percentiles. D axis, disease axis.

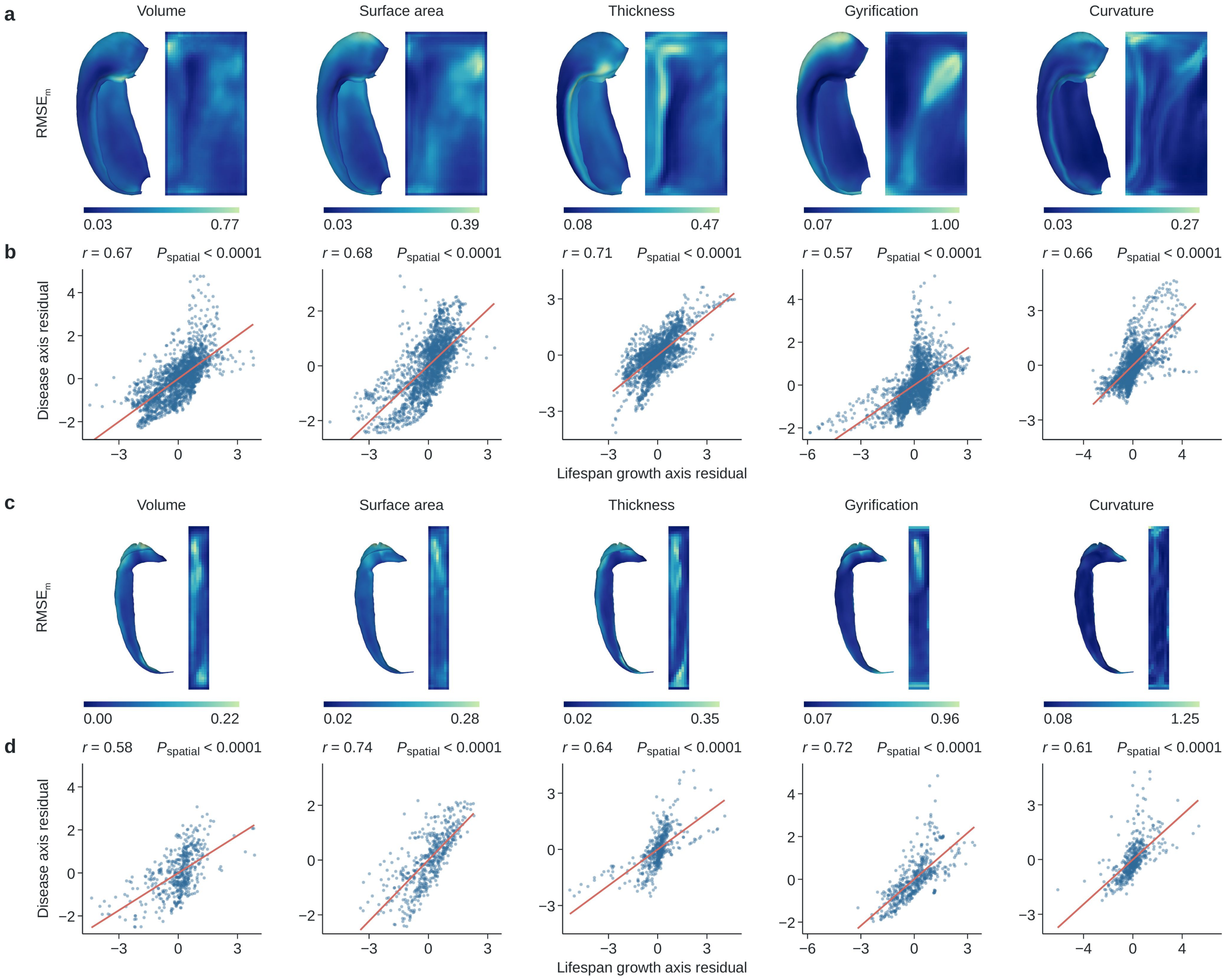



**Supplementary Fig. 14 | Spatial correspondence between the lifespan growth and disease axes after adjustment for normative residual variability. a,c,** Vertex-wise maps of normative residual variability, indexed by $RMSE_m$, on folded and unfolded surfaces of the hippocampus (**a**) and dentate gyrus (**c**). **b,d,** Spatial correlations (Pearson’s *r*) between the lifespan growth and disease axes after regressing out $RMSE_m$ from both axes in the hippocampus (**b**) and dentate gyrus (**d**). Each point represents one vertex, with the residuals of each axis standardized across vertices. Red lines show linear fits. $P_{spatial}$ values were obtained using eigenstrapping. Columns in **a–d** show volume, surface area, thickness, gyrification and curvature from left to right. $RMSE_m$, mean cross-validation root mean squared error.

### Supplementary Tables

**Supplementary Table 1.** Characteristics of the healthy reference sample

| Data source | Population | Scans | Age (years) | Female (%) | Sites | Field strength | Voxel dimensions (mm) |
| --- | --- | --- | --- | --- | --- | --- | --- |
| CHART[1] | Chinese | 27,150 | 41.1 [4–90] | 52.4 | 105 | 1.5 T, 3.0 T | ≤ 1 × 1 × 1 |
| SALD[2] | Chinese | 476 | 44.5 [19–78] | 63.4 | 1 | 3.0 T | 1 × 1 × 1 |
| CHCP[3] | Chinese | 357 | 34.2 [18–79] | 53.8 | 1 | 3.0 T | 0.8 × 0.8 × 0.8 |
| ABIDE[4,5] | International | 934 | 16.1 [5.9–64] | 24.3 | 7 | 1.5 T, 3.0 T | 1 × 1 × 1, 1 × 1 × 1.3 |
| ADHD-200[6] | International | 502 | 12.3 [7.1–26.3] | 48.6 | 3 | 1.5 T, 3.0 T | 1 × 1 × 1, 1 × 1 × 1.3 |
| SRPBS[7] | Japanese | 722 | 38.1 [18–80] | 45.7 | 2 | 3.0 T | 1 × 1 × 1 |
| IXI | United Kingdom | 490 | 48.7 [20–86.2] | 56.1 | 3 | 1.5 T, 3.0 T | 1 × 1 × 1.2 |
| ADNI[8] | North American | 3,151 | 74.5 [51–90] | 57.3 | 6 | 1.5 T, 3.0 T | 1 × 1 × 1, 1 × 1 × 1.2 |
| OpenNeuro[a] | International | 4,181 | 28.3 [4.1–90] | 55.9 | 28 | 3.0 T | 1 × 1 × 1, 0.8 × 0.8 × 0.8 |
| Total | | 37,963 | 41.5 [4–90] | 52.6 | 156 | | |

Age is reported as mean [range]. Female percentages are based on MRI scans.

[a] OpenNeuro included 26 datasets (ds000030, ds000228, ds001894, ds002790, ds003346, ds003592, ds003604, ds003643, ds003826, ds004146, ds004199, ds004469, ds004611, ds004856, ds005123, ds005237, ds005270, ds005896, ds005901, ds005917, ds006169, ds006239, ds006303, ds006577, ds006926 and ds006948)[9–34]. Shared acquisitions between ds006303 and ds006577 were counted once.

Abbreviations: CHART, Chinese Brain Health Imaging Consortium; SALD, Southwest University Adult Lifespan Dataset; CHCP, Chinese Human Connectome Project; ABIDE, Autism Brain Imaging Data Exchange; ADHD, attention-deficit/hyperactivity disorder; SRPBS, Strategic Research Program for the Promotion of Brain Science; IXI, Information eXtraction from Images; ADNI, Alzheimer’s Disease Neuroimaging Initiative; MRI, magnetic resonance imaging.

**Supplementary Table 2.** Characteristics of primary and independent validation samples

| Diagnostic group or cohort | Scans | Age (years) | Female (%) | Assessment | No. of scores | Score, mean (s.d.) |
|---|---|---|---|---|---|---|
| **Primary patient sample** | | | | | | |
| AD | 579 | 67.5 [50–87] | 60.8 | MoCA | 450 | 12.52 (6.35) |
| | | | | MMSE | 460 | 17.34 (6.82) |
| MCI | 526 | 64.7 [42–84] | 63.3 | MoCA | 381 | 20.38 (4.14) |
| | | | | MMSE | 386 | 25.25 (3.55) |
| CSVD | 1,098 | 61.2 [23–85] | 44.1 | MoCA | 696 | 20.41 (5.58) |
| | | | | MMSE | 570 | 25.06 (4.74) |
| PD | 1,232 | 61.1 [21–86] | 45.0 | MoCA | 956 | 21.32 (5.01) |
| MS | 505 | 36.3 [18–79.3] | 64.2 | SDMT | 108 | 49.86 (13.08) |
| NMOSD | 383 | 43.0 [18–69.9] | 91.1 | EDSS | 263 | 3.79 (2.07) |
| EPI | 210 | 18.9 [4–76] | 48.1 | — | — | — |
| SZ | 332 | 36.5 [14–67] | 40.7 | SAPS | 162 | 48.96 (23.21) |
| MDD | 706 | 40.2 [17–75] | 58.8 | HAMD | 303 | 29.18 (10.45) |
| BD | 126 | 35.4 [17–56] | 45.2 | YMRS | 64 | 9.77 (10.40) |
| GAD | 296 | 29.6 [8–62] | 63.5 | HAMA | 88 | 21.90 (6.58) |
| ASD | 959 | 18.1 [5.1–64] | 14.3 | ADOS communication | 526 | 3.52 (1.60) |
| ADHD | 364 | 13.9 [7.2–50] | 25.5 | — | — | — |
| CUD | 105 | 32.6 [18–50] | 12.4 | — | — | — |
| Total | 7,421 | 45.0 [4–87] | 47.6 | | | |
| **Independent validation samples** | | | | | | |
| ADNI (AD and MCI) | 676 | 72.7 [55–90] | 46.0 | MoCA | 676 | 21.43 (4.37) |
| | | | | MMSE | 676 | 26.76 (2.78) |
| TCP | 119 | 34.0 [18.3–64.5] | 58.8 | Matrix reasoning | 119 | 21.55 (8.11) |
| | | | | Digit symbol matching | 118 | 48.27 (9.57) |

Age is reported as mean [range]. Female percentages are based on MRI scans. —, no assessment included in the analysis.

Abbreviations: s.d., standard deviation; AD, Alzheimer’s disease; MoCA, Montreal Cognitive Assessment; MMSE, Mini-Mental State Examination; MCI, mild cognitive impairment; CSVD, cerebral small vessel disease; PD, Parkinson’s disease; MS, multiple sclerosis; SDMT, Symbol Digit Modalities Test; NMOSD, neuromyelitis optica spectrum disorder (aquaporin-4 antibody-positive); EDSS, Expanded Disability Status Scale; EPI, epilepsy; SZ, schizophrenia; SAPS, Scale for the Assessment of Positive Symptoms; MDD, major depressive disorder; HAMD, Hamilton Depression Rating Scale; BD, bipolar disorder; YMRS, Young Mania Rating Scale; GAD, generalized anxiety disorder; HAMA, Hamilton Anxiety Rating Scale; ASD, autism spectrum disorder; ADOS, Autism Diagnostic Observation Schedule; ADHD, attention-deficit/hyperactivity disorder; CUD, cocaine use disorder; ADNI, Alzheimer’s Disease Neuroimaging Initiative; TCP, Transdiagnostic Connectome Project; MRI, magnetic resonance imaging.

**Supplementary Table 3.** Matched healthy controls for the primary patient sample

| Diagnosis | Scans | Matched control age (years) | Mean age difference (years) | Same-site matches (%) |
| --- | --- | --- | --- | --- |
| AD | 579 | 67.1 (8.0) | −0.4 | 100.0 |
| MCI | 526 | 64.6 (7.4) | −0.1 | 100.0 |
| CSVD | 1,098 | 60.8 (9.9) | −0.4 | 99.6 |
| PD | 1,232 | 60.3 (10.6) | −0.8 | 96.3 |
| MS | 505 | 36.4 (12.2) | +0.1 | 100.0 |
| NMOSD | 383 | 43.0 (13.7) | 0.0 | 100.0 |
| EPI | 210 | 21.3 (15.4) | +2.3 | 98.1 |
| SZ | 332 | 36.2 (11.5) | −0.2 | 93.1 |
| MDD | 706 | 40.0 (12.8) | −0.2 | 79.3 |
| BD | 126 | 35.5 (9.6) | +0.1 | 100.0 |
| GAD | 296 | 28.3 (17.2) | −1.3 | 85.1 |
| ASD | 959 | 18.4 (10.5) | +0.3 | 95.8 |
| ADHD | 364 | 14.1 (7.7) | +0.2 | 65.1 |
| CUD | 105 | 32.6 (7.8) | 0.0 | 100.0 |

Matched control age is reported as mean (s.d.). Age differences are calculated as matched control age minus patient age.

Abbreviations: AD, Alzheimer’s disease; MCI, mild cognitive impairment; CSVD, cerebral small vessel disease; PD, Parkinson’s disease; MS, multiple sclerosis; NMOSD, neuromyelitis optica spectrum disorder (aquaporin-4 antibody-positive); EPI, epilepsy; SZ, schizophrenia; MDD, major depressive disorder; BD, bipolar disorder; GAD, generalized anxiety disorder; ASD, autism spectrum disorder; ADHD, attention-deficit/hyperactivity disorder; CUD, cocaine use disorder; s.d., standard deviation.

**Supplementary Table 4.** Disorder-specific expression of disease axes in the hippocampus

| Diagnosis | Volume | Surface area | Thickness | Gyrification | Curvature |
| --- | --- | --- | --- | --- | --- |
| AD | 0.784 | 0.780 | 0.841 | 0.876 | 0.794 |
| MCI | 0.821 | 0.830 | 0.913 | 0.873 | 0.823 |
| CSVD | 0.762 | 0.836 | 0.871 | 0.780 | 0.900 |
| PD | 0.802 | 0.790 | 0.668 | 0.810 | 0.806 |
| MS | 0.810 | 0.862 | 0.639 | 0.829 | 0.770 |
| NMOSD | 0.700 | 0.750 | 0.529 | 0.672 | 0.747 |
| EPI | 0.597 | 0.510 | 0.047 | 0.694 | 0.715 |
| SZ | 0.619 | 0.616 | 0.684 | 0.775 | 0.778 |
| MDD | 0.512 | 0.682 | 0.676 | 0.760 | 0.700 |
| BD | 0.310 | 0.391 | 0.362 | 0.342 | 0.536 |
| GAD | 0.113 | 0.364 | 0.563 | 0.374 | 0.651 |
| ASD | 0.509 | 0.576 | 0.489 | 0.742 | 0.595 |
| ADHD | 0.363 | 0.294 | 0.388 | 0.604 | 0.499 |
| CUD | 0.562 | 0.437 | −0.155 | 0.424 | −0.027 |

Abbreviations: AD, Alzheimer’s disease; MCI, mild cognitive impairment; CSVD, cerebral small vessel disease; PD, Parkinson’s disease; MS, multiple sclerosis; NMOSD, neuromyelitis optica spectrum disorder (aquaporin-4 antibody-positive); EPI, epilepsy; SZ, schizophrenia; MDD, major depressive disorder; BD, bipolar disorder; GAD, generalized anxiety disorder; ASD, autism spectrum disorder; ADHD, attention-deficit/hyperactivity disorder; CUD, cocaine use disorder.

**Supplementary Table 5.** Disorder-specific expression of disease axes in the dentate gyrus

| Diagnosis | Volume | Surface area | Thickness | Gyrification | Curvature |
| --- | --- | --- | --- | --- | --- |
| AD | 0.754 | 0.775 | 0.758 | 0.828 | 0.803 |
| MCI | 0.843 | 0.715 | 0.832 | 0.869 | 0.882 |
| CSVD | 0.858 | 0.820 | 0.897 | 0.884 | 0.902 |
| PD | 0.826 | 0.787 | 0.866 | 0.858 | 0.860 |
| MS | 0.897 | 0.886 | 0.872 | 0.884 | 0.876 |
| NMOSD | 0.688 | 0.717 | 0.863 | 0.712 | 0.716 |
| EPI | 0.302 | 0.345 | 0.585 | 0.189 | 0.721 |
| SZ | 0.319 | 0.742 | 0.743 | 0.740 | 0.879 |
| MDD | 0.671 | 0.729 | 0.775 | 0.827 | 0.813 |
| BD | −0.002 | 0.428 | 0.324 | 0.459 | 0.668 |
| GAD | 0.034 | 0.140 | 0.591 | 0.425 | 0.703 |
| ASD | 0.448 | 0.469 | 0.810 | 0.691 | 0.657 |
| ADHD | −0.094 | 0.149 | 0.588 | 0.500 | 0.523 |
| CUD | 0.225 | 0.432 | −0.176 | 0.460 | 0.293 |

Abbreviations: AD, Alzheimer’s disease; MCI, mild cognitive impairment; CSVD, cerebral small vessel disease; PD, Parkinson’s disease; MS, multiple sclerosis; NMOSD, neuromyelitis optica spectrum disorder (aquaporin-4 antibody-positive); EPI, epilepsy; SZ, schizophrenia; MDD, major depressive disorder; BD, bipolar disorder; GAD, generalized anxiety disorder; ASD, autism spectrum disorder; ADHD, attention-deficit/hyperactivity disorder; CUD, cocaine use disorder.

**Supplementary Table 6.** Spatial correlations of the lifespan growth and disease axes with anatomical coordinates

| **Measure** | **G axis–AP** | | **G axis–PD** | | **D axis–AP** | | **D axis–PD** | |
|---|---|---|---|---|---|---|---|---|
| | $r$ | $P_{\text{spatial,FDR}}$ | $r$ | $P_{\text{spatial,FDR}}$ | $r$ | $P_{\text{spatial,FDR}}$ | $r$ | $P_{\text{spatial,FDR}}$ |
| **Hippocampus** | | | | | | | | |
| Volume | −0.122 | 0.8062 | 0.181 | 0.4898 | −0.477 | 0.4898 | 0.199 | 0.4898 |
| Surface area | −0.189 | 0.5381 | 0.161 | 0.5062 | −0.408 | 0.5062 | 0.165 | 0.5062 |
| Thickness | 0.054 | 0.9947 | 0.157 | 0.9947 | −0.003 | 0.9947 | −0.022 | 0.9947 |
| Gyrification | −0.202 | 0.6237 | 0.042 | 0.8143 | −0.525 | 0.6237 | 0.165 | 0.6237 |
| Curvature | 0.106 | 0.9167 | 0.377 | 0.0472 | 0.085 | 0.9167 | 0.460 | 0.0472 |
| **Dentate gyrus** | | | | | | | | |
| Volume | −0.225 | 0.8982 | −0.158 | 0.8027 | 0.050 | 0.8982 | 0.117 | 0.8982 |
| Surface area | −0.188 | 0.9303 | 0.014 | 0.9303 | −0.315 | 0.9303 | 0.145 | 0.9303 |
| Thickness | −0.226 | 0.9988 | −0.075 | 0.9988 | 0.001 | 0.9988 | 0.040 | 0.9988 |
| Gyrification | −0.012 | 0.9854 | −0.109 | 0.8471 | −0.383 | 0.8471 | −0.055 | 0.8471 |
| Curvature | −0.002 | 0.9926 | 0.008 | 0.9926 | −0.020 | 0.9926 | −0.068 | 0.9926 |

Values are Pearson correlation coefficients ($r$) and FDR-adjusted spatial $P$ values.

Abbreviations: G axis, lifespan growth axis; D axis, disease axis; AP, anterior–posterior coordinate; PD, proximal–distal coordinate; FDR, false discovery rate.

**Supplementary Table 7.** Hippocampal subfield analysis of the lifespan growth and disease axes

| Statistic | Volume | Surface area | Thickness | Gyrification | Curvature |
| --- | --- | --- | --- | --- | --- |
| **Spatial variance explained by subfield ($\eta^2$)** | | | | | |
| D axis | 10.2% | 26.9% | 27.4% | 10.5% | 32.6% |
| G axis | 7.4% | 16.4% | 9.8% | 9.6% | 25.5% |
| **Spatial correlation between the G and D axes** | | | | | |
| Original, $r$ | 0.629 | 0.660 | 0.704 | 0.609 | 0.687 |
| Original, $P_{\text{spatial}}$ | 0.0001 | 0.0001 | 0.0001 | 0.0001 | 0.0001 |
| Subfield-adjusted, $r$ | 0.601 | 0.583 | 0.683 | 0.591 | 0.577 |
| Subfield-adjusted, $P_{\text{spatial}}$ | 0.0001 | 0.0001 | 0.0001 | 0.0001 | 0.0001 |
| **Vertices in the lowest D-axis decile (% of each subfield)** | | | | | |
| Subiculum | 4.1% | 0.0% | 9.0% | 7.4% | 22.0% |
| CA1 | 19.0% | 21.1% | 1.1% | 14.7% | 3.8% |
| CA2 | 0.0% | 2.0% | 20.1% | 0.0% | 15.4% |
| CA3 | 0.0% | 1.0% | 41.6% | 1.9% | 0.5% |
| CA4 | 0.0% | 0.0% | 17.2% | 12.7% | 8.2% |
| **Vertices in the highest D-axis decile (% of each subfield)** | | | | | |
| Subiculum | 3.5% | 5.6% | 0.5% | 6.1% | 2.0% |
| CA1 | 9.9% | 2.5% | 20.0% | 7.3% | 1.1% |
| CA2 | 26.2% | 31.5% | 8.1% | 22.8% | 24.2% |
| CA3 | 20.6% | 43.5% | 0.0% | 22.0% | 57.4% |
| CA4 | 6.0% | 6.7% | 0.0% | 14.2% | 20.1% |

Abbreviations: G axis, lifespan growth axis; D axis, disease axis; CA1–CA4, cornu ammonis subfields 1–4.

**Supplementary Table 8.** Cognitive score prediction and axis correlations

| | Hippocampus | | | | Dentate gyrus | | | |
|---|---|---|---|---|---|---|---|---|
| **Measure** | **Vertex-wise** | **Two-axis** | **G axis** | **D axis** | **Vertex-wise** | **Two-axis** | **G axis** | **D axis** |
| **AD / MoCA** | | | | | | | | |
| Volume | $0.462^{***}$ | $0.317^{***}$ | $-0.410^{**}$ | $-0.646^{***}$ | $0.354^{***}$ | $0.362^{***}$ | $-0.571^{***}$ | $-0.349^{**}$ |
| Surface area | $0.439^{***}$ | $0.349^{***}$ | $-0.555^{***}$ | $-0.725^{***}$ | $0.324^{***}$ | $0.252^{***}$ | $-0.324^{**}$ | $-0.450^{***}$ |
| Thickness | $0.427^{***}$ | $0.392^{***}$ | $-0.620^{***}$ | $-0.785^{***}$ | $0.361^{***}$ | $0.398^{***}$ | $-0.617^{***}$ | $-0.590^{***}$ |
| Gyrification | $0.367^{***}$ | $0.267^{***}$ | $-0.548^{**}$ | $-0.702^{***}$ | $0.282^{***}$ | $0.264^{***}$ | $-0.488^{***}$ | $-0.666^{***}$ |
| Curvature | $0.374^{***}$ | $0.372^{***}$ | $-0.386^{***}$ | $-0.632^{***}$ | $0.344^{***}$ | $0.334^{***}$ | $-0.559^{***}$ | $-0.535^{***}$ |
| **AD / MMSE** | | | | | | | | |
| Volume | $0.417^{***}$ | $0.316^{***}$ | $-0.409^{**}$ | $-0.664^{***}$ | $0.361^{***}$ | $0.368^{***}$ | $-0.539^{***}$ | $-0.408^{***}$ |
| Surface area | $0.382^{***}$ | $0.323^{***}$ | $-0.532^{***}$ | $-0.714^{***}$ | $0.321^{***}$ | $0.260^{***}$ | $-0.323^{**}$ | $-0.406^{**}$ |
| Thickness | $0.396^{***}$ | $0.367^{***}$ | $-0.589^{***}$ | $-0.767^{***}$ | $0.362^{***}$ | $0.384^{***}$ | $-0.615^{***}$ | $-0.602^{***}$ |
| Gyrification | $0.366^{***}$ | $0.278^{***}$ | $-0.543^{**}$ | $-0.711^{***}$ | $0.314^{***}$ | $0.257^{***}$ | $-0.469^{***}$ | $-0.614^{***}$ |
| Curvature | $0.360^{***}$ | $0.348^{***}$ | $-0.379^{**}$ | $-0.630^{***}$ | $0.360^{***}$ | $0.344^{***}$ | $-0.525^{***}$ | $-0.527^{***}$ |
| **MCI / MoCA** | | | | | | | | |
| Volume | $0.398^{***}$ | $0.372^{***}$ | $-0.461^{***}$ | $-0.787^{***}$ | $0.374^{***}$ | $0.360^{***}$ | $-0.374^{**}$ | $-0.572^{***}$ |
| Surface area | $0.344^{***}$ | $0.326^{***}$ | $-0.622^{***}$ | $-0.768^{***}$ | $0.312^{***}$ | $0.317^{***}$ | $-0.479^{***}$ | $-0.676^{***}$ |
| Thickness | $0.362^{***}$ | $0.340^{***}$ | $-0.569^{***}$ | $-0.737^{***}$ | $0.329^{***}$ | $0.291^{***}$ | $-0.575^{***}$ | $-0.594^{***}$ |
| Gyrification | $0.237^{***}$ | $0.209^{***}$ | $-0.645^{***}$ | $-0.644^{**}$ | $0.257^{***}$ | $0.231^{***}$ | $-0.534^{***}$ | $-0.687^{***}$ |
| Curvature | $0.306^{***}$ | $0.273^{***}$ | $-0.560^{***}$ | $-0.733^{***}$ | $0.302^{***}$ | $0.292^{***}$ | $-0.692^{***}$ | $-0.615^{***}$ |
| **MCI / MMSE** | | | | | | | | |
| Volume | $0.410^{***}$ | $0.392^{***}$ | $-0.458^{**}$ | $-0.724^{***}$ | $0.360^{***}$ | $0.362^{***}$ | $-0.472^{***}$ | $-0.611^{***}$ |
| Surface area | $0.383^{***}$ | $0.355^{***}$ | $-0.619^{***}$ | $-0.689^{***}$ | $0.306^{***}$ | $0.321^{***}$ | $-0.375^{**}$ | $-0.603^{***}$ |
| Thickness | $0.361^{***}$ | $0.294^{***}$ | $-0.511^{***}$ | $-0.604^{***}$ | $0.305^{***}$ | $0.307^{***}$ | $-0.634^{***}$ | $-0.631^{***}$ |
| Gyrification | $0.286^{***}$ | $0.281^{***}$ | $-0.628^{***}$ | $-0.565^{**}$ | $0.303^{***}$ | $0.269^{***}$ | $-0.543^{***}$ | $-0.725^{***}$ |
| Curvature | $0.329^{***}$ | $0.235^{***}$ | $-0.517^{***}$ | $-0.645^{***}$ | $0.282^{***}$ | $0.271^{***}$ | $-0.662^{***}$ | $-0.539^{***}$ |
| **CSVD / MoCA** | | | | | | | | |
| Volume | $0.302^{***}$ | $0.239^{***}$ | $-0.375^{**}$ | $-0.670^{***}$ | $0.346^{***}$ | $0.313^{***}$ | $-0.530^{***}$ | $-0.652^{***}$ |
| Surface area | $0.303^{***}$ | $0.249^{***}$ | $-0.310^{*}$ | $-0.611^{***}$ | $0.339^{***}$ | $0.287^{***}$ | $-0.350^{*}$ | $-0.647^{***}$ |
| Thickness | $0.339^{***}$ | $0.231^{***}$ | $-0.682^{***}$ | $-0.753^{***}$ | $0.327^{***}$ | $0.312^{***}$ | $-0.730^{***}$ | $-0.742^{***}$ |
| Gyrification | $0.223^{***}$ | $0.148^{***}$ | $-0.449^{***}$ | $-0.685^{***}$ | $0.226^{***}$ | $0.260^{***}$ | $-0.541^{***}$ | $-0.811^{***}$ |
| Curvature | $0.343^{***}$ | $0.263^{***}$ | $-0.513^{***}$ | $-0.665^{***}$ | $0.319^{***}$ | $0.323^{***}$ | $-0.631^{***}$ | $-0.738^{***}$ |
| **CSVD / MMSE** | | | | | | | | |
| Volume | $0.331^{***}$ | $0.223^{***}$ | $-0.155$ | $-0.393^{*}$ | $0.358^{***}$ | $0.330^{***}$ | $-0.525^{***}$ | $-0.616^{***}$ |
| Surface area | $0.313^{***}$ | $0.253^{***}$ | $0.060$ | $-0.226$ | $0.388^{***}$ | $0.291^{***}$ | $-0.312^{*}$ | $-0.586^{***}$ |
| Thickness | $0.367^{***}$ | $0.168^{***}$ | $-0.575^{***}$ | $-0.584^{***}$ | $0.356^{***}$ | $0.343^{***}$ | $-0.700^{***}$ | $-0.733^{***}$ |
| Gyrification | $0.277^{***}$ | $0.161^{***}$ | $-0.366^{**}$ | $-0.622^{**}$ | $0.263^{***}$ | $0.276^{***}$ | $-0.547^{***}$ | $-0.816^{***}$ |
| Curvature | $0.392^{***}$ | $0.251^{***}$ | $-0.438^{***}$ | $-0.539^{***}$ | $0.360^{***}$ | $0.361^{***}$ | $-0.628^{***}$ | $-0.721^{***}$ |
| **PD / MoCA** | | | | | | | | |
| Volume | $0.171^{***}$ | $0.138^{***}$ | $-0.193$ | $-0.427$ | $0.130^{***}$ | $0.174^{***}$ | $-0.601^{***}$ | $-0.710^{***}$ |
| Surface area | $0.152^{***}$ | $0.138^{***}$ | $-0.316^{**}$ | $-0.611^{***}$ | $0.161^{***}$ | $0.163^{***}$ | $-0.368^{*}$ | $-0.766^{***}$ |
| Thickness | $0.072^{*}$ | $0.074^{**}$ | $-0.389^{**}$ | $-0.555^{***}$ | $0.158^{***}$ | $0.161^{***}$ | $-0.606^{***}$ | $-0.585^{***}$ |
| Gyrification | $0.054$ | $0.065^{**}$ | $-0.394^{***}$ | $-0.612^{**}$ | $0.053$ | $0.010$ | $-0.126$ | $-0.484^{**}$ |
| Curvature | $0.130^{***}$ | $0.150^{***}$ | $-0.626^{***}$ | $-0.658^{***}$ | $0.166^{***}$ | $0.149^{***}$ | $-0.719^{***}$ | $-0.651^{***}$ |
| **MS / SDMT** | | | | | | | | |
| Volume | $0.298^{**}$ | $0.291^{***}$ | $-0.450^{**}$ | $-0.707^{***}$ | $0.326^{***}$ | $0.338^{***}$ | $-0.434^{***}$ | $-0.467^{***}$ |
| Surface area | $0.405^{***}$ | $0.363^{***}$ | $-0.493^{***}$ | $-0.719^{***}$ | $0.315^{**}$ | $0.285^{***}$ | $-0.246$ | $-0.607^{***}$ |
| Thickness | $0.228^{**}$ | $0.270^{**}$ | $-0.509^{***}$ | $-0.525^{***}$ | $0.278^{**}$ | $0.371^{***}$ | $-0.612^{***}$ | $-0.591^{***}$ |
| Gyrification | $-0.023$ | $0.250^{**}$ | $-0.630^{***}$ | $-0.596^{**}$ | $0.195^{*}$ | $0.202^{**}$ | $-0.366^{**}$ | $-0.683^{***}$ |
| Curvature | $0.484^{***}$ | $0.343^{***}$ | $-0.436^{***}$ | $-0.505^{***}$ | $0.159^{*}$ | $0.173^{*}$ | $-0.500^{***}$ | $-0.559^{***}$ |

Values are Pearson correlation coefficients ($r$). $*P < 0.05$, $**P < 0.01$, $***P < 0.001$ (FDR-adjusted).

Abbreviations: G axis, lifespan growth axis; D axis, disease axis; AD, Alzheimer’s disease; MoCA, Montreal Cognitive Assessment; MMSE, Mini-Mental State Examination; MCI, mild cognitive impairment; CSVD, cerebral small vessel disease; PD, Parkinson’s disease; MS, multiple sclerosis; SDMT, Symbol Digit Modalities Test; FDR, false discovery rate.

**Supplementary Table 9.** Other clinical score prediction and axis correlations

| | Hippocampus | | | | Dentate gyrus | | | |
|---|---|---|---|---|---|---|---|---|
| **Measure** | **Vertex-wise** | **Two-axis** | **G axis** | **D axis** | **Vertex-wise** | **Two-axis** | **G axis** | **D axis** |
| **NMOSD / EDSS** | | | | | | | | |
| Volume | $0.184^{*}$ | −0.214 | 0.230 | 0.276 | 0.015 | −0.213 | −0.101 | 0.174 |
| Surface area | $0.177^{*}$ | −0.030 | 0.301 | $0.461^{**}$ | $0.207^{**}$ | 0.091 | $0.490^{***}$ | $0.648^{***}$ |
| Thickness | $0.216^{**}$ | −0.228 | 0.203 | 0.071 | 0.096 | −0.143 | 0.003 | 0.183 |
| Gyrification | 0.127 | −0.005 | 0.347 | 0.093 | 0.075 | −0.067 | 0.224 | $0.469^{*}$ |
| Curvature | $0.489^{***}$ | $0.131^{*}$ | $0.476^{***}$ | $0.390^{***}$ | $0.241^{**}$ | 0.083 | $0.407^{***}$ | $0.432^{***}$ |
| **SZ / SAPS** | | | | | | | | |
| Volume | 0.195 | −0.242 | 0.151 | −0.176 | −0.144 | −0.563 | −0.147 | 0.047 |
| Surface area | 0.090 | −0.501 | 0.156 | −0.056 | 0.032 | −0.239 | −0.100 | $-0.442^{*}$ |
| Thickness | 0.226 | 0.107 | −0.209 | $-0.441^{**}$ | −0.028 | −0.204 | −0.287 | $-0.333^{*}$ |
| Gyrification | 0.254 | −0.421 | 0.039 | 0.089 | 0.149 | 0.012 | $-0.414^{**}$ | $-0.464^{**}$ |
| Curvature | 0.136 | −0.045 | $-0.256^{**}$ | $-0.470^{***}$ | 0.060 | −0.060 | $0.154^{*}$ | $-0.153^{*}$ |
| **MDD / HAMD** | | | | | | | | |
| Volume | −0.072 | −0.260 | −0.099 | −0.107 | 0.007 | −0.300 | −0.274 | 0.022 |
| Surface area | −0.085 | −0.148 | −0.279 | −0.287 | −0.025 | −0.363 | 0.175 | 0.209 |
| Thickness | −0.024 | −0.184 | 0.152 | $0.273^{*}$ | 0.012 | −0.254 | −0.110 | 0.058 |
| Gyrification | 0.021 | −0.121 | −0.306 | −0.336 | −0.017 | −0.206 | −0.132 | −0.264 |
| Curvature | −0.084 | −0.198 | 0.013 | 0.195 | −0.107 | −0.247 | 0.110 | $0.238^{**}$ |
| **BD / YMRS** | | | | | | | | |
| Volume | −0.485 | −0.810 | −0.215 | −0.087 | 0.186 | −0.714 | −0.220 | −0.123 |
| Surface area | −0.300 | −0.460 | 0.118 | $0.464^{**}$ | −0.309 | −0.625 | −0.051 | 0.251 |
| Thickness | −0.092 | −0.083 | 0.147 | $0.377^{***}$ | 0.088 | −0.796 | −0.194 | −0.058 |
| Gyrification | −0.349 | −0.822 | −0.057 | −0.181 | −0.342 | −0.746 | −0.224 | −0.241 |
| Curvature | −0.096 | −0.044 | $0.367^{***}$ | $0.493^{***}$ | −0.329 | −0.508 | $0.282^{***}$ | $0.326^{***}$ |
| **GAD / HAMA** | | | | | | | | |
| Volume | −0.076 | −0.672 | −0.285 | 0.052 | −0.220 | −0.683 | −0.045 | 0.007 |
| Surface area | −0.104 | −0.346 | −0.101 | 0.340 | −0.273 | −0.719 | −0.112 | 0.097 |
| Thickness | 0.026 | −0.057 | 0.057 | $0.358^{***}$ | −0.083 | −0.603 | 0.125 | 0.137 |
| Gyrification | −0.112 | −0.056 | 0.127 | 0.464 | −0.439 | −0.472 | −0.128 | 0.184 |
| Curvature | 0.101 | −0.161 | 0.175 | $0.346^{***}$ | −0.197 | −0.663 | −0.018 | 0.031 |
| **ASD / ADOS communication** | | | | | | | | |
| Volume | $0.107^{*}$ | 0.035 | 0.110 | 0.253 | 0.026 | −0.060 | −0.017 | −0.139 |
| Surface area | 0.032 | −0.020 | 0.212 | 0.348 | 0.004 | −0.070 | −0.139 | −0.366 |
| Thickness | 0.025 | −0.159 | 0.140 | $0.310^{**}$ | −0.010 | −0.466 | 0.150 | −0.105 |
| Gyrification | −0.064 | −0.025 | 0.470 | 0.545 | −0.020 | −0.077 | 0.192 | 0.228 |
| Curvature | −0.013 | −0.099 | 0.208 | $0.248^{*}$ | −0.068 | −0.267 | $-0.226^{***}$ | $-0.156^{*}$ |

Values are Pearson correlation coefficients ($r$). $*P < 0.05$, $**P < 0.01$, $***P < 0.001$ (FDR-adjusted).

Abbreviations: G axis, lifespan growth axis; D axis, disease axis; NMOSD, neuromyelitis optica spectrum disorder (aquaporin-4 antibody-positive); EDSS, Expanded Disability Status Scale; SZ, schizophrenia; SAPS, Scale for the Assessment of Positive Symptoms; MDD, major depressive disorder; HAMD, Hamilton Depression Rating Scale; BD, bipolar disorder; YMRS, Young Mania Rating Scale; GAD, generalized anxiety disorder; HAMA, Hamilton Anxiety Rating Scale; ASD, autism spectrum disorder; ADOS, Autism Diagnostic Observation Schedule; FDR, false discovery rate.

**Supplementary Table 10.** Cross-disorder cognitive prediction and axis correlations

| | Hippocampus | | | | Dentate gyrus | | | |
|---|---|---|---|---|---|---|---|---|
| **Measure** | **Vertex-wise** | **Two-axis** | **G axis** | **D axis** | **Vertex-wise** | **Two-axis** | **G axis** | **D axis** |
| Volume | $0.356^{***}$ | $0.300^{***}$ | $-0.490^{***}$ | $-0.811^{***}$ | $0.336^{***}$ | $0.345^{***}$ | $-0.694^{***}$ | $-0.775^{***}$ |
| Surface area | $0.371^{***}$ | $0.306^{***}$ | $-0.601^{***}$ | $-0.814^{***}$ | $0.295^{***}$ | $0.280^{***}$ | $-0.360^{**}$ | $-0.663^{***}$ |
| Thickness | $0.359^{***}$ | $0.288^{***}$ | $-0.700^{***}$ | $-0.821^{***}$ | $0.321^{***}$ | $0.334^{***}$ | $-0.761^{***}$ | $-0.759^{***}$ |
| Gyrification | $0.265^{***}$ | $0.229^{***}$ | $-0.658^{***}$ | $-0.773^{***}$ | $0.257^{***}$ | $0.243^{***}$ | $-0.562^{***}$ | $-0.812^{***}$ |
| Curvature | $0.348^{***}$ | $0.297^{***}$ | $-0.569^{***}$ | $-0.743^{***}$ | $0.321^{***}$ | $0.283^{***}$ | $-0.710^{***}$ | $-0.712^{***}$ |

Values are Pearson correlation coefficients ($r$). *$P < 0.05$, **$P < 0.01$, ***$P < 0.001$ (FDR-adjusted).

Abbreviations: G axis, lifespan growth axis; D axis, disease axis; FDR, false discovery rate.

**Supplementary Table 11.** External cognitive prediction in ADNI and TCP

| | Hippocampus | | | | Dentate gyrus | | | |
|---|---|---|---|---|---|---|---|---|
| | **Locally trained models** | | **Common models** | | **Locally trained models** | | **Common models** | |
| **Measure** | **Vertex-wise** | **Two-axis** | **Vertex-wise** | **Two-axis** | **Vertex-wise** | **Two-axis** | **Vertex-wise** | **Two-axis** |
| **ADNI / MoCA** | | | | | | | | |
| Volume | $0.396^{***}$ | $0.345^{***}$ | $0.407^{***}$ | $0.354^{***}$ | $0.386^{***}$ | $0.392^{***}$ | $0.390^{***}$ | $0.399^{***}$ |
| Surface area | $0.380^{***}$ | $0.332^{***}$ | $0.412^{***}$ | $0.337^{***}$ | $0.351^{***}$ | $0.346^{***}$ | $0.334^{***}$ | $0.357^{***}$ |
| Thickness | $0.401^{***}$ | $0.357^{***}$ | $0.416^{***}$ | $0.362^{***}$ | $0.372^{***}$ | $0.360^{***}$ | $0.373^{***}$ | $0.366^{***}$ |
| Gyrification | $0.322^{***}$ | $0.235^{***}$ | $0.290^{***}$ | $0.237^{***}$ | $0.307^{***}$ | $0.263^{***}$ | $0.330^{***}$ | $0.276^{***}$ |
| Curvature | $0.414^{***}$ | $0.307^{***}$ | $0.379^{***}$ | $0.313^{***}$ | $0.345^{***}$ | $0.306^{***}$ | $0.366^{***}$ | $0.319^{***}$ |
| **ADNI / MMSE** | | | | | | | | |
| Volume | $0.397^{***}$ | $0.345^{***}$ | $0.420^{***}$ | $0.351^{***}$ | $0.397^{***}$ | $0.389^{***}$ | $0.392^{***}$ | $0.396^{***}$ |
| Surface area | $0.386^{***}$ | $0.343^{***}$ | $0.427^{***}$ | $0.348^{***}$ | $0.374^{***}$ | $0.357^{***}$ | $0.352^{***}$ | $0.368^{***}$ |
| Thickness | $0.421^{***}$ | $0.334^{***}$ | $0.421^{***}$ | $0.343^{***}$ | $0.400^{***}$ | $0.364^{***}$ | $0.373^{***}$ | $0.369^{***}$ |
| Gyrification | $0.318^{***}$ | $0.239^{***}$ | $0.289^{***}$ | $0.251^{***}$ | $0.307^{***}$ | $0.284^{***}$ | $0.338^{***}$ | $0.297^{***}$ |
| Curvature | $0.424^{***}$ | $0.311^{***}$ | $0.394^{***}$ | $0.318^{***}$ | $0.331^{***}$ | $0.268^{***}$ | $0.362^{***}$ | $0.280^{***}$ |
| **TCP / Matrix reasoning** | | | | | | | | |
| Volume | $0.256^{**}$ | $0.288^{***}$ | $0.339^{***}$ | $0.334^{***}$ | $0.261^{**}$ | $0.243^{**}$ | $0.293^{**}$ | $0.321^{***}$ |
| Surface area | $0.248^{**}$ | $0.254^{**}$ | $0.297^{**}$ | $0.324^{***}$ | $0.283^{**}$ | $0.296^{**}$ | $0.298^{**}$ | $0.368^{***}$ |
| Thickness | 0.083 | −0.003 | 0.125 | 0.167 | 0.089 | −0.313 | 0.099 | 0.091 |
| Gyrification | $0.132^{*}$ | $0.160^{*}$ | $0.277^{**}$ | $0.239^{**}$ | $0.228^{**}$ | $0.264^{***}$ | 0.177 | $0.289^{**}$ |
| Curvature | −0.071 | 0.065 | $0.189^{*}$ | $0.222^{*}$ | −0.060 | −0.144 | −0.060 | 0.103 |
| **TCP / Digit symbol matching** | | | | | | | | |
| Volume | $0.201^{**}$ | $0.260^{**}$ | $0.370^{***}$ | $0.326^{***}$ | $0.119^{*}$ | $0.094^{*}$ | 0.125 | $0.225^{*}$ |
| Surface area | $0.192^{*}$ | $0.253^{**}$ | $0.339^{***}$ | $0.303^{***}$ | $0.219^{**}$ | $0.243^{**}$ | $0.242^{**}$ | $0.314^{***}$ |
| Thickness | 0.046 | −0.254 | 0.150 | 0.087 | 0.074 | −0.310 | 0.040 | 0.063 |
| Gyrification | 0.026 | $0.133^{*}$ | $0.316^{***}$ | $0.233^{*}$ | $0.182^{*}$ | $0.207^{**}$ | 0.146 | $0.273^{**}$ |
| Curvature | 0.062 | $0.165^{*}$ | 0.169 | $0.267^{**}$ | 0.087 | −0.517 | 0.046 | 0.046 |

Values are Pearson correlation coefficients ($r$). *$P < 0.05$, **$P < 0.01$, ***$P < 0.001$ (FDR-adjusted).

Abbreviations: ADNI, Alzheimer’s Disease Neuroimaging Initiative; TCP, Transdiagnostic Connectome Project; MoCA, Montreal Cognitive Assessment; MMSE, Mini-Mental State Examination; FDR, false discovery rate.

**Supplementary Table 12.** Cognitive pattern correlations and prediction comparisons in ADNI and TCP

| | **Hippocampus** | | | **Dentate gyrus** | | |
| --- | --- | --- | --- | --- | --- | --- |
| **Measure** | **Cognitive pattern correlation ($r$)** | **Common vertex-wise $\Delta r$ (95% CI)** | **Common two-axis $\Delta r$ (95% CI)** | **Cognitive pattern correlation ($r$)** | **Common vertex-wise $\Delta r$ (95% CI)** | **Common two-axis $\Delta r$ (95% CI)** |
| **ADNI / MoCA** | | | | | | |
| Volume | $0.822^{***}$ | +0.011 (−0.018, 0.042) | −0.042 (−0.077, −0.011) | $0.713^{***}$ | +0.004 (−0.021, 0.028) | +0.013 (−0.007, 0.033) |
| Surface area | $0.788^{***}$ | +0.032 (0.005, 0.059) | −0.043 (−0.077, −0.010) | $0.608^{***}$ | −0.017 (−0.052, 0.018) | +0.007 (−0.029, 0.054) |
| Thickness | $0.932^{***}$ | +0.015 (−0.019, 0.048) | −0.038 (−0.076, −0.001) | $0.836^{***}$ | +0.002 (−0.028, 0.032) | −0.006 (−0.034, 0.021) |
| Gyrification | $0.861^{***}$ | −0.032 (−0.078, 0.016) | −0.085 (−0.132, −0.038) | $0.938^{***}$ | +0.023 (−0.018, 0.064) | −0.032 (−0.074, 0.010) |
| Curvature | $0.849^{***}$ | −0.035 (−0.075, 0.003) | −0.101 (−0.153, −0.052) | $0.798^{***}$ | +0.021 (−0.012, 0.053) | −0.025 (−0.075, 0.021) |
| **ADNI / MMSE** | | | | | | |
| Volume | $0.825^{***}$ | +0.022 (−0.010, 0.054) | −0.047 (−0.083, −0.011) | $0.687^{***}$ | −0.005 (−0.028, 0.018) | −0.002 (−0.019, 0.016) |
| Surface area | $0.794^{***}$ | +0.041 (0.012, 0.070) | −0.038 (−0.070, −0.009) | $0.597^{***}$ | −0.022 (−0.067, 0.016) | −0.005 (−0.038, 0.026) |
| Thickness | $0.899^{***}$ | 0.000 (−0.038, 0.037) | −0.078 (−0.128, −0.029) | $0.793^{***}$ | −0.027 (−0.062, 0.007) | −0.031 (−0.0640, 0.0002) |
| Gyrification | $0.862^{***}$ | −0.029 (−0.075, 0.017) | −0.067 (−0.117, −0.016) | $0.917^{***}$ | +0.030 (−0.010, 0.070) | −0.010 (−0.046, 0.027) |
| Curvature | $0.839^{***}$ | −0.030 (−0.070, 0.009) | −0.106 (−0.156, −0.058) | $0.707^{***}$ | +0.031 (−0.012, 0.072) | −0.051 (−0.114, 0.012) |
| **TCP / Matrix reasoning** | | | | | | |
| Volume | $0.466^{*}$ | +0.083 (−0.054, 0.228) | +0.078 (−0.018, 0.166) | 0.339 | +0.032 (−0.086, 0.148) | +0.061 (−0.034, 0.153) |
| Surface area | $0.463^{**}$ | +0.049 (−0.108, 0.190) | +0.076 (−0.040, 0.177) | $0.581^{***}$ | +0.016 (−0.110, 0.137) | +0.085 (0.047, 0.122) |
| Thickness | 0.329 | +0.042 (−0.148, 0.246) | +0.084 (−0.098, 0.262) | −0.055 | +0.010 (−0.217, 0.237) | +0.002 (−0.230, 0.229) |
| Gyrification | $0.429^{*}$ | +0.145 (−0.031, 0.312) | +0.107 (−0.014, 0.227) | $0.726^{***}$ | −0.051 (−0.209, 0.094) | +0.061 (−0.052, 0.162) |
| Curvature | $0.501^{***}$ | +0.260 (0.079, 0.434) | +0.292 (0.134, 0.448) | $0.180^{*}$ | 0.000 (−0.195, 0.185) | +0.164 (−0.030, 0.360) |
| **TCP / Digit symbol matching** | | | | | | |
| Volume | $0.562^{**}$ | +0.169 (0.043, 0.292) | +0.125 (0.047, 0.209) | $0.242^{*}$ | +0.006 (−0.163, 0.173) | +0.105 (−0.007, 0.219) |
| Surface area | $0.459^{**}$ | +0.147 (0.030, 0.265) | +0.111 (0.032, 0.189) | $0.568^{***}$ | +0.024 (−0.104, 0.150) | +0.095 (0.019, 0.167) |
| Thickness | 0.146 | +0.104 (−0.109, 0.312) | +0.041 (−0.200, 0.272) | $0.189^{*}$ | −0.033 (−0.266, 0.203) | −0.011 (−0.250, 0.229) |
| Gyrification | $0.467^{**}$ | +0.290 (0.109, 0.482) | +0.207 (0.047, 0.378) | $0.692^{***}$ | −0.035 (−0.178, 0.114) | +0.092 (−0.020, 0.206) |
| Curvature | $0.407^{***}$ | +0.106 (−0.068, 0.277) | +0.205 (0.013, 0.387) | 0.098 | −0.041 (−0.249, 0.167) | −0.041 (−0.262, 0.173) |

$r$, Pearson correlation coefficient; $\Delta r = r$ (common vertex-wise or two-axis model) − $r$ (locally trained vertex-wise model). *$P < 0.05$, **$P < 0.01$, ***$P < 0.001$ (FDR-adjusted).

Abbreviations: ADNI, Alzheimer’s Disease Neuroimaging Initiative; TCP, Transdiagnostic Connectome Project; CI, confidence interval; MoCA, Montreal Cognitive Assessment; MMSE, Mini-Mental State Examination; FDR, false discovery rate.

**Supplementary Table 13.** Neurobiological map–axis correlations in the hippocampus

| **Reference map** | **Volume** | | **Surface area** | | **Thickness** | | **Gyrification** | | **Curvature** | |
|---|---|---|---|---|---|---|---|---|---|---|
| | **G axis** | **D axis** | **G axis** | **D axis** | **G axis** | **D axis** | **G axis** | **D axis** | **G axis** | **D axis** |
| **Monoaminergic** | | | | | | | | | | |
| $5\text{-}HT_{1A}$ | −0.053 | 0.159 | 0.067 | 0.104 | −0.142 | 0.041 | 0.168 | 0.224 | −0.078 | 0.099 |
| $5\text{-}HT_{1B}$ | −0.026 | −0.026 | −0.196 | −0.016 | 0.160 | 0.203 | −0.115 | 0.009 | 0.041 | 0.140 |
| $5\text{-}HT_{2A}$ | −0.044 | −0.130 | −0.236 | −0.136 | 0.156 | $0.274^{**}$ | −0.265 | −0.201 | 0.158 | 0.300 |
| $5\text{-}HT_4$ | −0.039 | 0.079 | 0.095 | 0.096 | −0.146 | −0.008 | 0.199 | 0.159 | −0.119 | 0.044 |
| $5\text{-}HT_6$ | −0.120 | −0.226 | −0.046 | −0.191 | −0.112 | 0.130 | −0.083 | −0.243 | 0.056 | 0.147 |
| 5-HTT | 0.042 | 0.267 | 0.147 | 0.275 | −0.136 | −0.113 | 0.293 | 0.345 | −0.186 | −0.057 |
| $D_1$ | 0.251 | 0.228 | 0.195 | 0.272 | 0.005 | 0.069 | 0.070 | 0.134 | 0.071 | 0.208 |
| $D_2$ | 0.424 | 0.503 | 0.267 | 0.383 | 0.150 | 0.236 | 0.167 | 0.377 | −0.003 | 0.075 |
| DAT | 0.292 | 0.133 | 0.128 | 0.072 | 0.244 | $0.276^{**}$ | −0.029 | 0.017 | 0.209 | 0.246 |
| NET | 0.102 | −0.251 | 0.225 | −0.171 | −0.059 | −0.127 | 0.221 | −0.238 | 0.042 | 0.017 |
| $H_3$ | −0.017 | 0.160 | 0.087 | 0.130 | −0.195 | −0.157 | 0.164 | 0.260 | −0.221 | −0.268 |
| **Amino acid neurotransmission** | | | | | | | | | | |
| NMDA | 0.202 | 0.313 | 0.132 | 0.316 | 0.100 | 0.069 | −0.128 | 0.121 | 0.246 | 0.353 |
| $mGluR_5$ | −0.250 | −0.160 | −0.043 | −0.134 | −0.287 | −0.072 | 0.020 | −0.065 | −0.087 | 0.002 |
| $GABA_{A/BZ}$ | −0.247 | −0.454 | −0.177 | −0.408 | −0.089 | 0.040 | −0.211 | −0.476 | 0.156 | 0.224 |
| **Cholinergic** | | | | | | | | | | |
| $\alpha_4\beta_2$ | $0.451^{*}$ | 0.160 | 0.424 | 0.304 | 0.146 | −0.060 | 0.284 | 0.063 | 0.157 | 0.181 |
| $M_1$ | −0.174 | 0.035 | −0.117 | −0.048 | −0.140 | 0.111 | −0.050 | 0.032 | −0.097 | −0.006 |
| VAChT | 0.182 | 0.286 | 0.258 | 0.321 | −0.031 | −0.134 | 0.152 | 0.265 | 0.302 | 0.410 |
| **Cannabinoid and opioid** | | | | | | | | | | |
| $CB_1$ | 0.031 | 0.266 | 0.160 | 0.181 | −0.105 | 0.056 | 0.169 | 0.260 | −0.073 | −0.033 |
| MOR | 0.180 | 0.383 | 0.082 | 0.281 | −0.012 | 0.146 | 0.097 | 0.294 | −0.113 | −0.043 |
| **Bioenergetics** | | | | | | | | | | |
| Glucose | −0.086 | −0.116 | 0.109 | −0.006 | −0.241 | −0.209 | 0.213 | −0.030 | −0.202 | −0.130 |
| CI | $−0.503^{**}$ | −0.389 | −0.333 | −0.377 | −0.288 | −0.024 | −0.358 | −0.332 | −0.101 | −0.146 |
| CII | −0.229 | −0.012 | −0.200 | −0.157 | −0.036 | 0.176 | −0.241 | −0.040 | −0.251 | −0.311 |
| CIV | $−0.509^{**}$ | −0.262 | −0.322 | −0.268 | −0.277 | −0.037 | −0.373 | −0.272 | −0.047 | −0.044 |
| MitoD | $−0.441^{*}$ | −0.213 | −0.292 | −0.225 | −0.229 | −0.040 | −0.348 | −0.270 | −0.112 | −0.159 |
| TRC | $−0.498^{**}$ | −0.280 | −0.304 | −0.273 | −0.290 | −0.038 | −0.357 | −0.256 | −0.052 | −0.047 |
| MRC | −0.410 | −0.290 | −0.284 | −0.295 | −0.197 | 0.046 | −0.318 | −0.221 | −0.160 | −0.202 |
| **Other molecular markers** | | | | | | | | | | |
| SV2A | −0.106 | 0.004 | 0.015 | −0.047 | −0.173 | 0.011 | 0.106 | 0.006 | −0.185 | −0.094 |
| TSPO | 0.377 | $0.542^{**}$ | 0.425 | $0.510^{*}$ | 0.013 | −0.060 | 0.392 | 0.463 | −0.144 | −0.121 |
| COX-1 | 0.175 | 0.084 | 0.224 | 0.128 | −0.002 | −0.054 | 0.116 | 0.012 | 0.226 | 0.313 |
| HDAC | −0.117 | −0.207 | 0.162 | −0.036 | −0.329 | −0.318 | 0.268 | −0.025 | −0.099 | 0.012 |

Values are Pearson correlation coefficients ($r$). *$P < 0.05$, **$P < 0.01$, ***$P < 0.001$ (FDR-adjusted).

Abbreviations: G axis, lifespan growth axis; D axis, disease axis; $5\text{-}HT_{1A}$, $5\text{-}HT_{1B}$, $5\text{-}HT_{2A}$, $5\text{-}HT_4$ and $5\text{-}HT_6$, serotonin receptor subtypes 1A, 1B, 2A, 4 and 6, respectively; 5-HTT, serotonin transporter; $D_1$ and $D_2$, dopamine receptor subtypes 1 and 2, respectively; DAT, dopamine transporter; NET, norepinephrine transporter; $H_3$, histamine $H_3$ receptor; NMDA, N-methyl-D-aspartate receptor; $mGluR_5$, metabotropic glutamate receptor 5; $GABA_{A/BZ}$, benzodiazepine binding site of the γ-aminobutyric acid type A receptor; $\alpha_4\beta_2$, $\alpha_4\beta_2$ nicotinic acetylcholine receptor; $M_1$, muscarinic acetylcholine receptor 1; VAChT, vesicular acetylcholine transporter; $CB_1$, cannabinoid receptor type 1; MOR, μ-opioid receptor; CI, CII and CIV, activities of mitochondrial complexes I, II and IV, respectively; MitoD, mitochondrial density; TRC, tissue respiratory capacity; MRC, mitochondrial respiratory capacity; SV2A, synaptic vesicle glycoprotein 2A; TSPO, translocator protein; COX-1, cyclooxygenase-1; HDAC, histone deacetylase; FDR, false discovery rate.

**Supplementary Table 14.** Neurobiological map–axis correlations in the dentate gyrus

| **Reference map** | **Volume** | | **Surface area** | | **Thickness** | | **Gyrification** | | **Curvature** | |
|---|---|---|---|---|---|---|---|---|---|---|
| | **G axis** | **D axis** | **G axis** | **D axis** | **G axis** | **D axis** | **G axis** | **D axis** | **G axis** | **D axis** |
| **Monoaminergic** | | | | | | | | | | |
| 5-$HT_{1A}$ | −0.112 | −0.058 | 0.154 | 0.172 | 0.024 | −0.037 | 0.012 | −0.055 | 0.047 | −0.072 |
| 5-$HT_{1B}$ | 0.005 | 0.113 | −0.038 | −0.120 | 0.133 | 0.029 | 0.092 | −0.010 | 0.110 | 0.101 |
| 5-$HT_{2A}$ | −0.063 | 0.218 | 0.164 | 0.004 | −0.013 | −0.006 | 0.072 | −0.295 | −0.007 | −0.079 |
| 5-$HT_4$ | −0.112 | −0.164 | 0.031 | 0.105 | 0.031 | −0.095 | 0.083 | 0.061 | 0.096 | 0.003 |
| 5-$HT_6$ | −0.054 | 0.060 | 0.162 | 0.009 | 0.065 | −0.027 | −0.026 | −0.364 | −0.002 | −0.141 |
| 5-HTT | −0.281 | −0.323 | −0.177 | 0.129 | −0.200 | −0.233 | 0.121 | 0.254 | 0.110 | 0.119 |
| $D_1$ | −0.252 | −0.024 | 0.007 | −0.047 | −0.095 | −0.083 | −0.003 | −0.322 | 0.016 | −0.078 |
| $D_2$ | −0.403 | −0.161 | −0.023 | 0.126 | −0.259 | −0.213 | −0.136 | −0.318 | 0.001 | −0.122 |
| DAT | −0.303 | 0.084 | −0.002 | −0.119 | −0.159 | −0.009 | −0.122 | −0.479 | −0.018 | −0.156 |
| NET | −0.223 | −0.038 | −0.191 | −0.293 | −0.032 | −0.005 | −0.028 | −0.377 | 0.066 | −0.027 |
| $H_3$ | 0.038 | −0.210 | −0.132 | 0.145 | 0.152 | −0.033 | −0.064 | 0.383 | 0.095 | 0.130 |
| **Amino acid neurotransmission** | | | | | | | | | | |
| NMDA | −0.200 | −0.025 | −0.068 | −0.145 | −0.171 | −0.140 | 0.034 | −0.356 | 0.023 | −0.040 |
| $mGluR_5$ | −0.037 | −0.046 | 0.024 | 0.062 | 0.134 | −0.018 | −0.015 | −0.087 | 0.081 | 0.009 |
| $GABA_{A/BZ}$ | −0.206 | 0.107 | −0.116 | −0.303 | −0.069 | 0.105 | −0.051 | $−0.488^{*}$ | 0.031 | −0.071 |
| **Cholinergic** | | | | | | | | | | |
| $α_4β_2$ | −0.156 | −0.084 | −0.141 | −0.225 | −0.035 | −0.103 | −0.040 | −0.254 | 0.061 | 0.049 |
| $M_1$ | −0.059 | −0.100 | 0.086 | 0.192 | 0.090 | −0.087 | 0.008 | 0.010 | 0.058 | −0.051 |
| VAChT | 0.074 | 0.234 | 0.256 | 0.044 | 0.092 | 0.072 | 0.085 | −0.238 | 0.002 | −0.212 |
| **Cannabinoid and opioid** | | | | | | | | | | |
| $CB_1$ | 0.024 | −0.076 | 0.124 | 0.214 | 0.160 | −0.043 | −0.033 | 0.032 | 0.016 | −0.085 |
| MOR | −0.320 | −0.185 | −0.058 | 0.089 | −0.196 | −0.227 | −0.087 | −0.315 | 0.010 | −0.101 |
| **Bioenergetics** | | | | | | | | | | |
| Glucose | −0.053 | −0.202 | −0.151 | −0.120 | 0.101 | −0.096 | −0.064 | −0.130 | 0.090 | 0.101 |
| CI | 0.103 | 0.201 | −0.067 | −0.058 | 0.217 | $0.338^{*}$ | −0.094 | 0.092 | −0.007 | 0.010 |
| CII | 0.282 | 0.033 | −0.120 | −0.043 | 0.285 | 0.186 | 0.025 | 0.344 | 0.032 | 0.109 |
| CIV | 0.064 | 0.147 | −0.077 | −0.088 | 0.151 | $0.325^{*}$ | −0.220 | −0.026 | −0.013 | 0.001 |
| MitoD | 0.294 | 0.175 | −0.095 | −0.224 | $0.372^{**}$ | $0.401^{**}$ | −0.094 | 0.049 | 0.042 | 0.042 |
| TRC | 0.049 | 0.137 | −0.095 | −0.089 | 0.147 | $0.321^{*}$ | −0.226 | −0.006 | −0.007 | 0.017 |
| MRC | 0.068 | 0.091 | −0.088 | 0.020 | 0.098 | 0.197 | −0.168 | 0.187 | −0.025 | 0.048 |
| **Other molecular markers** | | | | | | | | | | |
| SV2A | −0.160 | −0.201 | 0.012 | 0.118 | 0.013 | −0.131 | −0.053 | −0.112 | 0.049 | −0.056 |
| TSPO | 0.092 | −0.116 | 0.074 | 0.191 | 0.189 | −0.073 | −0.132 | 0.092 | 0.016 | −0.061 |
| COX-1 | 0.047 | 0.130 | 0.246 | 0.035 | −0.001 | −0.070 | 0.149 | −0.348 | −0.072 | −0.201 |
| HDAC | 0.179 | 0.037 | 0.203 | 0.166 | 0.241 | −0.008 | 0.160 | 0.158 | 0.105 | 0.070 |

Values are Pearson correlation coefficients ($r$). $*P < 0.05$, $**P < 0.01$, $***P < 0.001$ (FDR-adjusted).

Abbreviations: G axis, lifespan growth axis; D axis, disease axis; 5-$HT_{1A}$, 5-$HT_{1B}$, 5-$HT_{2A}$, 5-$HT_4$ and 5-$HT_6$, serotonin receptor subtypes 1A, 1B, 2A, 4 and 6, respectively; 5-HTT, serotonin transporter; $D_1$ and $D_2$, dopamine receptor subtypes 1 and 2, respectively; DAT, dopamine transporter; NET, norepinephrine transporter; $H_3$, histamine $H_3$ receptor; NMDA, N-methyl-D-aspartate receptor; $mGluR_5$, metabotropic glutamate receptor 5; $GABA_{A/BZ}$, benzodiazepine binding site of the γ-aminobutyric acid type A receptor; $α_4β_2$, $α_4β_2$ nicotinic acetylcholine receptor; $M_1$, muscarinic acetylcholine receptor 1; VAChT, vesicular acetylcholine transporter; $CB_1$, cannabinoid receptor type 1; MOR, μ-opioid receptor; CI, CII and CIV, activities of mitochondrial complexes I, II and IV, respectively; MitoD, mitochondrial density; TRC, tissue respiratory capacity; MRC, mitochondrial respiratory capacity; SV2A, synaptic vesicle glycoprotein 2A; TSPO, translocator protein; COX-1, cyclooxygenase-1; HDAC, histone deacetylase; FDR, false discovery rate.

### Supplementary Data

**Supplementary Data 1 | Interactive vertex-wise lifespan charts for the hippocampus and dentate gyrus.** The charts show normative morphometry and annual rates of change across age and anatomical location for five morphometric measures: volume, thickness, surface area, gyrification and curvature. Users can select the structure, morphometric measure, sex and model output, and switch between spatial profiles along anterior–posterior or proximal–distal sampling paths at selected ages and lifespan trajectories at selected vertices. Anatomical locations are indicated on the corresponding folded and unfolded surfaces. All curves are averaged across the left and right hemispheres, with the Mean option giving equal weight to male and female model predictions.

### Supplementary References


1. Zhuo, Z. *et al.* Charting brain morphology in international healthy and neurological populations. *Nat. Neurosci.* **29**, 420–434 (2026).
2. Wei, D. *et al.* Structural and functional brain scans from the cross-sectional Southwest University adult lifespan dataset. *Sci. Data* **5**, 180134 (2018).
3. Ge, J. *et al.* Increasing diversity in connectomics with the Chinese Human Connectome Project. *Nat. Neurosci.* **26**, 163–172 (2023).
4. Di Martino, A. *et al.* The autism brain imaging data exchange: towards a large-scale evaluation of the intrinsic brain architecture in autism. *Mol. Psychiatry* **19**, 659–667 (2014).
5. Di Martino, A. *et al.* Enhancing studies of the connectome in autism using the autism brain imaging data exchange II. *Sci. Data* **4**, 170010 (2017).
6. The ADHD-200 Consortium. The ADHD-200 Consortium: a model to advance the translational potential of neuroimaging in clinical neuroscience. *Front. Syst. Neurosci.* **6**, 62 (2012).
7. Tanaka, S. C. *et al.* A multi-site, multi-disorder resting-state magnetic resonance image database. *Sci. Data* **8**, 227 (2021).
8. Jack, C. R. Jr *et al.* The Alzheimer’s Disease Neuroimaging Initiative (ADNI): MRI methods. *J. Magn. Reson. Imaging* **27**, 685–691 (2008).
9. Poldrack, R. A. *et al.* A phenome-wide examination of neural and cognitive function. *Sci. Data* **3**, 160110 (2016).
10. Richardson, H., Lisandrelli, G., Riobueno-Naylor, A. & Saxe, R. Development of the social brain from age three to twelve years. *Nat. Commun.* **9**, 1027 (2018).
11. Lytle, M. N., McNorgan, C. & Booth, J. R. A longitudinal neuroimaging dataset on multisensory lexical processing in school-aged children. *Sci. Data* **6**, 329 (2019).
12. Lytle, M. N., McNorgan, C. & Booth, J. R. Longitudinal brain correlates of multisensory lexical processing in children. *OpenNeuro* https://doi.org/10.18112/openneuro.ds001894.v1.4.2 (2019).
13. Snoek, L. *et al.* The Amsterdam Open MRI Collection, a set of multimodal MRI datasets for individual difference analyses. *Sci. Data* **8**, 85 (2021).
14. Angeles-Valdez, D. *et al.* The Mexican magnetic resonance imaging dataset of patients with cocaine use disorder: SUDMEX CONN. *Sci. Data* **9**, 133 (2022).
15. Spreng, R. N. *et al.* Neurocognitive aging data release with behavioral, structural and multi-echo functional MRI measures. *Sci. Data* **9**, 119 (2022).
16. Wang, J., Lytle, M. N., Weiss, Y., Yamasaki, B. L. & Booth, J. R. A longitudinal neuroimaging dataset on language processing in children ages 5, 7, and 9 years old. *Sci. Data* **9**, 4 (2022).
17. Li, J. *et al.* Le Petit Prince multilingual naturalistic fMRI corpus. *Sci. Data* **9**, 530 (2022).
18. Zareba, M. R. *et al.* Late chronotype is linked to greater cortical thickness in the left fusiform and entorhinal gyri. *Biol. Rhythm Res.* **53**, 1626–1638 (2022).
19. Strike, L. T. *et al.* The Queensland Twin Adolescent Brain Project, a longitudinal study of adolescent brain development. *Sci. Data* **10**, 195 (2023).
20. Schuch, F. *et al.* An open presurgery MRI dataset of people with epilepsy and focal cortical dysplasia type II. *Sci. Data* **10**, 475 (2023).
21. Fajardo-Valdez, A. *et al.* Functional correlates of cognitive performance and working memory in temporal lobe epilepsy: insights from task-based and resting-state fMRI. *PLoS ONE* **19**, e0295142 (2024).
22. Romascano, D. *et al.* Normative volumes and relaxation times at 3T during brain development. *Sci. Data* **11**, 429 (2024).
23. Romascano, D. *et al.* Developmental Relaxometry 2023. *OpenNeuro* https://doi.org/10.18112/openneuro.ds004611.v1.0.2 (2024).
24. Park, D. C. *et al.* The Dallas Lifespan Brain Study: a comprehensive adult lifespan data set of brain and cognitive aging. *Sci. Data* **12**, 846 (2025).
25. Smith, D. V. *et al.* Social reward and nonsocial reward processing across the adult lifespan: an interim multi-echo fMRI and diffusion dataset. *Data Brief* **56**, 110810 (2024).

26. Chopra, S. *et al.* The Transdiagnostic Connectome Project: an open dataset for studying brain-behavior relationships in psychiatry. *Sci. Data* **12**, 923 (2025).
27. Rieck, J. R., Baracchini, G., Nichol, D., Abdi, H. & Grady, C. L. Reconfiguration and dedifferentiation of functional networks during cognitive control across the adult lifespan. *Neurobiol. Aging* **106**, 80–94 (2021).
28. Rieck, J. R., Baracchini, G. & Grady, C. L. Contributions of brain function and structure to three different domains of cognitive control in normal aging. *J. Cogn. Neurosci.* **33**, 1811–1832 (2021).
29. Turesky, T. K., Escalante, E. S., Loh, M. & Gaab, N. Longitudinal trajectories of brain development from infancy to school age and their relationship with literacy development. *Proc. Natl Acad. Sci. USA* **122**, e2414598122 (2025).
30. Wang, J. *et al.* A fMRI neuroimaging dataset of word reading with semantic and phonological localizers in children and adolescents. *Data Brief* **63**, 112248 (2025).
31. Linke, J. O. *et al.* Reduced threat-related neural efficiency: a possible biomarker for pediatric anxiety disorders. *Am. J. Psychiatry* **183**, 48–57 (2026).
32. Byrne, M. E. *et al.* Gamified attention bias modification training to augment cognitive behavioral therapy for youth anxiety disorders: a randomized controlled trial. *J. Am. Acad. Child Adolesc. Psychiatry* **65**, 1017–1030 (2026).
33. Mikl, M. *et al.* Complex multi-echo fMRI dataset: new strategies in processing of multi-echo data. *Sci. Data* **13**, 320 (2026).
34. Kirk, P. A. *et al.* Linking subjective experience of anxiety to brain function using natural language processing. *Soc. Cogn. Affect. Neurosci.* **21**, nsaf099 (2026).
